# ASSIGN: Agent-aSsisted, Structure-Informed and reference-Guided computational screeNing of small molecules

**DOI:** 10.64898/2026.12.02.770938

**Authors:** Yi Xiao, Yang Wang, Mingjian Zhang, Jinjin Zhong, Nuo Gao, Yuxin Jiao, Songhao Piao, Min Wu, Jianwei Shuai, Yanyan Zheng

## Abstract

Selecting compounds for experimental evaluation requires chemical identity, structural predictions and molecular properties to be considered together. We developed ASSIGN to integrate these evidence types into human-guided nomination of putative ROR1 small-molecule inhibitors. Among 18 chemically identified candidates, four parents (Current4: PV-ENT-004, -008, -012 and -013) met joint criteria for predicted potency, structural quality and reference contacts; only 008 also ranked among the four lowest predicted IC**_50_** values. A Boltz-2 inference protocol combining affinity-stage physical guidance with post-cropping constraint remapping (D2) preserved source-defined stereochemistry in all nine selected structures across three compounds and three seeds, compared to none under the matched baseline protocol. Removing both contact criteria expanded the retained set from four to all 16 primary-eligible candidates. All eight registered SynCraft derivatives had lower molecular weights than their parents, while predicted potency and residue contacts changed differently across edits (derived compounds). Integrating these comparisons with property and ADMET predictions supported nomination of two parents and four derivatives for experimental evaluation. The six-compound set links pendant-group simplification, halogen substitution and furan deletion to defined parent–derivative comparisons. ASSIGN connects computational screening to experimental questions through chemistry-aware inference and reference-guided evidence integration.

---

Receptor tyrosine kinase-like orphan receptor 1 (ROR1) is an oncology target studied in chronic lymphocytic leukemia and solid tumors ^1–5^, where small molecules offer an intracellular route complementary to biologics while requiring careful attention to normal-tissue expression ^6^. Despite noncanonical catalytic machinery, the ROR1 pseudokinase domain accommodates small-molecule ligands, as shown by a DFG-out co-crystal structure with the multi-kinase inhibitor ponatinib ^7^, cellular probes KAN0439834 and KAN0441571C ^8,9^, and two ROR1-tailored medicinal chemistry series, 19h/LDR102 and 24d ^10,11^. Deciding which ROR1 screening hits to retain and how to simplify high-molecular-weight scaffolds for experimental testing requires weighing predicted potency alongside pocket engagement and physicochemical liabilities; because 19h and 24d lack deposited experimental structures, matched co-folding models of these two ROR1-tailored chemotypes serve as two complementary model-based references for evaluating candidate poses and subsequent molecular edits.

Co-folding structure-and-affinity models such as Boltz-2 and generative molecular editors such as SynCraft increasingly support these screening and optimization steps ^12,13^, yet relying on scalar affinity or drug-likeness scores alone leaves three practical obstacles to candidate selection. First, protein sequence cropping before affinity diffusion shifts complex-wide atom indices; without post-cropping constraint remapping, stereochemical restraints detach from the registered ligand, allowing favorable nanomolar potency estimates to describe an inverted stereoisomer. Second, top-ranked predicted potencies can arise without reproducing pocket interactions shared by known active chemotypes. Third, target-blind molecular simplification can lower molecular weight and raise quantitative drug-likeness (QED) while eroding key pocket contacts or shifting absorption, distribution, metabolism, excretion and toxicity (ADMET) properties in opposing directions.

Recent tool-augmented and multi-agent discovery platforms—including ChemCrow, Coscientist, LIDDiA, AgentD, MolClaw and MADDIE—orchestrate chemical search, property prediction and iterative optimization across specialized backends ^14–19^. However, candidate nomination still requires an explicit evidence-integration layer after individual tools return predictions: preserving registered chemical identity across cropping boundaries, comparing predicted poses against complementary model-based references without collapsing conflicting signals into an opaque composite score, and referring exceptions for human review before committing synthesis or assay resources.

Here we introduce ASSIGN to support two linked ROR1 decisions: which parent compounds to retain from virtual screening and which parent–derivative comparisons to nominate for experimental evaluation (Fig. 1). Among 18 chemically identified candidates, four met the combined criteria for structural evidence, predicted potency and residue contacts against two complementary model-based references (19h and 24d); only 008 also ranked among the four lowest predicted IC_50_ values, while uniformly modest binary binding probabilities across both candidates and known ROR1 leads contextualized potency-only rankings. Subsequent target-resolved reassessment of eight SynCraft derivatives separated molecular-weight reduction from pocket-anchor retention and ADMET shifts, structuring two parents and four single-isomer derivatives as paired experimental comparisons. Underpinning both decisions, post-cropping atom remapping coupled with affinity-stage physical guidance (D2) in Boltz-2 preserved source-defined stereochemistry across all nine matched test selections without model retraining. We also illustrate reuse of individual workspace modules on human P2Y14 receptor (P2Y14R) using incomplete experimental coordinates and external molecular-editing records.

**Fig. 1.**
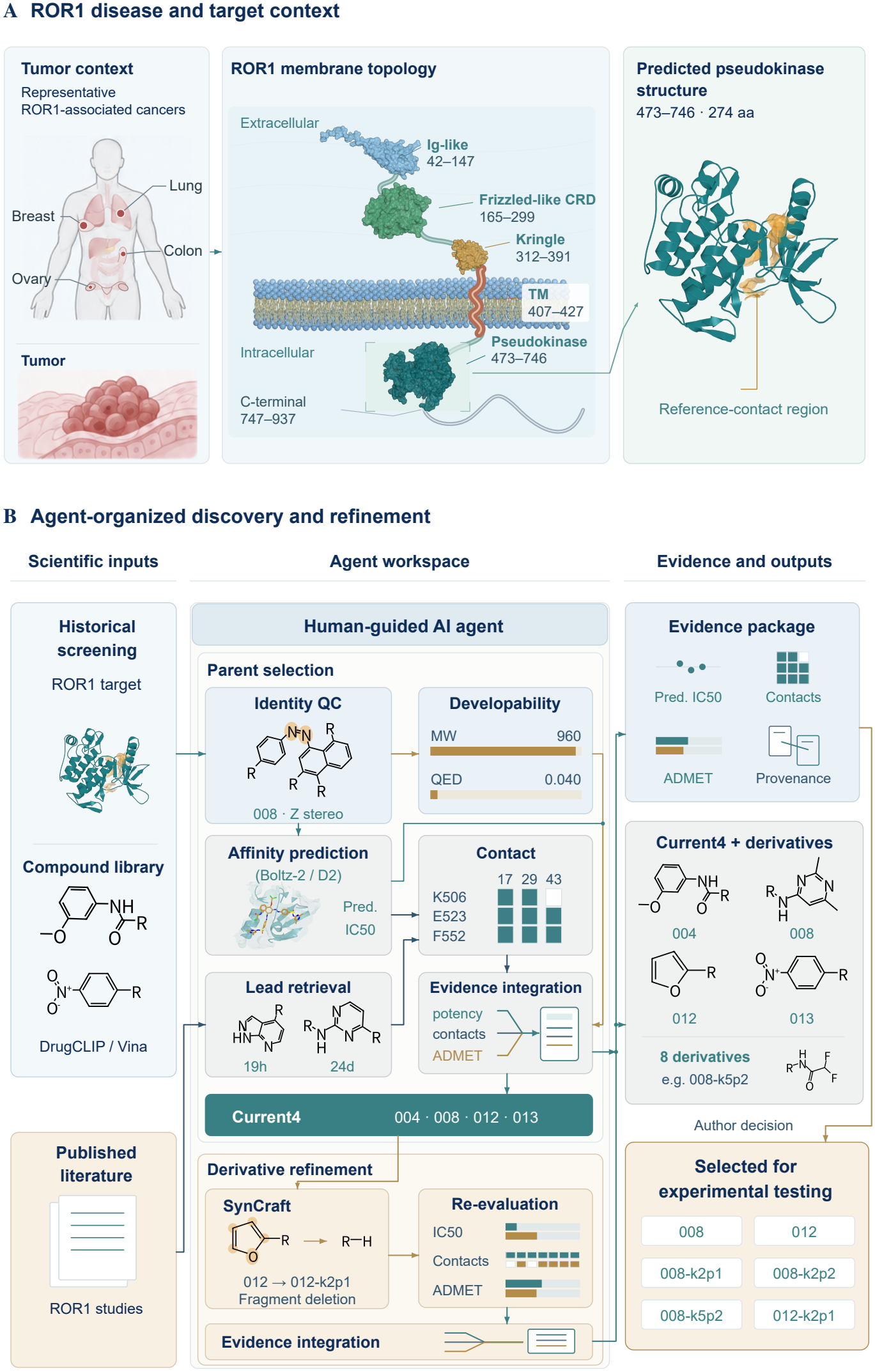
ASSIGN links screening evidence to the choice of compounds for testing. **A,** Disease and sequence context of ROR1, with a predicted representation of its pseudokinase domain. **B,** Historical screening supplied candidate molecules; literature retrieval supplied the reference leads. Human review of chemical identity, predicted potency, residue contacts and molecular properties yielded four parents (Current4: 004, 008, 012 and 013). Independent evaluation of SynCraft edits informed the nomination of two parents and four derivatives. Chemical thumbnails show representative fragments; R denotes omitted continuation. The agent workspace organizes identity checks, prediction retrieval, contact/property summaries and exception referral for human selection. Arrows show evidence flow.

## Results

### Contact auditing overrides potency-only parent selection

Of 244 DrugCLIP retrieval records for ROR1, 32 met the AutoDock Vina threshold of *< −*6 kcal/mol and reconciled to 18 distinct registered chemical identities: 16 with primary structural evidence and two conditional candidates (015 and 016; Fig. 2A; Supplementary Table 6). Candidate retention required eligible structural evidence, a three-seed median predicted IC_50_ below 100 nM across the full pseudokinase construct, a residue-contact Jaccard similarity (*J*_RES_) of at least 0.50 against either 19h or 24d, and coverage of at least six of their seven shared reference anchors (Supplementary Table 5). Applying this rule retained PV-ENT-004, -008, -012 and -013 (Current4), with median predicted IC_50_ values of 33.38, 0.963, 1.487 and 1.447 nM, respectively. By contrast, ranking the same predictions purely by potency selected 001, 018, 008 and 009 (Fig. 2B,C), leaving 008 as the sole overlap. Across both screening candidates and experimentally validated ROR1 leads, Boltz-2 binary binding probabilities remained uniformly modest on the noncanonical pseudokinase domain, with three-seed medians of 0.214 (19h) and 0.119 (24d) alongside 0.101–0.208 across Current4 (Supplementary Table 14). Conditional predicted IC_50_ values therefore served as within-cohort prioritization metrics anchored to pocket-contact consensus rather than standalone indicators of binding likelihood.

**Fig. 2.**
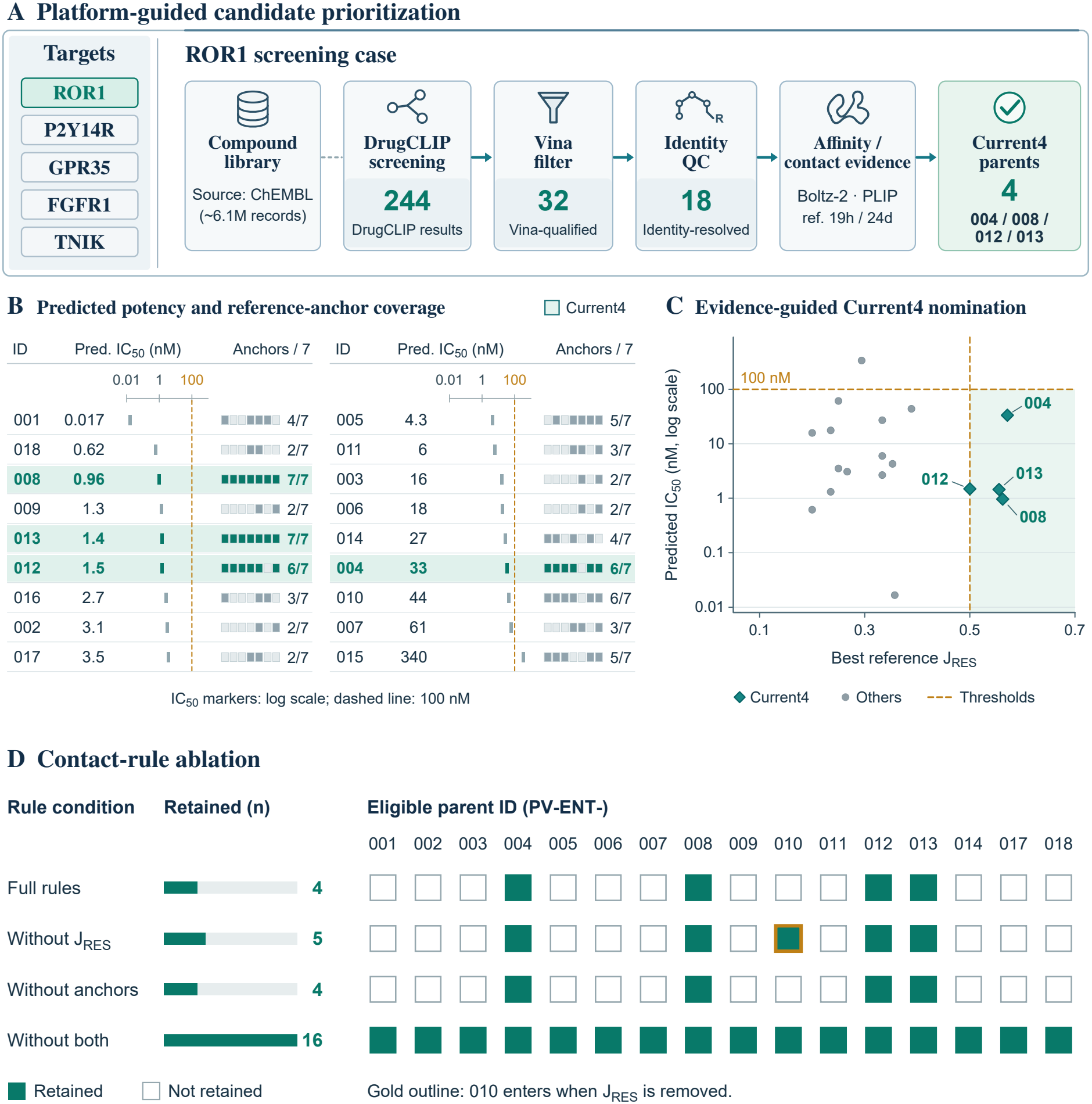
Structural evidence changes which parents are nominated. **A,** The schematic shows the ASSIGN screening workflow for ROR1; the other targets illustrate interface choices only. DrugCLIP retrieval yielded 244 records, of which 32 met the AutoDock Vina criterion of *< −*6 kcal/mol. Chemical identity reconciliation resolved 18 candidates. Boltz-2 predicted IC_50_ and reference contacts informed nomination of four parents (Current4: 004, 008, 012 and 013). The separate ChEMBL-derived source inventory contained approximately 6.1 million SMILES–target records. **B,** Candidates are ordered by median predicted IC_50_ across three seeds for the full pseudokinase construct. Anchors/7 counts reference residues contacted in at least two seeds. Teal marks Current4; 015 and 016 have conditional structural evidence but observed coverage of 5/7 and 3/7 (Supplementary Table 6). **C,** Best-reference *J*_RES_ is the larger residue-set Jaccard similarity to 19h or 24d. Shading marks the joint potency and similarity region, not the complete nomination rule. Only 008 also ranks among the four lowest IC_50_ predictions. **D,** Retained counts and candidate membership are shown for the same 16 primary-eligible candidates at a fixed predicted IC_50_ *<* 100 nM. The full rule retained 004, 008, 012 and 013. Removing *J*_RES_ added 010; removing the anchor minimum alone left membership unchanged. Without either contact criterion, all 16 were retained. Conditional candidates 015 and 016 were excluded from this comparison.

Potency extrema failed to reflect reference-consistent pocket engagement. Candidates 001 and 018 achieved the lowest median predicted IC_50_ values (0.017 and 0.62 nM) yet engaged only four (LYS506, PHE552, ILE555, ASP633) and two (PHE552, ILE555) of the seven shared anchors, respectively; conditional candidates 015 and 016 likewise contacted five and three anchors. Current4 united sub-100 nM predicted potency with reference-level pocket fidelity, while exhibiting higher molecular weight (MW) and lower QED than 19h and 24d, directly motivating controlled molecular simplification. Holding chemical eligibility and the 100-nM potency ceiling fixed across the 16 primary-eligible candidates isolated the contribution of each contact rule (Fig. 2D; Supplementary Fig. 13; Supplementary Table 16). Removing *J*_RES_ admitted 010 as a fifth candidate, removing the six-anchor floor left Current4 unchanged, and removing both admitted all 16 candidates. Tightening the *J*_RES_ cutoff to 0.55 excluded boundary candidate 012 (*J*_RES_ = 0.50; 6/7 anchors), requiring all seven anchors retained only 008 and 013, and raising *J*_RES_ to 0.60 excluded the entire cohort (Supplementary Table 9; Supplementary Fig. 4). Thus, *J*_RES_ governed cohort-level discrimination whereas fixed anchors enabled residue-resolved tracking across subsequent molecular edits.

### Post-cropping atom remapping prevents silent stereochemical inversion

Human ROR1 pseudokinase inference spanned residues 473–746 of UniProt Q01973, with four overlapping 80-residue windows covering this region (Fig. 3A). In Boltz-2, protein cropping prior to affinity sampling shifts complex-wide atom indices, severing stereochemical restraints under standard inference. Across nine matched compound–seed evaluations (three compounds across seeds 17, 29 and 43), standard inference (baseline B) preserved source-defined stereochemistry in 0/9 maximum-iPTM selections and only 1/45 internal affinity samples (Fig. 3B; Supplementary Fig. 11; Supplementary Fig. 12). Coupling affinity-stage physical guidance with post-cropping atom-index remapping (D2) restored 100% stereochemical fidelity across all 9/9 selected structures and 45/45 internal samples without retraining. Crucially, all selected outputs passed gross covalent-geometry checks, and D2-to-baseline predicted IC_50_ ratios stayed within 0.949–1.078 (Supplementary Fig. 11B). For PV-ENT-008 at seed 17, baseline B inverted the registered Z azo linkage to an E configuration (169.4*^◦^*; predicted IC_50_, 0.956 nM), whereas D2 preserved the registered Z isomer (10.2*^◦^*; 0.907 nM; Fig. 3B). Numerical affinity estimates alone were therefore blind to stereochemical corruption.

**Fig. 3.**
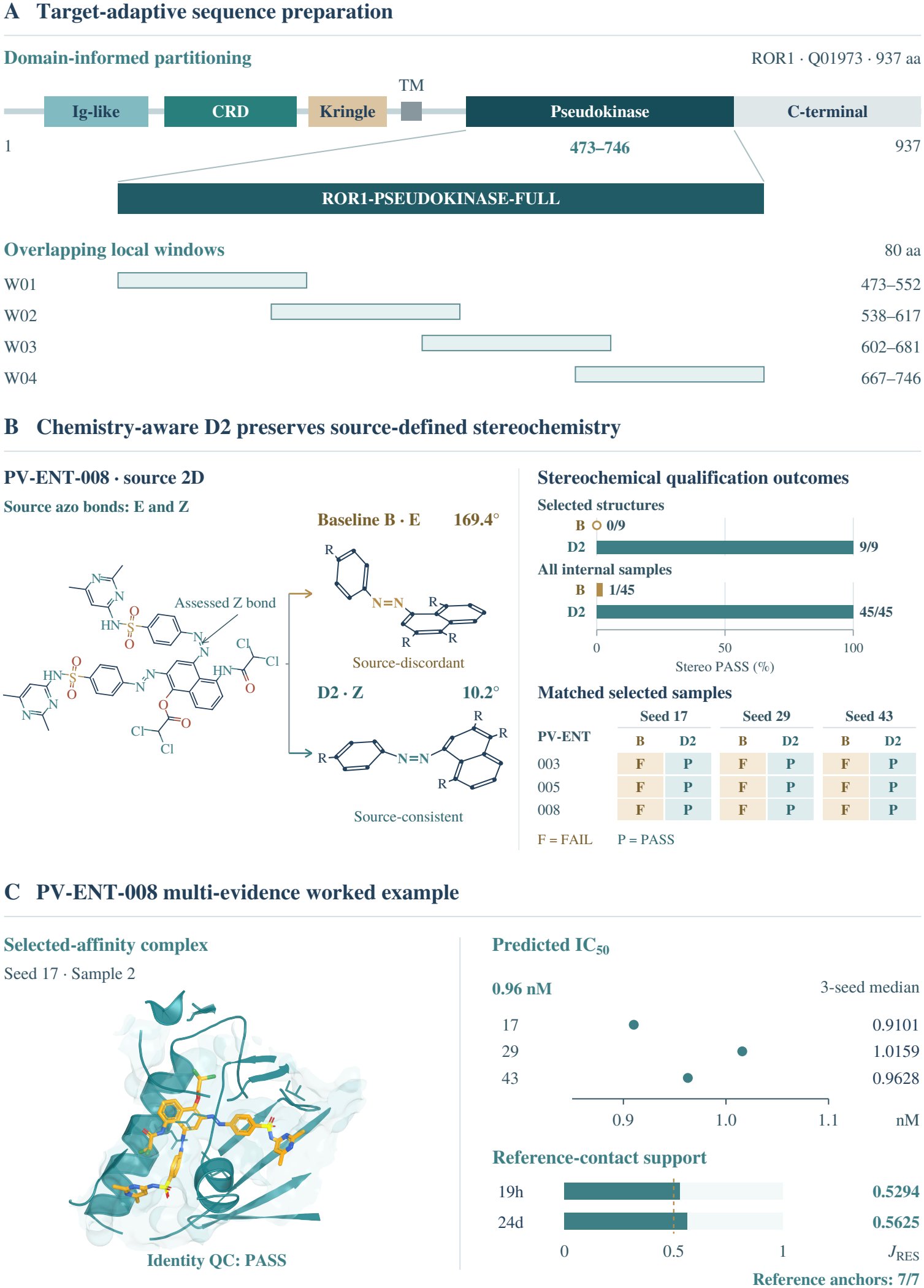
Target-adaptive sequence preparation, stereochemical preservation, and multi-evidence assessment. **A,** ROR1 (Q01973): four of seven 80-residue windows cover the pseudokinase region (473–746). **B,** For PV-ENT-008 (seed 17), the C–N=N–C dihedral at the source Z bond was 169.4*^◦^* (E) under baseline B and 10.2*^◦^* (Z) under D2. R denotes omitted ligand continuation. Stereo PASS requires all source-defined configurations to match. Across three compounds and three seeds (five samples per pair), B and D2 passed 0/9 and 9/9 maximum-iPTM selections and 1/45 and 45/45 internal samples, respectively (Supplementary Fig. 11 and Supplementary Fig. 12). **C,** Full-cohort parent prediction: 193-residue affinity crop of the 274-residue input; three-seed median predicted IC_50_, 0.96 nM. Consensus *J*_RES_: 0.5294 (19h), 0.5625 (24d); anchors, 7/7. Dashed line: best-reference cutoff (0.50).

Under D2 inference across the full cohort, parent 008 satisfied every selection rule, delivering a three-seed median predicted IC_50_ of 0.963 nM and full 7/7 recurrence of the shared reference anchors across a 193-residue affinity crop (Fig. 3C). Because 008 simultaneously carried high mass (MW 959.68 Da), high lipophilicity (cLogP 9.54) and low drug-likeness (QED 0.040), it provided an ideal stereochemically verified parent for probing structure-informed molecular simplification.

### Dual-reference contact profiles resolve complementary binding signatures

While 19h and 24d defined seven shared anchors (LYS506, GLU523, LEU526, PHE552, ILE555, ASP633 and LEU634), their complete residue-interaction signatures captured distinct binding preferences across Current4 (Fig. 4C,D; Supplementary Table 7). Parents 004, 008, 012 and 013 engaged six, seven, six and seven anchors, respectively (with 004 and 013 counts summarizing profiles across source-unspecified stereocenters). Crucially, 012 satisfied the *J*_RES_*≥* 0.50 threshold against 19h (0.5000) but not 24d (0.3529), whereas 013 exhibited the inverse pattern, passing against 24d (0.5556) but falling below threshold against 19h (0.3810). Retaining both chemotype-tailored references therefore preserved two complementary contact modes, whereas either reference alone retained three of the four Current4 parents (excluding 013 under 19h alone and 012 under 24d alone).

**Fig. 4.**
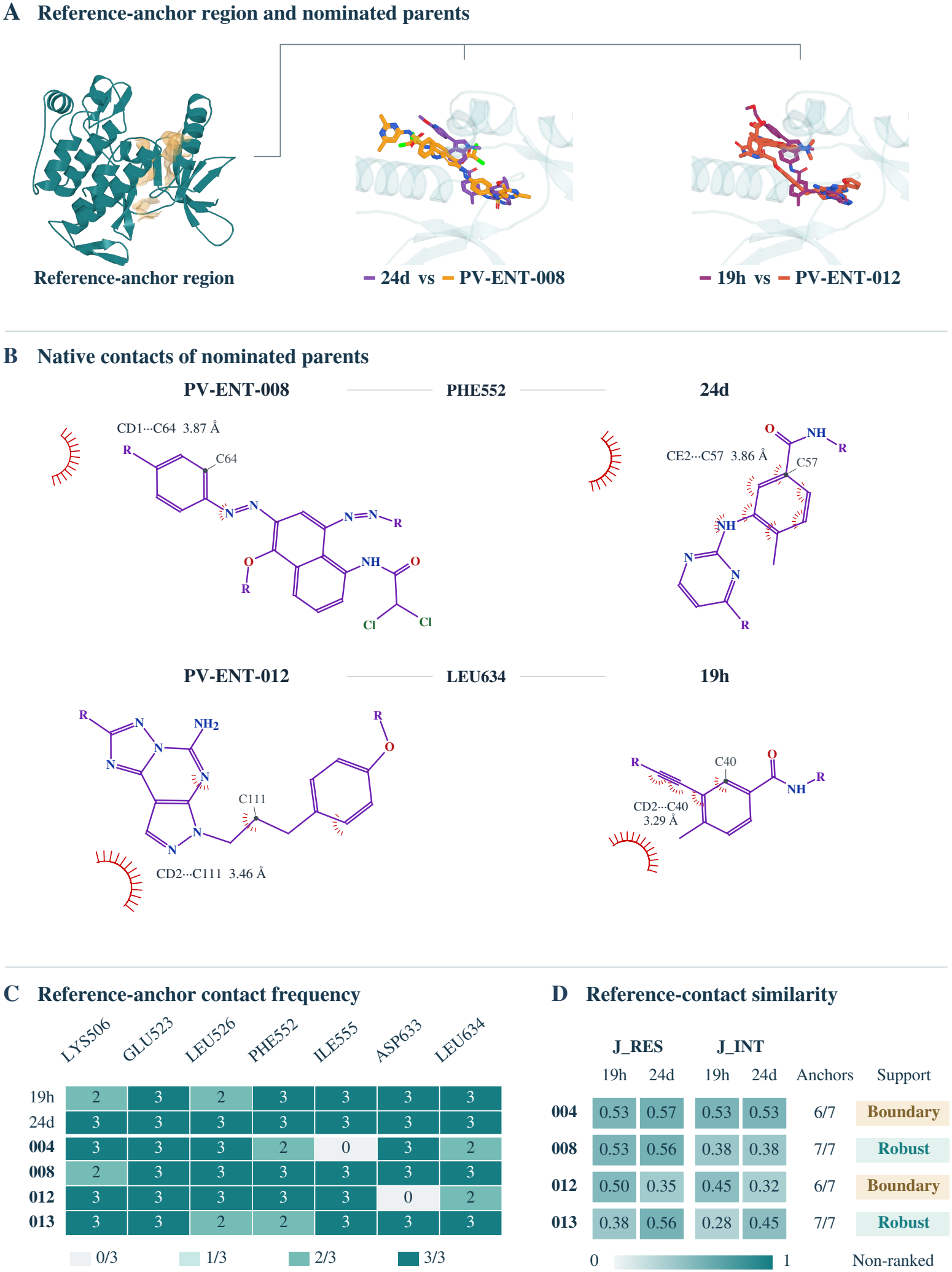
Two reference leads provide complementary comparisons of predicted ROR1 contacts. **A,** The predicted ROR1 reference-anchor region and protein-aligned comparisons of the two parents nominated for experimental testing: 24d with 008 and 19h with 012. Both comparisons use the common 24d protein frame. **B,** Native LigPlot+ excerpts from the selected seed-17 complexes show type-1 nonbonded contacts at PHE552 for 008 and 24d and at LEU634 for 012 and 19h. Each parent is paired with the reference having the higher consensus residue-set Jaccard similarity in panel D. Red spokes denote nonbonded contacts. Distances are between the labeled protein and ligand atoms in the selected complexes. R marks omitted ligand continuation. Complete maps are in Supplementary Fig. 10. **C,** Counts (0–3 seeds) of native PLIP contacts at seven reference anchors; zero denotes no detection in evaluable structures. **D,** Consensus residue-set (*J*_RES_) and interaction-type (*J*_INT_) similarity, anchor coverage and support for nomination. Boundary support indicates a value at the retention cutoff.

Local native interaction maps further distinguished shared pocket chemistry from global backbone superposition. Two-dimensional LigPlot+ projections confirmed matching nonbonded contacts at PHE552 for 008 and 24d and at LEU634 for 012 and 19h (Fig. 4B; Supplementary Fig. 10), alongside predicted hydrogen bonds (donor–acceptor distances 2.64–3.31 Å) at GLU523 for 013/24d and ASP633 for 004/19h. After protein C*α* alignment to the 24d frame (Fig. 4A), parent 013 maintained a close backbone match (C*α* RMSD 1.20 Å), whereas 004 diverged substantially (4.00 Å; Supplementary Fig. 7), confirming that contact comparisons are most reliably evaluated in native complex coordinates rather than global superpositions.

### Target-resolved reassessment decouples molecular simplification from contact retention

We next reassessed eight registered SynCraft derivatives generated from Current4 parents without ROR1 coordinates, encompassing pendant-group deletions, fourfold halogen replacement, furan deletion and linker shortening (Fig. 5B; where k2/k5 indicate few-shot prompt counts and p1/p2 independent generation passes). Protein-aligned overlays of representative pairs (008/008-k2p1 and 012/012-k2p1; seed 17) localized both derivatives within their parental binding regions (Fig. 5A), sharing five and six reference anchors across seeds, respectively.

**Fig. 5.**
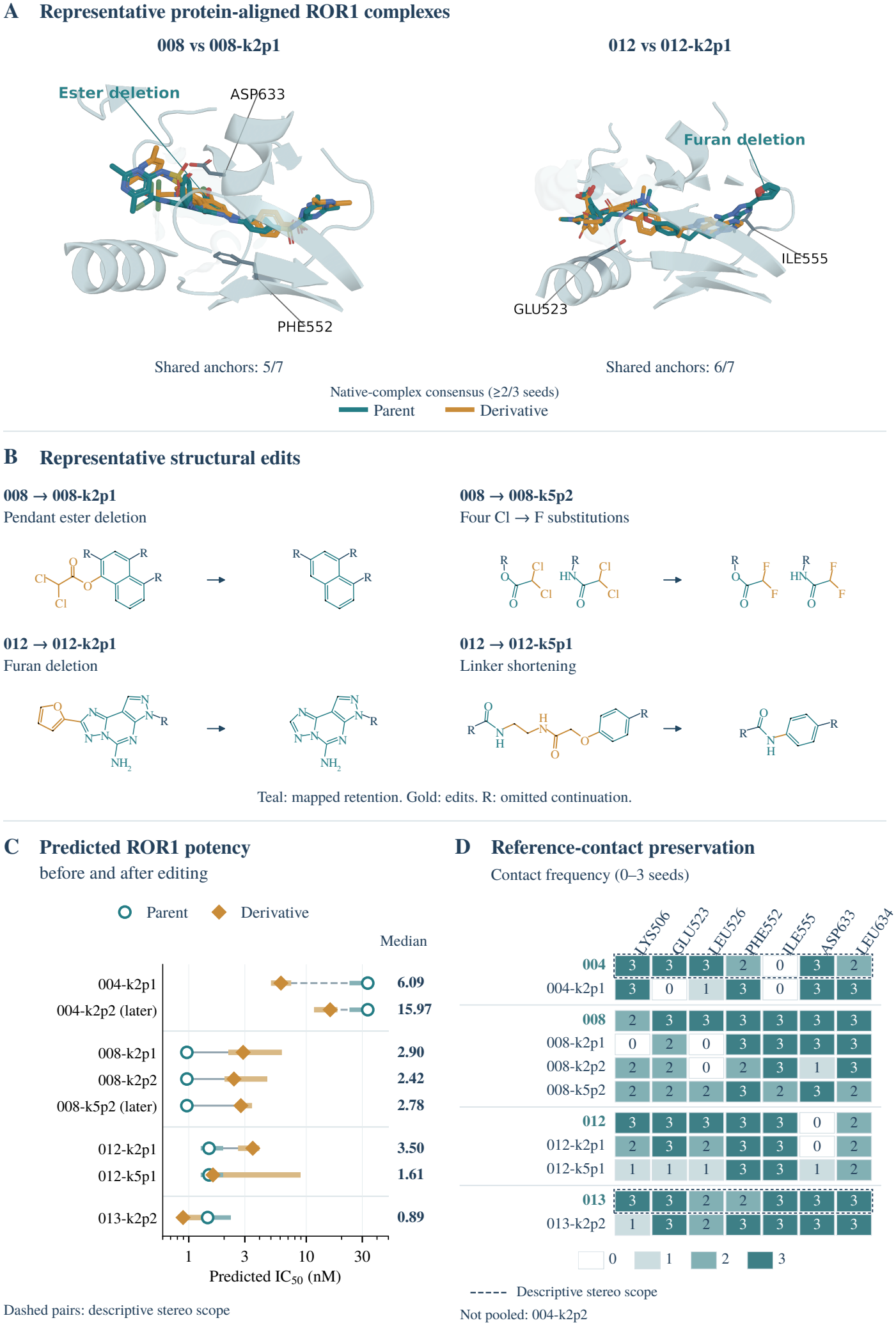
SynCraft edits alter predicted potency and residue contacts in different ways. **A,** Representative seed-17 selected-affinity models of parent (teal) and derivative (gold) complexes are aligned through 162 canonical C*α* atoms in the 24d frame. Labeled residues mark parent-frame positions; shared anchors (5/7 and 6/7) were assessed separately in native complexes across seeds. **B,** Representative edits. Teal marks retained structure, gold the edit and R omitted continuation (Supplementary Fig. 14). **C,** Median predicted IC_50_ and full range across three seeds. Later-batch estimates are distinguished; dashed pairs have source-undefined stereochemistry. **D,** Contact frequency at each reference anchor (0–3 seeds). Zero denotes evaluable non-detection. Outlined 004/013 rows are descriptive. Later-batch 008-k5p2 has graph-matched contacts. For 004-k2p2, panel C reports a three-seed median predicted IC_50_ across different realized stereoisomers; panel D omits pooled contacts because the original analysis used PDB-inferred ligand connectivity and a parent-derived residue set.

Target-resolved D2 inference revealed clear divergence between scaffold simplification, contact conservation and predicted potency (Fig. 5C,D). Pendant-group truncation of 008 raised median predicted IC_50_ from 0.963 nM to 2.902 nM (008-k2p1) and 2.425 nM (008-k2p2) while preserving 5/7 anchors. In contrast, furan deletion in 012-k2p1 raised median predicted IC_50_ from 1.487 to 3.505 nM while retaining all 6/7 parental anchors. A second 012 edit, 012-k5p1, returned a lower median (1.607 nM) but suffered wide cross-seed instability (1.484–8.485 nM) and inconsistent pocket contacts. Strikingly, fourfold Cl-to-F replacement in 008-k5p2 shifted median predicted IC_50_ to 2.777 nM yet preserved all 7/7 predefined anchors in at least two of three seeds under the registered ligand graph (Supplementary Methods 16). Enforcing ASSIGN’s two-stage stereochemical gate further flagged and excluded derivatives 004-k2p1, 004-k2p2 (whose median of 15.972 nM pooled distinct realized diastereomers and whose contact set was therefore excluded from pooled comparisons) and 013-k2p2 from experimental nomination, preventing unresolved mixtures from confounding downstream assays.

### Property–contact trade-offs structure six paired mechanistic probes

Every SynCraft edit reduced molecular weight (by 42.04–126.93 Da) and shifted candidates partway toward 19h and 24d in MW–QED space, with QED gains ranging from *<* 0.001 (008-k5p2) to +0.068 (004-k2p1; Fig. 6A,B; Supplementary Table 13). However, property gains frequently traded off against pocket engagement or individual ADMET liabilities (Fig. 6C; Supplementary Fig. 17; Supplementary Data 2). The steepest mass drop, *−*126.93 Da in 008-k2p1 (QED +0.039), coincided with loss of two reference anchors (7 *→* 5) and a threefold potency shift (0.963 *→* 2.902 nM). Across predicted ADMET endpoints, 008-k2p1 lowered P-gp and CYP2C9 inhibition probabilities relative to 008 while increasing hERG-blocking probability; conversely, furan deletion in 012-k2p1 lowered cLogP by 1.26 units and raised predicted aqueous solubility by 0.445 log(mol/L) alongside reduced Caco-2 permeability.

**Fig. 6.**
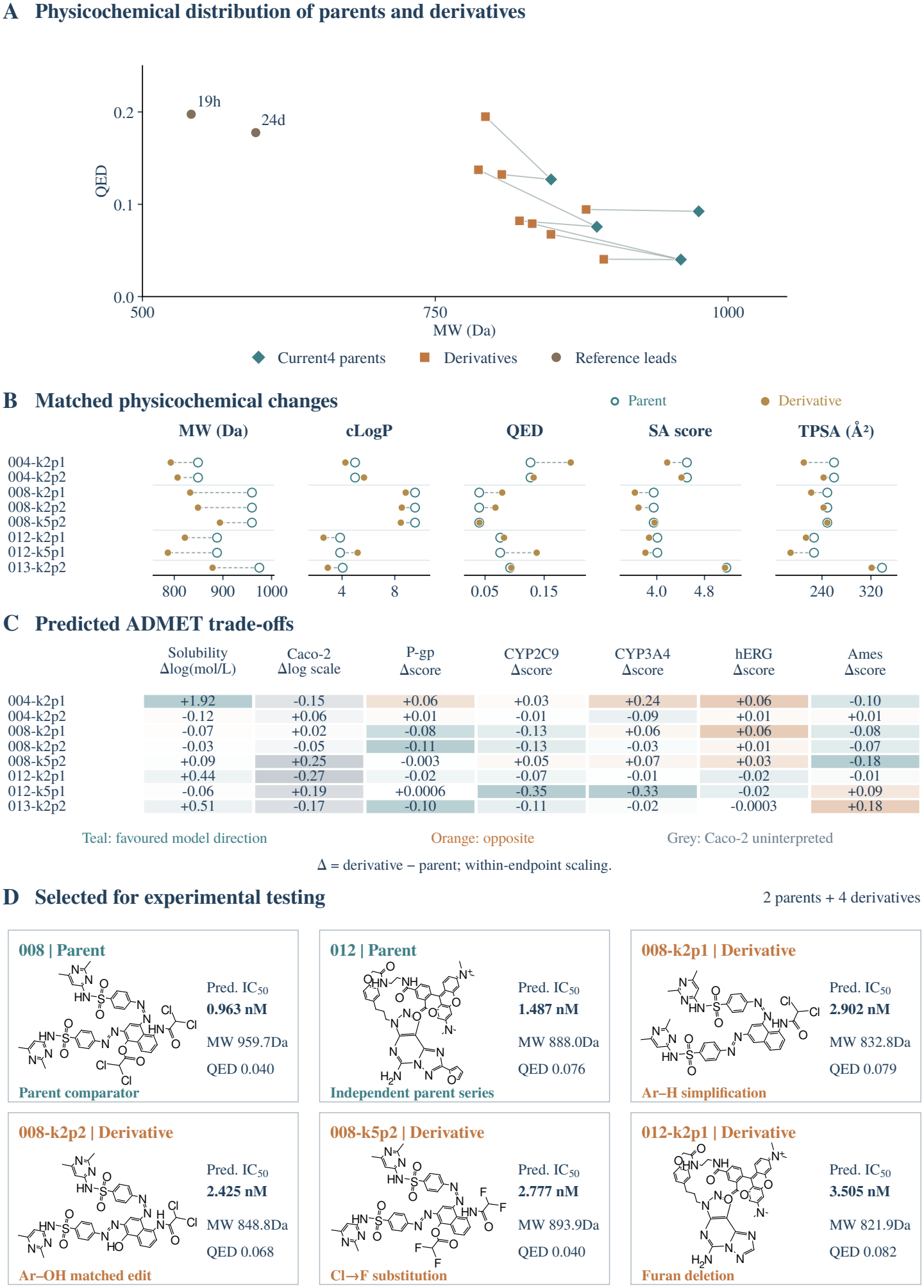
Property changes after editing and six compounds selected for experimental testing. **A,** Distribution of four Current4 parents (teal diamonds), eight SynCraft derivatives (orange squares), and reference leads 19h and 24d (brown circles) in the space defined by molecular weight (MW) and quantitative estimate of drug-likeness (QED). Thin lines connect each parent to its corresponding derivatives. **B,** Each row shows one matched parent–derivative pair. Dashed lines connect the parent (open symbol) and derivative (filled symbol) values for MW, cLogP, QED, synthetic accessibility score and topological polar surface area. **C,** Derivative-minus-parent changes in seven predicted ADMET endpoints: solubility, Caco-2 permeability, P-gp inhibition, CYP2C9 inhibition, CYP3A4 inhibition, hERG blocking and Ames mutagenicity. Solubility is in log(mol/L); Caco-2 is in log(10*^−^*^6^ cm/s) and is shown in grey, with no favorable direction assigned. Teal indicates higher solubility or a lower classification score; orange indicates the reverse. Intensity is scaled within each endpoint. Supplementary Table 13 lists descriptors; Supplementary Fig. 17 shows selected ADMET endpoints. Supplementary Data 2 contains all 41 outputs and validity flags. **D,** Structures, predicted IC_50_, MW and QED for parents 008 and 012 and their four nominated derivatives: 008-k2p1, 008-k2p2, 008-k5p2 and 012-k2p1.

Rather than collapsing these opposing signals into an arbitrary composite score, ASSIGN structured a six-compound nomination panel—parents 008 and 012 paired with four stereochemically unambiguous derivatives (008-k2p1, 008-k2p2, 008-k5p2 and 012-k2p1; Fig. 6D; Table 1)—representing four falsifiable within-series mechanistic hypotheses: (1) broad pendant-group truncation (008 vs 008-k2p1), (2) isolated Ar–H versus Ar–OH substitution on the simplified scaffold (008-k2p1 vs 008-k2p2), (3) peripheral fourfold Cl-to-F halogenation that retains all seven anchors (008 vs 008-k5p2), and (4) anchor-conserving furan deletion that improves lipophilicity and solubility (012 vs 012-k2p1). Explicit structural-alert auditing documented one azo-linked PAINS alert across the 008 series versus zero in the PAINS-free 012 series, alongside two to three Brenk alerts and uniformly high molecular weights (821.9–959.7 Da) with modest binary binding probabilities (0.043–0.103; Supplementary Table 14). Retaining both parents and pairing specific edits directly defines the biochemical controls and counter-screens required for unambiguous experimental testing.

**Table 1.** Six nominated ROR1 parent and derivative compounds structured as paired mechanistic probes. All predicted IC_50_ values are three-seed medians from full-pseudokinase Boltz-2 D2 inference (median binary binding probabilities in parentheses), and physicochemical descriptors and structural alerts derive from the uniform RDKit 2025.09.5 evaluation (Supplementary Table 13; Supplementary Table 14). Reference anchors are counted out of the seven consensus residues shared by 19h and 24d (*≥* 2*/*3 seeds). Parentheses in MW and cLogP denote derivative-minus-parent shifts.

| Compound | Structural role | MW (Da) | cLogP | QED | Pred. IC<sub>50</sub> (nM) | Anchors | PAINS/Brenk | Falsifiable mechanistic contrast |
|---|---|---|---|---|---|---|---|---|
| 008 | Parent (Series 1, *Z*-azo) | 959.7 | 9.54 | 0.040 | 0.963 (0.103) | 7/7 | 1 / 3 | Series-1 baseline comparator (azo counter-screen control) |
| 008-k2p1 | Pendant deletion (Ar–H) | 832.8 (−126.9) | 8.83 (−0.71) | 0.079 | 2.902 (0.097) | 5/7 | 1 / 2 | Tests mass reduction against loss of two anchors and hERG/CYP shift |
| 008-k2p2 | Pendant deletion (Ar–OH) | 848.8 (−110.9) | 8.53 (−1.00) | 0.068 | 2.425 (0.098) | 5/7 | 1 / 2 | Isolates Ar–H versus Ar–OH polar substitution on truncated scaffold |
| 008-k5p2 | Fourfold Cl→F | 893.9 (−65.8) | 8.46 (−1.08) | 0.040 | 2.777 (0.043) | 7/7 | 1 / 2 | Tests peripheral fluorination preserving all 7 anchors despite higher IC<sub>50</sub> |
| 012 | Parent (Series 2) | 888.0 | 3.85 | 0.076 | 1.487 (0.101) | 6/7 | 0 / 3 | PAINS-free Series-2 baseline comparator (19h-aligned profile) |
| 012-k2p1 | Furan deletion | 821.9 (−66.1) | 2.59 (−1.26) | 0.082 | 3.505 (0.079) | 6/7 | 0 / 3 | Tests solubility gain (+0.445 log mol/L) with full 6/7 anchor retention |

### Modular cross-target auditing and deterministic fault referral

To verify deterministic governance in ASSIGN’s agent layer, we evaluated eight one-shot workflows spanning routine synthetic execution, a frozen replay of the 864-entry ROR1 dataset and six injected failure modes (Supplementary Table 10). Both the routine synthetic workflow and the frozen ROR1 replay completed all six auditing operations, with the frozen ROR1 replay reproducing the exact Current4 retention set, whereas all six fault conditions—identity mismatch, missing input, source-hash mismatch, protocol mismatch, incomplete contacts and missing authorization—halted execution and escalated cleanly for human review.

Finally, we evaluated modular cross-target portability on human P2Y14 receptor (P2Y14R; UniProt Q15391; Fig. 7), addressing incomplete experimental coordinates and external generative editing engines. Missing-atom-aware contact auditing compared an archived predicted complex of screening candidate 84128150 against two experimental agonist structures—UDP-glucose (PDB 9J0B) and UDP-glucuronic acid (PDB 9J0I)—across jointly classifiable positions (166, 159 and 234 residues, respectively). At a 4.0-Å heavy-atom cutoff, 84128150 shared 9/22 union positions with 9J0B (*J*_RES_ = 0.409; Fig. 7C) and 9/21 with 9J0I (*J*_RES_ = 0.429), compared with 18/21 overlap between the two experimental agonist structures (*J*_RES_ = 0.857); 11/13 predicted candidate contacts and all reference contacts (20/20 and 19/19) were jointly classifiable, and this structural separation held consistently across 3.5–5.0 Å cutoffs (Supplementary Fig. 20; Supplementary Fig. 21). Independently, for screened candidate 89380218, the workspace coupled externally proposed LLM edits (Record A) directly to deterministic RDKit verification, ADMET-AI profiling, assay-resolved ChEMBL provenance for antagonist PPTN (Supplementary Fig. 22) and structured report export (Fig. 7D–F).

**Fig. 7.**
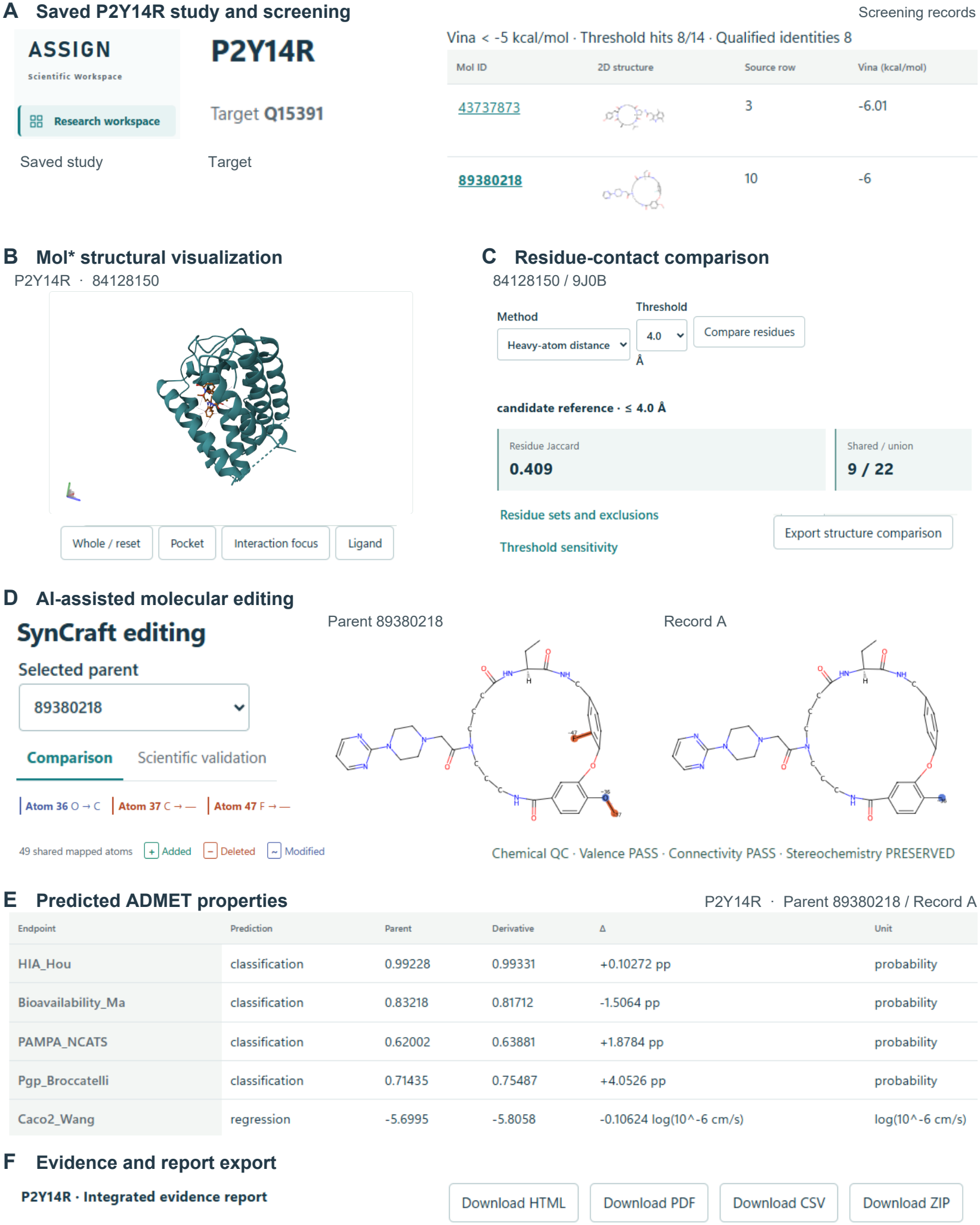
ASSIGN scientific workspace for modular structural auditing and molecular-edit tracking. **A,** Saved human P2Y14 receptor (P2Y14R; Q15391) study and screening records. Eight of 14 records had Vina scores below *−*5 kcal/mol; compound 89380218 was selected for editing. **B,** Mol* viewer displaying the archived predicted P2Y14R complex of screening candidate 84128150. **C,** Missing-atom-aware contact comparison between predicted complex 84128150 and the experimental UDP-glucose agonist complex (9J0B) at a heavy-atom cutoff of 4.0 Å. Across jointly classifiable positions, the two complexes shared 9 of 22 positions in their contact union (Jaccard index, 0.409). **D,** Atom-mapped comparison of screened parent 89380218 and its registered derivative, Record A, linking external DeepSeek-proposed edits to deterministic RDKit chemical checks. **E,** Five CPU-generated ADMET-AI predictions for 89380218 and Record A, with differences and units. **F,** Saved P2Y14R audit report with HTML, PDF, CSV and ZIP export options.

## Discussion

Selecting ROR1 parent scaffolds by dual-reference contact auditing altered three of four retained candidates relative to potency ranking alone without changing the underlying Boltz-2 affinity estimates. Whereas predicted potency identified which molecules scored most favorably below the 100-nM ceiling, the contact criteria asked which candidates also reproduced residue interactions shared by known ROR1-tailored chemotypes, with membership remaining sensitive to the chosen similarity and anchor thresholds. Keeping both ROR1-tailored series (19h and 24d) as two complementary model-based references proved essential: 012 matched 19h while 013 matched 24d, capturing distinct pocket signatures whereas either reference alone retained only three of the four Current4 parents ^10,11^. That even these experimentally validated ROR1 inhibitors registered modest binary binding probabilities (0.214 and 0.119) on the noncanonical pseudokinase construct underscores why conditional predicted IC_50_ values should be interpreted alongside explicit pocket-contact consensus rather than in isolation.

At the inference layer, the matched D2 ablation resolves a subtle architectural hazard in cropped cofolding pipelines. Because sequence cropping shifts complex-wide atom indices prior to affinity diffusion, unmapped restraints fail silently while leaving predicted IC_50_ values nearly indistinguishable (0.949– 1.078-fold ratios) and gross covalent geometry intact. For 008, standard inference inverted the registered Z-azo bond into an E configuration without flagging an affinity anomaly. Combining affinity-stage physical guidance with post-cropping atom-index remapping restored 9/9 (45/45 internal sample) stereochemical fidelity across the tested compounds and seeds without model retraining, ensuring that affinity estimates in these cropped ROR1 evaluations remained attached to the registered stereoisomers.

At the optimization layer, ASSIGN closes the feedback loop between target-blind generative editors and structure-guided medicinal chemistry. SynCraft proposes edits to improve synthetic accessibility without receptor coordinates ^13^, and QED rewards molecular-weight reduction intrinsically ^20^. Target-resolved reassessment revealed that seemingly favorable mass reductions (42.0–126.9 Da) decouple sharply from pocket anchor conservation and endpoint-specific ADMET trends: 008-k2p1 sacrificed two anchors and elevated hERG risk despite lowering P-gp/CYP2C9 scores, whereas 008-k5p2 and 012-k2p1 preserved all parental anchors despite higher predicted IC_50_ values, with 012-k2p1 delivering a +0.445 log(mol/L) solubility gain. Enforcing a two-stage stereochemical gate further prevented unresolved diastereomeric mixtures (004-k2p1, 004-k2p2, 013-k2p2) from entering single-isomer nomination, yielding a six-compound panel structured around four falsifiable parent–derivative contrasts (Table 1).

Within the broader landscape of AI-driven chemical agents, ChemCrow and Coscientist pioneered LLM tool orchestration ^14,15^, while LIDDiA, AgentD, MolClaw and MADDIE advanced multi-step search, modular execution and worker coordination ^16–19^. ASSIGN addresses a distinct governance layer downstream of tool invocation: enforcing deterministic chemical-identity and source-integrity checks, preserving multi-evidence transparency across conflicting structural and ADMET readouts, and mandating human-review holds whenever inputs, protocols or stereochemical specifications fail. The independent P2Y14R workspace confirms that these auditing primitives—missing-coordinate-aware contact evaluation alongside Mol* inspection ^21^, external edit registration and assay-resolved ChEMBL provenance—transfer directly to a second receptor family without re-engineering the core decision rules.

Several methodological boundaries define the scope of this purely computational study and guide follow-up validation. The six nominated ROR1 compounds are paired mechanistic probes rather than optimized drug-like leads: experimental progression requires confirming single-isomer identity, purity and aqueous solubility, followed by orthogonal biophysical ROR1 binding assays (including aggregation, redox and photoisomerization counter-screens for the azo-containing 008 series), selectivity profiling and cellular target-engagement studies. On the benchmarking front, the matched D2 stereochemical control evaluated three compounds across three seeds; extending this comparison across larger multi-target cofolding benchmarks, calibrating ADMET-AI v2 applicability domains on beyond-Rule-of-5 chemotypes, and conducting prospective blinded multi-agent and cross-target evaluations represent clear priorities for future validation.

Taken together, ASSIGN connects chemistry-aware ROR1 screening and molecular-edit reassessment to two parents and four derivatives that were nominated to test whether pendant-group simplification, Ar–H versus Ar–OH substitution, anchor-preserving fourfold fluorination and a furan deletion predicted to improve solubility yield the expected activity and property differences within matched chemical series.

## Methods

### Study design and ASSIGN framework

We used ROR1 to study two decisions: which parent compounds to retain from a screen and which parent–derivative comparisons to nominate for experimental testing (Fig. 1). We first established chemical identity, compared predicted potency and reference contacts, and annotated property liabilities. We then evaluated registered molecular edits against their parents. Human reviewers considered disagreements between these observations and selected the experimental comparisons without reducing the evidence to a single score.

The screening records and the Boltz-2, SynCraft and ADMET calculations came from separately conducted studies. The ASSIGN agent checked identity, retrieved existing D2 results, summarized contacts and properties, applied decision rules and referred exceptions to a researcher. These operations supported evidence integration and human nomination; their execution was evaluated separately (Methods, *Agent evaluation and supplementary analyses*).

### DrugCLIP/Vina screening and chemical identity reconciliation

DrugCLIP website retrieval yielded 244 records. Applying the recorded AutoDock Vina criterion of *< −*6 kcal/mol retained 32 records ^22,23^. Structure-based reconciliation of these records resolved 18 distinct registered chemical identities. The local ChEMBL-derived inventory contained 6,084,758 SMILES–target-name records; this inventory count is separate from the retrieved screening set.

We matched structures by isomeric SMILES, full InChIKey and SDF rather than by candidate number. We preserved specified stereochemistry and left unspecified configurations unassigned. The 18 candidates formed the pool for parent selection. Six literature compounds provided a separate comparison set: 19h/LDR102, 24d, compound-59, compound-9i, ARI-1 and Strictinin (Supplementary Methods 1; Supplementary Table 1).

### ROR1 representation and chemistry-aware inference

The panel comprised five regions of canonical human ROR1 (Q01973; 937 residues): the immunoglobulin-like, cysteine-rich, kringle and pseudokinase domains and an operational C-terminal region. Seven 80-residue windows provided finer regional context (Supplementary Table 2). The 24 molecules, 12 constructs and three seeds (17, 29 and 43) defined 864 prediction entries. Primary comparisons used the full pseudokinase domain (residues 473–746), not the lowest value across windows. D2 was used for all 864 entries, in both the original and subsequent batches. Candidate screening used the three-seed median for each of the 18 parents, based on these 54 full-pseudokinase predictions (Supplementary Methods 2).

Boltz-2 predicts complex structures and affinity ^12^. In Boltz-2, sequence cropping shifts complex-wide atom indices prior to affinity sampling: disabling affinity-stage physical guidance (baseline B) leaves stereochemical restraints inactive during affinity diffusion, whereas enabling physical guidance without post-cropping index remapping binds ligand restraints to shifted atom indices or halts on invalid mappings. D2 therefore modifies inference without retraining by coupling affinity-stage physical guidance with identity-preserving remapping of atom-level constraints after cropping as an architecturally integrated intervention. We matched atoms between the full input and cropped representation by structure record, chain, residue, atom name and element, preserving connectivity. Constraint indices were reassigned only when the required atoms had unambiguous matches; invalid or unrepresentable assignments stopped processing rather than falling back to another record. Remapping changed index fields, not coordinates or non-index features. Affinity-stage physical guidance then used the remapped constraints during sampling, with affinity FK and contact guidance disabled. We retained the native selection rule: the internal affinity sample with the highest interface predicted TM-score (iPTM) was selected before examining its geometry or predicted potency. We checked connectivity, specified stereochemistry and, where applicable, geometry and correspondence to the inputs of the affinity prediction heads. Confirmed identity or stereo failures were excluded; defined local warnings or unresolved imine geometry remained conditional. Sampling and qualification criteria are given in Supplementary Table 3, Supplementary Table 4 and Supplementary Fig. 1.

For the saved log_10_ micromolar affinity output *a*, we calculated

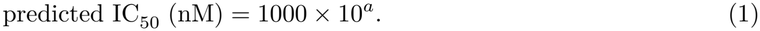

Boltz-2’s built-in molecular-weight correction remained enabled in both baseline B and D2 runs (Supplementary Table 3); we applied no additional post-hoc molecular-weight rescaling after converting *a* to nanomolar units. We report the median across the three seeds alongside the binary binding probability output (Supplementary Table 14); missing or invalid values were not imputed. The model documentation recommends comparing affinity among active binders ^24^. For these candidates, whose ROR1 binding has not been established, we used predicted IC_50_ strictly as an exploratory within-cohort prioritization measure alongside contact consensus.

### Reference-guided contacts and evidence-based prioritization

We used PLIP to identify contacts in the native selected complexes, using each ligand’s registered connectivity and canonical ROR1 numbering ^25^. A consensus contact had to occur in at least two of the three seeds. The predicted complexes of 19h/LDR102 and 24d served as separate references ^10,11^. Their consensus profiles shared seven residues: LYS506, GLU523, LEU526, PHE552, ILE555, ASP633 and LEU634. We counted how many of these anchors recurred for each candidate. To compare complete contact sets, we used the Jaccard similarity

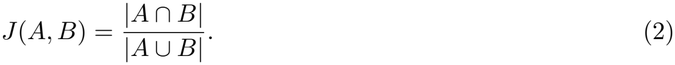

Here *J*_RES_ compares sets of residues and *J*_INT_ compares sets of residue–interaction-type pairs. Anchor coverage counts residues, not individual bonds (Supplementary Methods 4; Supplementary Table 7).

Retention required passing or explicitly conditional structural evidence, pseudokinase-domain median predicted IC_50_ *<* 100 nM, *J*_RES_*≥* 0.50 to at least one reference and at least six of the seven anchors. These fixed criteria combine a predicted-potency ceiling, a contact-residue intersection comprising at least half of the union with one reference, and recurrence of most shared reference anchors. We call the resulting unranked group Current4. Neither *J*_INT_ nor property annotations imposed an additional cutoff. We compared membership with the four lowest median predicted IC_50_ values and examined fixed threshold alternatives without retuning the original criteria (Supplementary Table 5; Supplementary Methods 6).

For representative overlays, we aligned canonical protein C*α* atoms and applied the transformation to each entire complex, without fitting the ligands. LigPlot+ supplied complementary two-dimensional maps using a detection method distinct from PLIP ^26^. The *≤* 3.5-Å heavy-atom cutoff applied to selected hydrogen-bond illustrations, not to all contacts or to protein alignment (Supplementary Fig. 6; Supplementary Fig. 7; Supplementary Fig. 10).

### SynCraft molecular editing and derivative reassessment

We used SynCraft to propose edits intended to simplify the parent molecules ^13,27^. The model received atom-mapped parent structures, optimization objectives and examples, but no ROR1 coordinates or contact rules. The k2 and k5 labels identify few-shot settings rather than numbers of edited atoms. We reconstructed each edited graph, restored source-defined stereochemistry on unchanged elements and checked the resulting identity against the registered structure. We did not assign previously unspecified stereocenters (Supplementary Table 12; Supplementary Fig. 14).

Eight derivatives were registered and reassessed against their parents. The six initial derivatives and two later additions (004-k2p2 and 008-k5p2) used the same D2 core, pseudokinase input, seeds and sample-selection rule; batch provenance was retained for each comparison (Supplementary Methods 16; Supplementary Table 14). We estimated consensus contacts from native structures and compared Jaccard sets over common residue coverage. For two representative parent–derivative overlays, we aligned seed17 complexes to the 24d frame using 162 common C*α* atoms. The displayed side chains identify spatial landmarks; shared contacts were determined independently across seeds.

We evaluated source-undefined stereochemistry and cross-seed variation before pooling contacts. For 004-k2p2, the predicted stereoisomer varied across seeds, and the original contact analysis used ligand connectivity inferred from PDB coordinates rather than the registered bond graph. We therefore retained its numerical potency summary but excluded its contacts from the pooled matrix. For 008-k5p2, the later analysis used the registered graph and the same seven evaluable anchors. We distinguished fixed-anchor coverage from pairwise reference *J*_RES_ and retained the separate batch designation.

### Physicochemical and ADMET assessment

We compared molecular weight (MW), calculated octanol–water partition coefficient (cLogP), topological polar surface area (TPSA), quantitative estimate of drug-likeness (QED) and synthetic accessibility score (SA). RDKit descriptors, Lipinski and Veber criteria, and PAINS and Brenk alerts characterized properties and structural liabilities ^20,28–33^. The screening-stage descriptors used RDKit 2026.03.4 and the focused 14-compound parent–derivative comparison used RDKit 2025.09.5, with all shared descriptors agreeing to within 10*^−^*^9^ (^34^; Supplementary Methods 15). SA values in that comparison came from the uniform implementation rather than the separate earlier calculation (Supplementary Table 8; Supplementary Table 13).

We used the same ADMET-AI v2 model configuration across the 14 compounds. The original platform paper describes v1; the software reference documents the v2 implementation used here ^35,36^. We retained all 41 endpoints with their numerical validity flags. The main comparison covers solubility, Caco-2 permeability, P-glycoprotein (P-gp) inhibition, CYP2C9 and CYP3A4 inhibition, hERG blocking and Ames mutagenicity. Solubility is reported in log(mol/L). Caco-2 retains the source scale of log(10*^−^*^6^ cm/s), without assigning a favorable direction. Classification scores refer to the individual model tasks; out-of-range predictions were excluded only for that endpoint, without clipping.

We calculated each difference as derivative minus parent. Property and ADMET changes were interpreted alongside three-seed potency medians, ranges and contact recurrence, without a composite score or significance testing. Supplementary Table 13 reports uniform descriptors and alerts, Supplementary Fig. 17 shows selected ADMET endpoints, and Supplementary Data 2 contains all 41 outputs with validity flags (worksheets S15_ADMET14_raw and S15_ADMET14_range_QA). Paired property changes are shown in Supplementary Fig. 15.

### Experimental candidate nomination

After reviewing identity, structural evidence, predicted potency and properties, the authors chose comparisons for which an assay result could be interpreted in relation to a defined chemical edit. Parents 008 and 012 supplied within-family comparators. In the 008 series, 008-k2p1 and 008-k2p2 allow direct comparison of Ar–H and Ar–OH after pendant-group simplification. The separate 008-k5p2 edit replaces four chlorines with fluorines. In the 012 series, 012-k2p1 removes a furan group. These choices preserve both parent controls and contrasting edits; selection did not require a derivative to outperform its parent or to rank among the six lowest predicted values. Stereochemical eligibility operated at two distinct stages: computational screening (Gate0) preserved source-specified configurations without fabricating missing tetrahedral assignments in library records such as 004 and 013, whereas experimental nomination required unambiguously defined single-isomer structures so that biochemical readouts would not be confounded by unresolved diastereomeric mixtures; for 012-k5p1, predicted poses also varied across seeds.

### Computational controls and ablation studies

To isolate the effect of the combined D2 intervention, we matched baseline B and D2 for three compounds (003, 005 and 008) at seeds 17, 29 and 43. Both arms used the same ligand identities, pseudokinase construct, sequence alignment, checkpoints, sampling and maximum-iPTM selection. D2 added affinity-stage physical guidance with the atom remapping needed after cropping. We assessed preservation of specified stereochemistry in nine selected and 45 internal outputs per arm, and evaluated gross covalent geometry separately (Supplementary Fig. 11; Supplementary Fig. 12).

To assess what determined parent membership, we held chemical eligibility and the 100-nM predicted-potency ceiling fixed across the 16 primary-eligible candidates; conditional candidates 015 and 016 were excluded. We removed the *J*_RES_ criterion, the anchor criterion or both, and compared retained identities with those under the full rule. The four lowest predicted values provided a separate size-matched comparator (Supplementary Fig. 13; Supplementary Table 16).

### Residue contacts in an independent P2Y14 receptor example

For human P2Y14 receptor (P2Y14R; UniProt Q15391), we compared an archived predicted complex of compound 84128150 (seed 17, selected sample index 4) with two experimental agonist complexes: UDP-glucose (PDB 9J0B) and UDP-glucuronic acid (PDB 9J0I)^37^. A receptor residue contacted the ligand if their nearest observed heavy atoms lay within 4.0 Å in the source coordinates. For each pair of complexes, we calculated the Jaccard index of the contact sets at canonical positions classifiable in both. Incomplete coordinates without a demonstrated contact did not count as negatives (Supplementary Methods 20).

### Agent evaluation and supplementary analyses

We evaluated deterministic evidence-handling guardrails in eight one-shot agent cases: one routine synthetic case, six known faults and one replay of existing ROR1 data. The fault cases tested identity mismatch, missing input, source-hash mismatch, protocol mismatch, incomplete contacts and missing authorization. A scripted comparator used the same deterministic executor, verifying guardrail behavior independent of host-model configuration. We recorded completed operations and referral for human review; the cases were developer-known and each was observed once (Supplementary Table 10).

Exploratory Target Fishing retained the 180 original candidate-specific top-ten target pairs separately from an extended set with 179 evaluable positions. For each pair we used the lowest eligible-window prediction at seed17, distinguishing D2 results from native estimates and original targets from rank extensions. Differences in constructs and aggregation preclude a formal selectivity index (Supplementary Methods 10; Supplementary Fig. 8; Supplementary Fig. 9). Additional comparisons examined the O39 substituent within the 008 series and the independent N50-Me and S24-CO perturbations; the latter two were not SynCraft derivatives (Supplementary Fig. 18; Supplementary Fig. 19).

### Reporting summary

Further information on research design is available in the Nature Portfolio Reporting Summary linked to this article.

## Data availability

Numerical data underlying Figs. 2–7 and the corresponding supplementary plots are provided in the Source Data file. Full ROR1 screening identities, 864 on-target D2 records, contact sets and threshold-sensitivity grids (Supplementary Data 1), registered SynCraft molecular edits, derivative reassessments, all 41 ADMET-AI outputs with numerical validity flags and local functional-group perturbations (Supplementary Data 2), and candidate-specific off-target profiling datasets (Supplementary Data 3) are publicly archived at Zenodo (https://doi.org/10.5281/zenodo.24721487). P2Y14R residue-contact comparisons and assay-specific ChEMBL reference identifiers (CHEMBL4189951 and CHEMBL4362018) are documented in the Supplementary Information. Protein sequences are publicly available from UniProt (Q01973 and Q15391), and experimental P2Y14R structures are available from the Protein Data Bank (9J0B and 9J0I).

## Code availability

The ASSIGN platform source code, installation instructions and software documentation are publicly available at https://github.com/Evanxy666-ux/ASSIGN-scientific-workspace. Research scripts used for Boltz-2 D2 inference, threshold-sensitivity analyses and figure generation are archived at Zenodo (https://doi.org/10.5281/zenodo.24735526).

## Acknowledgements

Yang Wang acknowledges support from the Natural Science Foundation of Zhejiang Province (Grant No. MS27A040001) and the Natural Science Foundation of Wenzhou (Grant No. 2025G0009). This work was supported by the National Natural Science Foundation of China (Grant No. U24A2014), the Wenzhou Science and Technology Bureau (Grant No. ZY2024002), and the Major Scientific Research Project of Wenzhou Municipal Bureau of Science and Technology (Grant No. ZY2022024).

## Author contributions

Y.X. and Y.W. contributed equally to this work and jointly led study design, computational screening, structural and cheminformatics analyses, molecular-edit reassessment, evidence integration and manuscript writing. S.P., M.W., J.S. and Y.Z. jointly supervised complementary dimensions of the project spanning computational AI systems (S.P.), biomedical engineering (M.W.), biophysical modeling (J.S.) and translational oncology context (Y.Z.), and provided research resources and support. M.Z. and J.Z. contributed to technical discussions and methodological refinement.

## References

1. Fukuda, T., et al. Antisera induced by infusions of autologous Ad-CD154-leukemia B cells identify ROR1 as an oncofetal antigen and receptor for Wnt5a. Proc. Natl Acad. Sci. USA 105, 3047–3052 (2008).

2. Yu, J. et al. Wnt5a induces ROR1/ROR2 heterooligomerization to enhance leukemia chemotaxis and proliferation. J. Clin. Invest. 126, 585–598 (2016).

3. Zhang, S., et al. Ovarian cancer stem cells express ROR1, which can be targeted for anti–cancer-stem-cell therapy. Proc. Natl Acad. Sci. USA 111, 17266–17271 (2014).

4. Wang, M. L., et al. Zilovertamab vedotin targeting of ROR1 as therapy for lymphoid cancers. NEJM Evid. 1, EVIDoa2100001 (2022).

5. Jaeger-Ruckstuhl, C. A. et al. Phase I study of ROR1-specific CAR-T cells in advanced hematopoietic and epithelial malignancies. Clin. Cancer Res. 31, 503–514 (2025).

6. Balakrishnan, A. et al. Analysis of ROR1 protein expression in human cancer and normal tissues. Clin. Cancer Res. 23, 3061–3071 (2017).

7. Sheetz, J. B. et al. Structural insights into pseudokinase domains of receptor tyrosine kinases. Mol. Cell 79, 390–405.e7 (2020).

8. Hojjat-Farsangi, M. et al. First-in-class oral small molecule inhibitor of the tyrosine kinase ROR1 (KAN0439834) induced significant apoptosis of chronic lymphocytic leukemia cells. Leukemia 32, 2291–2295 (2018).

9. Ghaderi, A. et al. ROR1 is expressed in diffuse large B-cell lymphoma (DLBCL) and a small molecule inhibitor of ROR1 (KAN0441571C) induced apoptosis of lymphoma cells. Biomedicines 8, 170 (2020).

10. Luo, D. et al. Discovery of novel receptor tyrosine kinase-like orphan receptor 1 (ROR1) inhibitors for cancer treatment. J. Med. Chem. 67, 10655–10686 (2024).

11. Zheng, Q. et al. Optimization of 1-methyl-3-(pyridin-3-yl)-1H-indol derivatives as ROR1 inhibitors with improved activity and selectivity. J. Med. Chem. 68, 11188–11216 (2025).

12. Passaro, S. et al. Boltz-2: towards accurate and efficient binding affinity prediction. Preprint at bioRxiv 10.1101/2025.06.14.659707 (2025).

13. Li, J. & Lai, L. Guiding large language models to predict edit sequences for molecular synthesizability optimization. *Nat*. Mach. Intell. 8, 1537–1547 (2026).

14. Bran, A. M. et al. Augmenting large language models with chemistry tools. *Nat*. Mach. Intell. 6, 525–535 (2024).

15. Boiko, D. A., MacKnight, R., Kline, B. & Gomes, G. Autonomous chemical research with large language models. Nature 624, 570–578 (2023).

16. Averly, R., Baker, F. N., Watson, I. A. & Ning, X. LIDDIA: language-based intelligent drug discovery agent. In Proceedings of the 2025 Conference on Empirical Methods in Natural Language Processing 12004–12028 (Association for Computational Linguistics, 2025).

17. Ock, J. et al. Large language model agent for modular task execution in drug discovery. J. Chem. Inf. Model. 66, 2055–2068 (2026).

18. Zhang, L., et al. MolClaw: an autonomous agent with hierarchical skills for drug molecule evaluation, screening, and optimization. Preprint at arXiv https://arxiv.org/abs/2604.21937v2 (2026).

19. Liu, Y., et al. MADDIE: multi-agent drug discovery engine. Preprint at arXiv https://arxiv.org/abs/2610.16975v3 (2026).

20. Bickerton, G. R., Paolini, G. V., Besnard, J., Muresan, S. & Hopkins, A. L. Quantifying the chemical beauty of drugs. Nat. Chem. 4, 90–98 (2012).

21. Sehnal, D. et al. Mol* Viewer: modern web app for 3D visualization and analysis of large biomolecular structures. Nucleic Acids Res. 49, W431–W437 (2021).

22. Gao, B. et al. DrugCLIP: contrastive protein-molecule representation learning for virtual screening. In Advances in Neural Information Processing Systems 36, 44595–44614 (2023).

23. Trott, O. & Olson, A. J. AutoDock Vina: improving the speed and accuracy of docking with a new scoring function, efficient optimization, and multithreading. J. Comput. Chem. 31, 455–461 (2010).

24. Boltz developers. Boltz prediction documentation: affinity outputs. GitHub https://github.com/jwohlwend/boltz/blob/296ec7e93f3e098b0a120f0f2b966f6053bf3135/docs/prediction.md (accessed 6 October 2026).

25. Salentin, S., Schreiber, S., Haupt, V. J., Adasme, M. F. & Schroeder, M. PLIP: fully automated protein–ligand interaction profiler. Nucleic Acids Res. 43, W443–W447 (2015).

26. Laskowski, R. A. & Swindells, M. B. LigPlot+: multiple ligand–protein interaction diagrams for drug discovery. J. Chem. Inf. Model. 51, 2778–2786 (2011).

27. SynCraft-Core contributors. SynCraft-Core: official source repository. GitHub https://github.com/catalystforyou/SynCraft-Core/tree/557703e110b26a354afed2955ded5217837f6692 (2026).

28. Landrum, G. et al. RDKit: 2026_03_4 (Q1 2026) release. Zenodo 10.5281/zenodo.21291217 (2026).

29. Lipinski, C. A., Lombardo, F., Dominy, B. W. & Feeney, P. J. Experimental and computational approaches to estimate solubility and permeability in drug discovery and development settings. Adv. Drug Deliv. Rev. 23, 3–25 (1997).

30. Veber, D. F. et al. Molecular properties that influence the oral bioavailability of drug candidates. J. Med. Chem. 45, 2615–2623 (2002).

31. Ertl, P. & Schuffenhauer, A. Estimation of synthetic accessibility score of drug-like molecules based on molecular complexity and fragment contributions. J. Cheminform. 1, 8 (2009).

32. Baell, J. B. & Holloway, G. A. New substructure filters for removal of pan assay interference compounds (PAINS) from screening libraries and for their exclusion in bioassays. J. Med. Chem. 53, 2719–2740 (2010).

33. Brenk, R. et al. Lessons learnt from assembling screening libraries for drug discovery for neglected diseases. ChemMedChem 3, 435–444 (2008).

34. Landrum, G. et al. rdkit/rdkit: 2025_09_5 (Q3 2025) release. Zenodo 10.5281/zenodo.18428170 (2026).

35. Swanson, K. et al. ADMET-AI: a machine learning ADMET platform for evaluation of large-scale chemical libraries. Bioinformatics 40, btae416 (2024).

36. ADMET-AI contributors. ADMET-AI v2: official software and version documentation. Version 2.0.1. PyPI https://pypi.org/project/admet-ai/2.0.1/ (2026).

37. Gu, Q. et al. Structural insights into ligand recognition and activation of human purinergic receptor P2Y14. Cell Discov. 11, 48 (2025).

