## Supplementary Information for "ASSIGN: Agent-aSsisted, Structure-Informed and reference-Guided computational screeNing of small molecules"

[†] These authors contributed equally: Yi Xiao, Yang Wang.
[*] Corresponding authors: Songhao Piao (piaosh@hit.edu.cn);
Min Wu (minwoo2022@126.com);
Jianwei Shuai (shuaijw@wiucas.ac.cn);
Yanyan Zheng (yying33171@163.com).


Sections 1–12 describe the ROR1 constructs, ligand identities, contact definitions and sensitivity analyses used to compare candidates. They also document the scope of agent-assisted review, exploratory target profiling and controls for source-defined stereochemistry. Sections 13–19 report how candidate membership changes when contact rules are removed, how SynCraft edits affect predicted engagement and properties, and how local functional-group changes compare with the parent structures. Supplementary Tables 12–16 and the accompanying Supplementary Data provide the underlying comparisons. Section 20 describes the independent P2Y14R contact comparison and the PPTN chemical reference (Supplementary Figs. 20–22).

### Contents



**1 Molecular identity and protein representation** **3**

**2 Chemical identity and stereochemical controls during affinity inference** **4**

**3 Cohort definition, predicted potency and candidate retention** **7**

**4 Reference-contact comparisons** **8**

**5 Physicochemical descriptors and structural alerts** **11**
- 5.1 Chemical identity and requirements for experimental testing 12

**6 Sensitivity of candidate retention to the choice of criteria** **13**
- 6.1 Relaxed residue-contact sensitivity analysis 15

**7 Native-complex contacts and protein-aligned display frames** **15**

**8 Evaluation of human-supervised Agent execution** **28**

**9 Comparability of historical off-target evidence** **28**

**10 Target Fishing in the original Top10 and extended evaluable datasets** **29**
- 10.1 Protein inputs, prediction protocols and aggregation 29
- 10.2 Coverage, window minima and biological interpretation 30
- 10.3 Pair-level and window-level Supplementary Data 30

**11 Two-dimensional protein–ligand interaction profiles** **33**

**12 Controlled comparison of stereochemical preservation** **51**

**13 Effect of residue-contact criteria on candidate retention** **54**

**14 SynCraft molecular editing and structure registration** **54**
- 14.1 Chemical identity and stereochemical scope 54

**15 Physicochemical properties and predicted ADMET profiles** **55**

**16 D2 reassessment of predicted potency and residue contacts** **55**

**17 O39 in the matched Ar–H and Ar–OH derivatives** **56**

**18 N50 and S24 perturbations in a separate matched series** **57**

**19 Data for molecular edits, predictions and selection rules** **58**

**20 P2Y14 receptor contact comparisons and chemical reference** **80**

### 1 Molecular identity and protein representation

The cohort comprised 18 candidate and six reference compounds (Supplementary Table 1). We linked each identity to a SMILES/SDF structure and a full InChIKey. Supplementary Data relate the original candidate identifiers to these structures and specify which stereochemical elements were defined. We did not assign configurations missing from the source structures, including those of PV-ENT-004 and PV-ENT-013.

**Supplementary Table 1.** Chemical identifiers for the 18 ROR1 screening candidates and six reference compounds.

| Compound ID | Full InChIKey |
| --- | --- |
| *Candidate compounds* | |
| PV-ENT-001 | KDRVYCZIKGQBME-WMDMOZKJSA-N |
| PV-ENT-002 | OHMUKIWRHXAZQS-AMSMYSIXSA-N |
| PV-ENT-003 | WPICPWIIIBCXCV-NJGWPHBESA-N |
| PV-ENT-004 | LZRQRRSLSVSMLZ-OYVULNDXSA-N |
| PV-ENT-005 | IXHUMOCDXBDERV-UTIGHYLLSA-N |
| PV-ENT-006 | LDMXDOZAFHRBEB-DBNWQBLASA-N |
| PV-ENT-007 | YCFMRQGIVGBVLK-HBVZTMILSA-N |
| PV-ENT-008 | XUALNUBWOUYEJQ-JXGIUPSRSA-N |
| PV-ENT-009 | AZFBLLCNOQPJGJ-OZFKZPMASA-N |
| PV-ENT-010 | PSMXAXDCBZSGFU-UHFFFAOYSA-N |
| PV-ENT-011 | XCMRBURVMAUJOC-UBPLPQCFSA-N |
| PV-ENT-012 | UKMXRDZZVDKYFJ-UHFFFAOYSA-N |
| PV-ENT-013 | BPEHNBONCXLLJA-UHFFFAOYSA-N |
| PV-ENT-014 | LEQIUAAMTFZKRR-VMPREFPWSA-N |
| PV-ENT-015 | FEBNZTBVEOLTCY-QANYYLOASA-N |
| PV-ENT-016 | KNJUKLHUKKAGQX-FUFVLUMUSA-N |
| PV-ENT-017 | LPFZXQBRNYTAKP-LBXGFRNGSA-N |
| PV-ENT-018 | BYZHBOCLVQKPRZ-ZRBWWFCKSA-N |
| *Reference compounds* | |
| REF-19h-LDR102 | JOSUWBQNUKVUJH-UHFFFAOYSA-N |
| REF-24d | WGMWPZIVUKYJOR-UHFFFAOYSA-N |
| REF-ARI-1 | PUZCVJRGJCUWMV-QGZVFWFLSA-N |
| REF-Strictinin | FYIJLTSMNXUNLT-CXQFPWCTSA-N |
| REF-compound-59 | BZOCXWZSKJRZAU-UHFFFAOYSA-N |
| REF-compound-9i | PMQRPSUTGBWMRJ-UHFFFAOYSA-N |

We defined 12 ROR1 inputs by inclusive residue coordinates in the canonical Q01973 sequence (Supplementary Table 2). Five represented full domains or operational regions, including the designated C-terminal segment; seven were 80-residue localization windows. These regions were not independently verified pockets. We compared candidates using the full pseudokinase region (PSEUDOKINASE-FULL), not the most favorable window. The fixed-length fallback illustration was not an accuracy comparator.

**Supplementary Table 2:** ROR1 sequence constructs and localization windows. All identifiers carry the prefix ROR1-. The panel comprises four full domains, one operational C-terminal region and seven 80-residue windows.

| Construct suffix | Representation | Q01973 residues | Length (aa) |
| --- | --- | --- | --- |
| IG-FULL | Full domain | 42–147 | 106 |
| CRD-FULL | Full domain | 165–299 | 135 |
| KRINGLE-FULL | Full domain | 312–391 | 80 |
| PSEUDOKINASE-FULL | Full domain | 473–746 | 274 |
| PSEUDOKINASE-W01 | Localization window | 473–552 | 80 |
| PSEUDOKINASE-W02 | Localization window | 538–617 | 80 |
| PSEUDOKINASE-W03 | Localization window | 602–681 | 80 |
| PSEUDOKINASE-W04 | Localization window | 667–746 | 80 |
| CTERMINAL-FULL | Operational region | 747–937 | 191 |
| CTERMINAL-W01 | Localization window | 747–826 | 80 |
| CTERMINAL-W02 | Localization window | 803–882 | 80 |
| CTERMINAL-W03 | Localization window | 858–937 | 80 |

### 2 Chemical identity and stereochemical controls during affinity inference

D2 modifies Boltz-2 affinity inference[1,2] without retraining the model. Cropping the protein changes the numerical indices of atoms in the complex. D2 therefore maps ligand atoms from the full input to the cropped representation before applying affinity-stage physical guidance.

We matched atoms by structure record, chain, residue, atom name and element while preserving connectivity. Each constraint had to retain its required atoms and map to valid indices. We rejected ambiguous assignments, fallback to record zero and repeated remapping. Supplementary Table 3 gives the structure- and affinity-stage settings. The matched baseline and D2 calculations used the same released Boltz-2 structure and affinity weights (`boltz2_conf.ckpt` and `boltz2_aff.ckpt`, respectively). The model distribution lists these files at the Boltz model gateway and in the `boltz-community/boltz-2` repository.

**Supplementary Table 3.** Boltz-2 settings for structure prediction and D2 affinity inference on ROR1.

| Parameter | Recorded setting |
| --- | --- |
| Base model | Boltz-2; software version 2.2.1 |
| Structure recycling | 3 |
| Affinity recycling | 5 |
| Structure sampling | 200 steps; 1 exported sample |
| Affinity sampling | 200 steps; 5 internal samples |
| Affinity maximum parallel samples | 1 |
| Step scale | 1.5 |
| Prediction seeds | 17, 29, 43 |
| Molecular-weight correction | Enabled |
| Structure potentials | Enabled |
| Affinity physical guidance | Enabled |
| Affinity FK/contact guidance | Both disabled |
| MSA | Explicit frozen raw MSA |
| Maximum MSA sequences | 8,192 |

Structure-stage potentials and affinity-stage guidance act on different coordinates. We checked the exported structure and the selected internal affinity sample separately, then compared the selected coordinates with the actual inputs to both affinity heads. We retained the native selection rule, maximum interface predicted TM-score (iPTM), without reselection by stereochemistry or predicted $IC_{50}$.

Each inference run regenerated ligand and complex features from its own inputs. In the traced PV-ENT-008 example, only constraint indices changed after remapping; hashes of all non-index features were unchanged.

Supplementary Fig. 1 follows four ligand atoms from the registered PV-ENT-008 structure through the full and cropped inputs for seed 17. We checked both the source-defined Z configuration of N42=N43 and a separate E-configured bond.

Sample 2 (zero-based) had the highest iPTM. Its coordinates matched both affinity-head inputs and passed the stereochemical and gross-geometry checks.

In the initial D2 pilot, all 12 selected samples and all 60 internal samples preserved the source-defined stereochemistry without retries. In an earlier observational series using Protocol B, none of the 12 selected samples passed: ten failed and two were unresolved. Selected- and head-input coordinates matched in all 12. Numerical drift in these earlier runs and their sequential design preclude a matched comparison.

The subsequent matched ablation used nine compound–seed pairs per arm (Section 12). Its D2 arm used the settings in Supplementary Table 3, with both arms run through the same implementation. The comparison tested guidance and remapping together. Neither prediction seeds nor internal samples are biological replicates.

**Supplementary Table 4:** Coverage and qualification of the ROR1 prediction matrix. Quality tiers describe individual molecule–construct–seed predictions.

| Metric | Count | Definition |
| --- | ---: | --- |
| Registered molecules | 24 | 18 candidates + 6 references |
| Protein constructs | 12 | Domain and window inputs |
| Seeds per input | 3 | 17, 29, 43 |
| Numerical prediction slots | 864 | $24 \times 12 \times 3$ |
| Tier1 slots | 848 | Accepted under recorded QC scope |
| Tier2 slots | 16 | Conditional structural evidence |
| Molecule–construct groups | 288 | $24 \times 12$ |
| All-Tier1 groups | 278 | Three Tier1 seeds |
| Groups containing Tier2 | 10 | At least one Tier2 seed |

The on-target matrix contains 864 distinct molecule–construct–seed combinations (Supplementary Table 4). Both batches used D2: the original batch supplied 819 accepted predictions, and the subsequent batch supplied 45 for previously failed or withheld combinations. Each combination was counted once. Of the 54 full-pseudokinase predictions used to screen the 18 parents, 50 came from the original batch and four from the subsequent batch; 51 were Tier1 and three were conditional (Tier2). The original predictions retained their original QC classifications and were not retrospectively assessed against later motif-specific checks.

Tier1 denotes acceptance under the checks applied to a result. The 16 Tier2 entries retain numerical predictions but have local geometry concerns or unresolved stereochemistry. Confirmed stereochemical inversion, an identity or remapping error, or an unreliable record of affinity-head inputs precluded conditional acceptance. Neither tier resolves unspecified source stereochemistry or tests binding energy. Supplementary Data distinguish these per-prediction classifications from molecule-level evidence. Off-target, derivative and local-perturbation predictions were analyzed separately.

**A** **Identity-bound atom mapping**

PV-ENT-008 · Source-defined Z

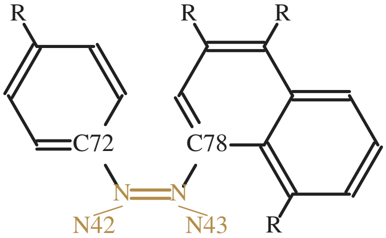


Local excerpt; R = omitted periphery

**Same atoms · Different indices**

| Atom | Authority | Full input | Affinity |
| --- | --- | --- | --- |
| C72 | 11 | 2234 | 1557 |
| N42 | 12 | 2235 | 1558 |
| N43 | 13 | 2236 | 1559 |
| C78 | 14 | 2237 | 1560 |

274-aa input → 193-residue affinity crop

**B** **Selected-affinity trace**

Internal samples (zero-based) / iPTM

| 0 | 1 | **2** | 3 | 4 |
| --- | --- | --- | --- | --- |
| 0.656461 | 0.730200 | 0.732018 | 0.688934 | 0.710600 |

**Selected sample 2 · Maximum iPTM**

**Independent checks**

| | |
| --- | --- |
| Stereochemistry | **PASS** |
| Gross geometry | **PASS** |
| Head 1 / Head 2 input match | **PASS** |

**Trace verified: selected coordinates match both affinity-head inputs.**

**Supplementary Fig. 1: Atom correspondence between the input structure and affinity prediction for PV-ENT-008.** **A**, four atoms retain their identities as their indices change between the registered structure, the full input and the cropped complex (seed 17; zero-based indices). **B**, internal sample 2 had the highest iPTM among five samples. Its 1,608-atom coordinate array matched the inputs to both affinity heads and passed the stereochemical and gross-geometry checks.

### 3 Cohort definition, predicted potency and candidate retention

DrugCLIP website retrieval yielded 244 records across six batches[3]. Of these, 32 met the AutoDock Vina criterion of a score below $-6$ kcal/mol[4]. Reconciliation of the retrieved identifiers and SMILES against the chemical identity registry resolved these 32 records to 18 distinct candidates. The separate ChEMBL-derived source inventory contained 6,084,758 SMILES–target-name records.

We converted Boltz-2 affinity outputs to predicted $IC_{50}$ (nM) as $1000 \times 10^a$, where $a$ is the model output (`affinity_pred_value`) in $\log_{10}$ micromolar units[2]. This estimate is conditional on binding. We used the median for PSEUDOKINASE-FULL across seeds 17, 29 and 43, with no substitution of window minima or zeros for missing values.

**Supplementary Table 5:** Four criteria required for retaining ROR1 parent candidates and two descriptive annotations.

| Component | Criterion | Role |
| --- | --- | --- |
| Evidence qualification | Gate0 PASS or explicitly CONDITIONAL | Required |
| Predicted potency | Three-seed median predicted $IC_{50} < 100$ nM | Required |
| Residue similarity | Best-reference $J_{\text{RES}} \geq 0.50$ | Required |
| Shared reference anchors | At least 6 of 7 | Required |
| Interaction-type similarity | $J_{\text{INT}}$ | Annotation |
| Developability | Descriptors and structural alerts | Annotation |

Candidate retention required all four conditions in Supplementary Table 5. Best-reference $J_{\text{RES}}$ is the larger of the values for 19h and 24d. Residue similarity and anchor retention draw on the same two-of-three-seed contact consensus (Section 4).

The initial quality filter (Gate0) considers integrity and conditional evidence across constructs. It differs from the quality classification of an individual prediction and from molecule-level structural annotations (Supplementary Data). All 18 candidates remained in the review with either PASS or explicitly CONDITIONAL status. For the primary rule ablation we excluded conditional candidates 015 and 016 from every arm, leaving 16 eligible candidates (Section 13).

We reviewed the contact criteria on the observed cohort and subsequently applied a supervisor-defined ceiling of 100 nM without changing the contact requirements. The earlier, stricter benchmark of 26.70 nM (exact value: 26.6970360623 nM) was computed from the reference cohort, not taken from the literature. We used it in sensitivity analysis (Section 6).

These criteria retained four parents, PV-ENT-004, -008, -012 and -013 (Current4), without ranking them. Interaction-type similarity ($J_{\text{INT}}$) and developability were descriptive and did not introduce further exclusions.

**Supplementary Table 6:** Predicted potency, reference-contact similarity and anchor retention in all 18 ROR1 candidates.

| Candidate | Predicted $IC_{50}$ (nM) | Best $J_{\mathrm{RES}}$ | Anchors (/7) | Current4 |
|---|---:|---:|---:|:---:|
| PV-ENT-001 | 0.01665 | 0.3571 | 4 | No |
| PV-ENT-002 | 3.077 | 0.2667 | 2 | No |
| PV-ENT-003 | 15.81 | 0.2000 | 2 | No |
| **PV-ENT-004** | 33.38 | 0.5714 | 6 | Yes |
| PV-ENT-005 | 4.274 | 0.3529 | 5 | No |
| PV-ENT-006 | 17.60 | 0.2353 | 2 | No |
| PV-ENT-007 | 61.06 | 0.2500 | 3 | No |
| **PV-ENT-008** | 0.9628 | 0.5625 | 7 | Yes |
| PV-ENT-009 | 1.313 | 0.2353 | 2 | No |
| PV-ENT-010 | 43.82 | 0.3889 | 6 | No |
| PV-ENT-011 | 5.980 | 0.3333 | 3 | No |
| **PV-ENT-012** | 1.487 | 0.5000 | 6 | Yes |
| **PV-ENT-013** | 1.447 | 0.5556 | 7 | Yes |
| PV-ENT-014 | 27.06 | 0.3333 | 4 | No |
| PV-ENT-015 | 337.2 | 0.2941 | 5 | No |
| PV-ENT-016 | 2.664 | 0.3333 | 3 | No |
| PV-ENT-017 | 3.519 | 0.2500 | 2 | No |
| PV-ENT-018 | 0.6155 | 0.2000 | 2 | No |

Predicted $IC_{50}$ values are three-seed medians for the PSEUDOKINASE-FULL construct. Best $J_{\mathrm{RES}}$ is the higher residue-set Jaccard similarity against the predicted 19h or 24d reference contacts. Anchors indicate the number of retained contacts among seven shared reference residues.

Current4 membership follows the reviewed criteria in Supplementary Table 5. Candidates 015 and 016 retain conditional computational evidence. Source-defined stereochemical limitations are documented separately. Full contact-gate and molecule-level structure-evidence classifications remain in the accompanying Supplementary Data.

PV-ENT-004 and PV-ENT-012 each lay on at least one contact threshold; PV-ENT-008 and PV-ENT-013 exceeded both. These distinctions would not be apparent from their predicted $IC_{50}$ values alone.

### 4 Reference-contact comparisons

We used PLIP 3.0.0 to identify interactions in complexes reconstructed from the coordinates supplied to the affinity heads[5]. Registered ligand connectivity and structure-stage atom and residue identifiers provided the mapping, not alternative poses. We restored canonical ROR1 residue numbering. A residue or residue–interaction pair entered the consensus if detected in at least two of seeds 17, 29 and 43. A residue outside a crop was not scored as an observed absence.

For non-empty sets $A, B$, Jaccard similarity is $J(A, B) = |A \cap B|/|A \cup B|$. We compared sets of residues ($J_{\mathrm{RES}}$) and sets of residue–interaction-type pairs ($J_{\mathrm{INT}}$) separately. The 19h and 24d reference predictions shared seven of 14 residues and nine of 17 residue–interaction pairs in their respective unions. The seven shared residues defined the anchors: LYS506, GLU523, LEU526, PHE552, ILE555, ASP633 and LEU634.

**Supplementary Table 7:** Residue and interaction-type similarity of the four retained parents to 19h and 24d.

| Candidate | $J_{\mathrm{RES}}$ | | $J_{\mathrm{INT}}$ | |
|---|---|---|---|---|
| | 19h | 24d | 19h | 24d |
| PV-ENT-004 | 0.5333 | 0.5714 | 0.5294 | 0.5294 |
| PV-ENT-008 | 0.5294 | 0.5625 | 0.3810 | 0.3810 |
| PV-ENT-012 | 0.5000 | 0.3529 | 0.4500 | 0.3182 |
| PV-ENT-013 | 0.3810 | 0.5556 | 0.2800 | 0.4545 |

Residue-set similarity ($J_{\mathrm{RES}}$) and residue–interaction-type similarity ($J_{\mathrm{INT}}$) are compared separately against the predicted contacts of 19h and 24d. All values use the frozen two-of-three-seed contact consensus.

$J_{\mathrm{RES}}$ contributes to the reviewed candidate-retention criteria, whereas $J_{\mathrm{INT}}$ is retained as a descriptive annotation.

PV-ENT-004 and PV-ENT-008 met the residue-similarity threshold against both references (Supplementary Table 7). PV-ENT-012 met it only against 19h, whereas PV-ENT-013 met it only against 24d.

Interaction types distinguished the same two compounds: PV-ENT-012 more closely resembled 19h and PV-ENT-013 more closely resembled 24d. These comparisons measure agreement in contact patterns rather than relative affinity.

The residue–interaction matrix shows which contacts contributed to these differences (Supplementary Fig. 2). ILE555 did not reach anchor consensus for PV-ENT-004, nor did ASP633 for PV-ENT-012. At PHE611, PV-ENT-012 shared a hydrophobic contact with 19h but also showed pi-stacking. PV-ENT-013 showed additional PHE552 pi-stacking and GLY558 hydrogen-bond consensus.

Alignment to 24d gave a global RMSD of 1.287 Å for PV-ENT-008 across 180 matched C$\alpha$ atoms, versus approximately 4.00 Å for PV-ENT-004. Because ligands moved with their proteins, the poorer alignment limits interpretation of the PV-ENT-004 overlay. We therefore report contacts in each complex's native coordinates separately from protein-aligned views (Section 7; Supplementary Figs. 6 and 7).

The stored contact sets permitted checks of all 36 candidate–reference comparisons. Incomplete coverage of the underlying raw contact unions prevented full independent regeneration for 20 comparisons (Section 8).

#### Reference-specific consensus interaction matrix

Current4 versus 19h and 24d · Two-of-three-seed consensus

| | versus 19h | | | | versus 24d | | | |
|---|---|---|---|---|---|---|---|---|
| **Residue \| type** | **004** | **008** | **012** | **013** | **004** | **008** | **012** | **013** |
| **Reference anchors** | | | | | | | | |
| LYS506 \| HB | – | A | A | A | – | A | A | A |
| LYS506 \| HP | S | L | S | L | S | L | S | L |
| GLU523 \| HB | L | S | S | S | L | S | S | S |
| GLU523 \| HP | S | L | S | L | S | L | S | L |
| LEU526 \| HP | S | S | S | S | S | S | S | S |
| PHE552 \| PI | – | – | – | A | L | L | L | S |
| PHE552 \| HP | S | S | S | L | S | S | S | L |
| ILE555 \| HB | L | S | S | S | L | S | S | S |
| ASP633 \| HB | S | S | L | S | S | S | L | S |
| ASP633 \| HP | S | L | L | S | S | L | L | S |
| LEU634 \| HP | S | S | S | S | S | S | S | S |
| **Other contacts** | | | | | | | | |
| LEU479 \| HP | S | S | L | S | A | A | – | A |
| ALA483 \| HB | – | A | A | – | – | A | A | – |
| PHE484 \| HB | – | A | A | – | – | A | A | – |
| PHE484 \| HP | – | A | – | – | – | A | – | – |
| ILE487 \| HP | S | L | S | L | A | – | A | – |
| ALA504 \| HP | A | A | – | A | S | S | L | S |
| LEU530 \| HP | – | – | A | A | – | – | A | A |
| ILE535 \| HP | – | – | – | A | – | – | – | A |
| VAL536 \| HP | A | A | – | A | A | A | – | A |
| TYR554 \| HP | – | – | A | – | – | – | A | – |
| GLY558 \| HB | – | – | – | A | – | – | – | A |
| LEU606 \| HP | – | – | A | A | – | – | A | A |
| PHE611 \| PI | – | – | A | – | – | – | A | – |
| PHE611 \| HP | L | S | S | L | – | A | A | – |
| VAL612 \| HB | L | L | L | L | – | – | – | – |
| LEU622 \| HP | A | A | – | A | A | A | – | A |
| ILE631 \| HP | – | – | – | A | – | – | – | A |
| LEU636 \| HP | – | A | – | A | L | S | L | S |
| ILE640 \| HP | A | – | – | A | S | L | L | S |

S Shared
L Reference-only
A Candidate-only
– Neither

HP, hydrophobic; HB, hydrogen bond; PI, pi-stacking.

**Supplementary Fig. 2: Reference-specific residue and interaction consensus for Current4.** Each column compares a candidate with 19h or 24d using contacts detected by PLIP in at least two of three seeds. Rows show the union of residue–interaction pairs across all six compounds, with the seven reference-anchor residues first. S, shared; L, reference only; A, candidate only; –, neither consensus set. Absence from consensus does not exclude a contact in an individual prediction.

### 5 Physicochemical descriptors and structural alerts

At the screening stage we calculated physicochemical descriptors in RDKit 2026.03.4[6]. We used the quantitative estimate of drug-likeness (QED) as a descriptor of drug-like properties[7]. The synthetic accessibility (SA) score estimates structural complexity; it does not specify a synthetic route, yield or cost[8].

Lipinski annotations used molecular weight, logP and hydrogen-bond donor and acceptor counts[9]. We applied the Veber criteria using the strict rotatable-bond definition and the topological polar surface area (TPSA) branch[10]. The TPSA calculation excluded sulfur and phosphorus contributions. PAINS and Brenk catalog matches can overlap and indicate features to examine, not observed assay interference or toxicity[11,12]. hERG and drug-induced liver injury (DILI) were not assessed at this stage.

**Supplementary Table 8:** Screening-stage physicochemical descriptors and alerts for the four retained parents and references 19h and 24d.

**Physicochemical descriptors**

| Molecule | MW (Da) | cLogP | TPSA ($Å^2$) | QED | SA |
| --- | ---: | ---: | ---: | ---: | ---: |
| 004 | 848.855 | 4.99 | 259.72 | 0.127 | 4.51 |
| 008 | 959.682 | 9.54 | 248.74 | 0.040 | 3.95 |
| 012 | 887.958 | 3.85 | 227.01 | 0.076 | 4.01 |
| 013 | 974.904 | 4.05 | 338.18 | 0.092 | 5.17 |
| 19h | 541.611 | 6.06 | 94.06 | 0.198 | 2.98 |
| 24d | 596.691 | 7.55 | 103.19 | 0.178 | 2.79 |

**Rule-based structural alerts**

| Molecule | Lipinski violations | PAINS matches | Brenk matches |
| --- | ---: | ---: | ---: |
| 004 | 2 | 1 | 2 |
| 008 | 3 | 1 | 3 |
| 012 | 2 | 0 | 3 |
| 013 | 3 | 0 | 2 |
| 19h | 2 | 0 | 2 |
| 24d | 2 | 0 | 0 |

The table compares four retained candidates with the reference compounds 19h and 24d using frozen screening-stage descriptors.

All four retained candidates were heavier and had larger polar surface areas and lower QED values than 19h and 24d (Supplementary Table 8). PV-ENT-008 stood out for its high calculated lipophilicity; PV-ENT-013 had the largest TPSA among Current4.

These features motivated the subsequent structural edits. They did not serve as additional exclusions from Current4.

Supplementary Table 13 gives the uniformly calculated descriptors for the parent–derivative comparisons. Section 15 describes the later ADMET-AI analysis. Supplementary Fig. 17 displays selected endpoints; Supplementary Data contain all 41 endpoints and their numerical validity flags.

Supplementary Fig. 3 compares the original 18 candidates with six references. The four retained candidates are members of the 18, not an independent comparison group. Neither the exploratory principal component analysis nor the natural-product comparisons contributed to the retention criteria.

#### 5.1 Chemical identity and requirements for experimental testing

The structures and full InChIKeys identify the four computational parents but do not authenticate a physical sample. PV-ENT-004 and PV-ENT-013 each have two source-unspecified tetrahedral elements. No equivalent unresolved elements were recorded for PV-ENT-008 or PV-ENT-012, and the PV-ENT-008 structure retains its defined double-bond stereochemistry.

Six compounds were nominated for subsequent experimental evaluation: parents 008 and 012, and derivatives 008-k2p1, 008-k2p2, 008-k5p2 and 012-k2p1 (Figure 6). Before testing, each batch requires confirmation of availability, identity and purity, followed by measured solubility, workable assay concentrations and assay compatibility.

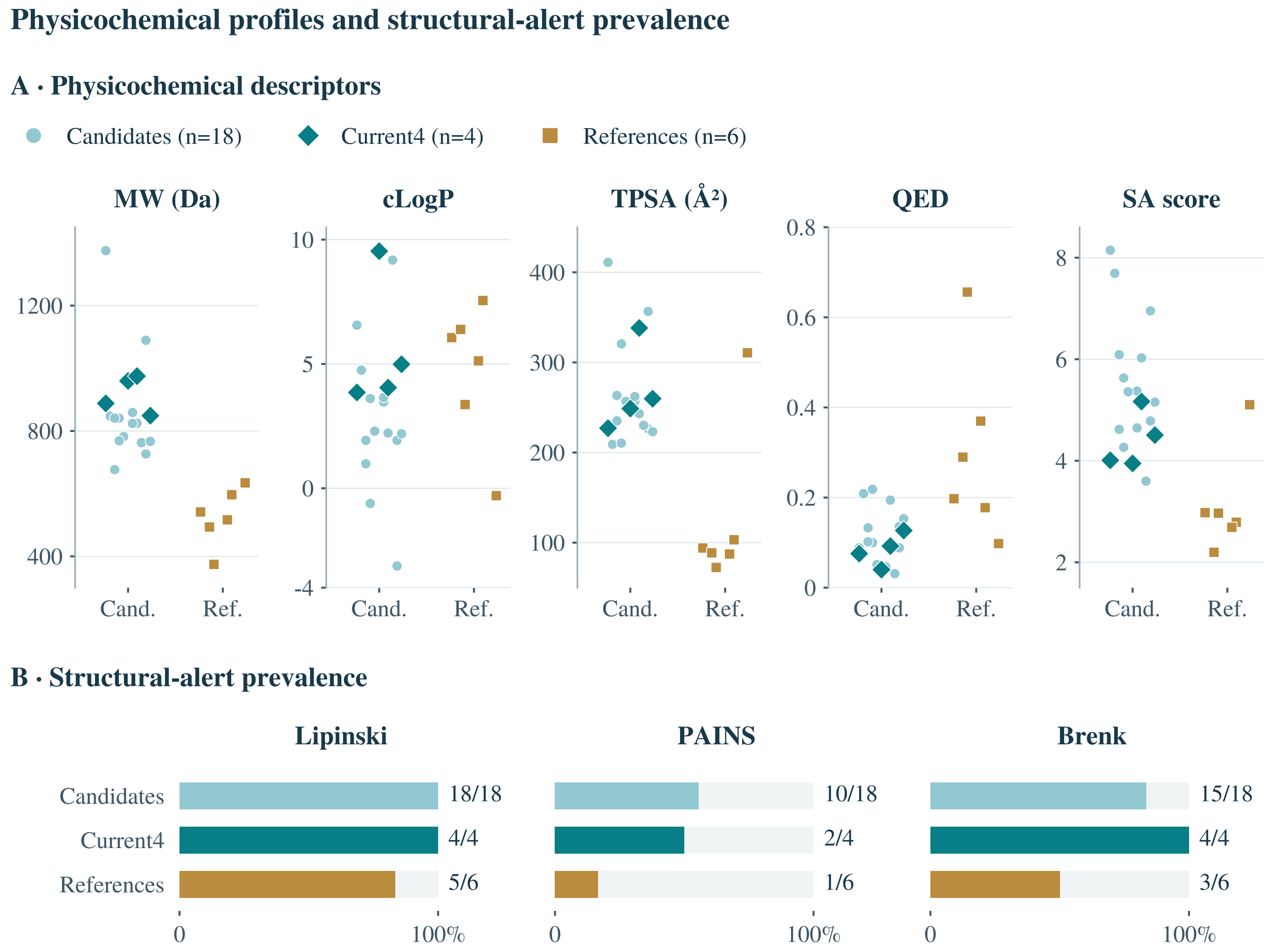



**Supplementary Fig. 3: Physicochemical profiles and structural alerts in the screening cohort.** **A**, molecular weight, cLogP, TPSA, QED and SA scores for 18 candidates and six reference compounds. Highlighted points identify Current4 within the candidate cohort. **B**, proportions with at least one Lipinski violation, PAINS match or Brenk alert; labels give molecule counts. The alerts identify structural features, not measured assay interference or toxicity.

### 6 Sensitivity of candidate retention to the choice of criteria

We varied the potency, contact and reference criteria to identify the comparisons most sensitive to the original choices. We specified the scenarios after reviewing the cohort and original rule but before evaluating the alternatives. The exercise was retrospective and unblinded.

The original rule required Gate0 PASS or CONDITIONAL status, a median predicted $\text{IC}_{50} < 100$ nM, best-reference $J_{\text{RES}} \geq 0.50$ and at least six of seven shared anchors. Single-reference scenarios used only the $J_{\text{RES}}$ for 19h or for 24d, keeping the same seven anchors. $J_{\text{INT}}$ was descriptive throughout. Potency-only scenarios used the 100-nM ceiling or the four lowest medians. We crossed five $J_{\text{RES}}$ cutoffs (0.40, 0.45, 0.50, 0.55 and 0.60) with three anchor minima (5, 6 and 7) and two strict upper bounds on predicted $\text{IC}_{50}$ (100 and 26.70 nM). We retained all 30 scenarios, including empty sets. To measure membership overlap with Current4, we used $J_{\text{set}} = |R \cap C|/|R \cup C|$, where $R$ is the alternative set and $C$ is Current4.

Potency alone and the full rule selected different candidates (Supplementary Table 9). Seventeen candidates, including conditional 016, had median predicted $\text{IC}_{50}$ below 100 nM. Only 008 appeared in both the potency-only Top4 (001/008/009/018) and Current4 (004/008/012/013), giving $J_{\text{set}} = 1/7$. With the same anchor criterion, 19h alone retained 004/008/012, whereas 24d alone retained 004/008/013. Developability annotations did not change membership (Supplementary Table 5).

**Supplementary Table 9:** Representative retention scenarios and overlap with Current4.

| Comparison | Retained set | $n$ | $J_{\text{set}}$ |
| --- | --- | ---: | ---: |
| Potency $< 100$ nM | All except 015 | 17 | 0.235 |
| Potency-only Top4 | 001/008/009/018 | 4 | 0.143 |
| Original contact + potency | 004/008/012/013 | 4 | 1.000 |
| 19h-only contact | 004/008/012 | 3 | 0.750 |
| 24d-only contact | 004/008/013 | 3 | 0.750 |
| Strict potency + contact | 008/012/013 | 3 | 0.750 |

$J_{\text{set}}$ measures overlap with Current4, not residue-contact similarity ($J_{\text{RES}}$). Candidates appear in identifier order. All contact scenarios use the same seven shared anchors. The stricter potency ceiling is 26.70 nM.

Of the 30 threshold combinations, six retained four candidates, eight retained three, ten retained two and six retained none. The original four persisted under six combinations: a 100-nM ceiling, a $J_{\text{RES}}$ cutoff of 0.40–0.50 and a minimum of five or six anchors. Retention frequencies were 8/30 for 004, 24/30 for 008, 12/30 for 012 and 24/30 for 013. No candidate met a $J_{\text{RES}}$ cutoff of 0.60. With other original criteria fixed, raising the cutoff to 0.55 excluded 012, requiring all seven anchors retained only 008/013, and the stricter potency ceiling excluded 004. These frequencies count rule combinations, not probabilities of experimental success.

No candidate outside Current4 entered this grid, whose lowest $J_{\text{RES}}$ cutoff was 0.40. PV-ENT-010 had the highest best-reference $J_{\text{RES}}$ outside Current4 (0.3889) and entered at a lower threshold (Supplementary Fig. 5). Substituting each of the three seed-specific potency estimates for the median preserved Current4 when the contact consensus was held fixed. Restricting the analysis to Tier1 evidence excluded conditional contacts or any Tier2 pseudokinase-full seed without shortening the three-seed median. Excluding conditional 015 and 016 also preserved the set. Supplementary Data give memberships, conditional classifications and code. We did not resample seed-level contacts, which would require complete raw contact coverage.

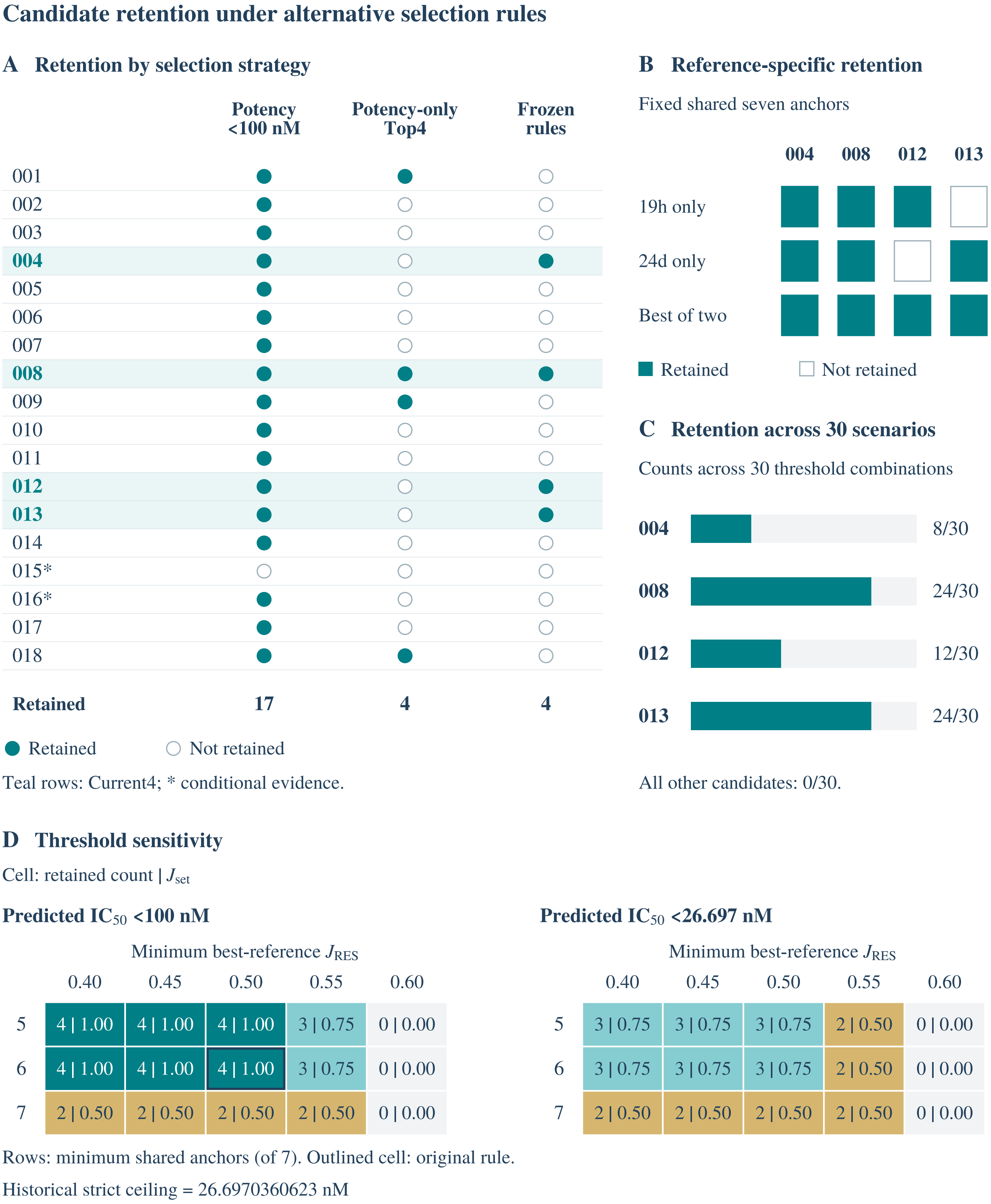



**Supplementary Fig. 4: Effects of alternative references and thresholds on candidate retention.** **A**, membership among all 18 candidates under the 100-nM ceiling, potency-only Top4 and contact-guided rules. Candidates 015 and 016 have conditional evidence; developability descriptors were not selection criteria. **B**, retention using 19h, 24d or the better-matching reference with the same seven anchors. **C**, number of the 30 retrospective threshold combinations retaining each Current4 member. **D**, retained-set size and overlap with Current4 ($J_{\text{set}}$) for five residue-similarity cutoffs, three anchor minima and two potency ceilings. The outline marks the original rule. $J_{\text{set}}$ compares candidate lists; $J_{\text{RES}}$ compares residues.

#### 6.1 Relaxed residue-contact sensitivity analysis

To test whether the original grid excluded a near-threshold candidate, we examined four additional best-reference $J_{\text{RES}}$ cutoffs: 0.25, 0.30, 0.35 and 0.40. We retained the original Gate0 qualification, 100-nM potency ceiling and six-of-seven anchor requirement. These were retrospective comparisons.

PV-ENT-010 joined Current4 at cutoffs of 0.25–0.35 (Supplementary Fig. 5). It retained six anchors and had a median predicted $\text{IC}_{50}$ of 43.82 nM, but its best-reference $J_{\text{RES}}$ was 0.3889. The five-member set (004, 008, 010, 012 and 013) therefore had $J_{\text{set}} = 0.80$. Cutoffs of 0.40 and 0.50 retained only Current4 ($J_{\text{set}} = 1.00$).

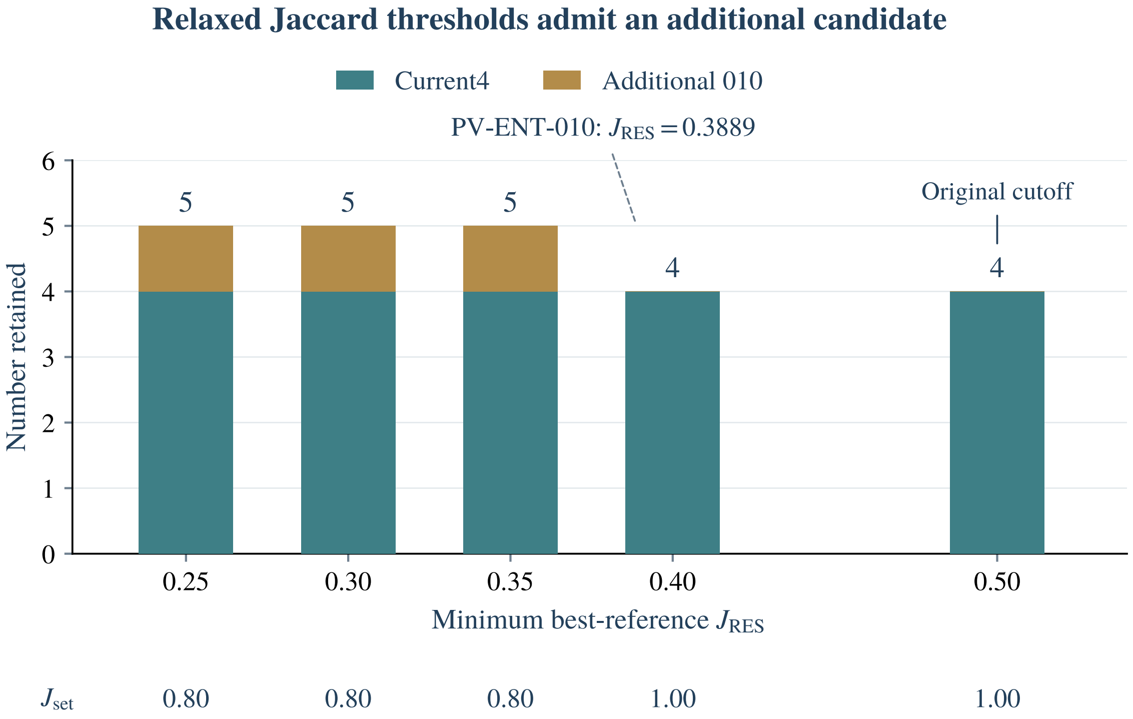


**Supplementary Fig. 5: PV-ENT-010 enters the retained set when the residue-similarity threshold is relaxed to 0.35.** Bars distinguish the four Current4 parents from the additional candidate. We varied best-reference $J_{\text{RES}}$ while holding initial quality qualification, median predicted $\text{IC}_{50} < 100$ nM and at least six of seven anchors fixed. All four parents remained at every cutoff; 010 was retained at 0.25–0.35 but not at 0.40 or the original 0.50. $J_{\text{set}}$ denotes overlap between candidate lists.

### 7 Native-complex contacts and protein-aligned display frames

We used two coordinate frames to distinguish contacts within each predicted complex from spatial comparisons across complexes (Figure 4). All six illustrations use the D2 seed-17 selected sample for PSEUDOKINASE-FULL. For 19h, 24d, 004, 008, 012 and 013, the zero-based sample indices were 2, 1, 2, 2, 2 and 4, respectively. The corresponding affinity crops contained 198, 193, 195, 193, 190 and 182 residues from the 274-residue input. Inferred assignments from PLIP did not resolve source-unspecified tetrahedral stereochemistry in 004 or 013.

We aligned proteins by rigid transformation of matched canonical $\text{C}\alpha$ atoms; each ligand moved with its source protein without independent fitting. The 24d frame provides a common reference for location, not a substitute set of interaction atoms. The global RMSD against 24d was 1.287 Å for 008 (180 matched atoms) and 4.002 Å for 004 (178 atoms; residues 473–571, 593–649, 664–682 and 684–686). For 004, fitting a local subset of 27 atoms gave 1.431 Å, whereas its residual under the global transform was 1.690 Å. Neither local value removes the uncertainty of the global 004 display, which uses the global transform.

The native views show two illustrative PLIP atom pairs per compound in its own complex coordinates (Supplementary Fig. 6). For hydrogen bonds, the reported distance is the donor–acceptor heavy-atom separation ($\mathrm{D}\cdots\mathrm{A}$), and the angle is D–H–A at hydrogen. The original PLIP measurements used $0.5 < \mathrm{D}\cdots\mathrm{A} < 4.1$ Å and an angle $> 100^\circ$. We did not recalculate angles after adding hydrogens.

For 008–GLU523, ligand N83 was the donor and protein OE1 the acceptor ($\mathrm{D}\cdots\mathrm{A}$, 3.56 Å; $\mathrm{H}\cdots\mathrm{A}$, 3.01 Å; angle, $116.41^\circ$). For 013–GLY558, protein backbone N was the donor and ligand O42 the acceptor (3.09 Å, 2.63 Å and $108.62^\circ$, respectively). Both geometries meet the detector criteria despite their bent angles. We identified GLY558 N from the atom itself, not an inconsistent side-chain annotation. The 004 examples are the ASP633 hydrogen bond and PHE552 hydrophobic contact, not the unusual GLU523 donor assignment.

Supplementary Fig. 7 pairs each candidate with each reference. R-labelled 24d $\mathrm{C}\alpha$ landmarks indicate spatial positions, not contact atoms. The accompanying tables classify contacts in native complexes as shared, reference only or candidate only using the two-of-three-seed consensus. For 012 versus 24d, both seed-17 examples contact PHE611, but only 012 reaches consensus there, with hydrophobic and pi-stacking interactions (HP+PI).

**19h**

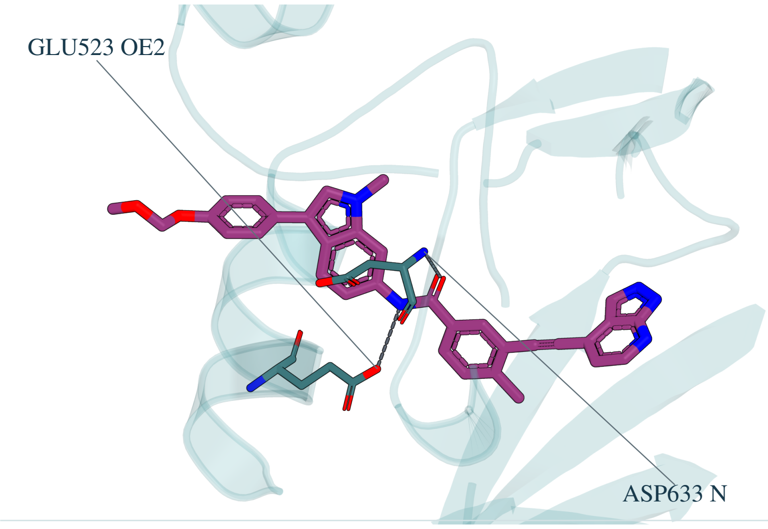


**Native predicted complex**
Seed 17 / sample 2 / attempt 1
Affinity crop: 198 residues

**GLU523 OE2 - ligand N62**
HB | D···A 2.97 Å
side-chain acceptor | 152.9°

**ASP633 N - ligand O28**
HB | D···A 2.79 Å
backbone donor N | 167.3°

**24d**

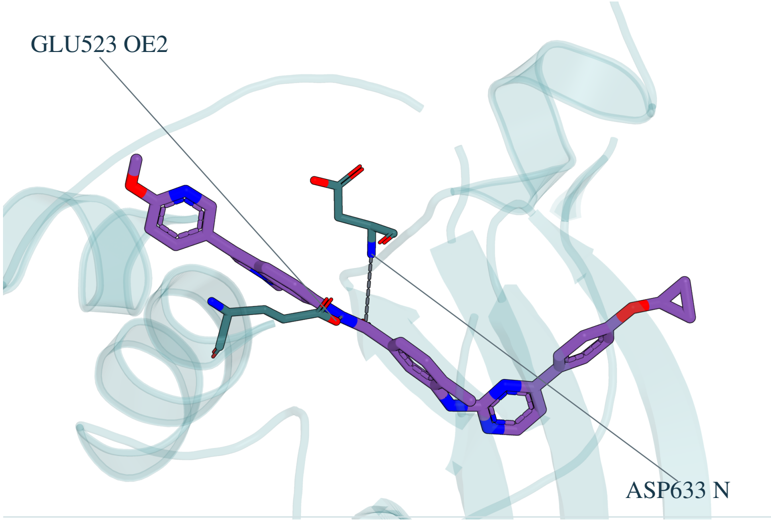


**Native predicted complex**
Seed 17 / sample 1 / attempt 1
Affinity crop: 193 residues

**GLU523 OE2 - ligand N69**
HB | D···A 3.02 Å
side-chain acceptor | 163.8°

**ASP633 N - ligand O33**
HB | D···A 2.96 Å
backbone donor N | 154.7°

**Supplementary Fig. 6: Local contacts in the native coordinates of six predicted complexes.** Each seed-17 selected-affinity crop shows two PLIP atom pairs and its zero-based sample index. HB, hydrogen bond, with donor–acceptor heavy-atom distance and D–H–A angle; HP, hydrophobic atom pair. GLY558 N is a backbone atom. Each view has its own orientation, so distances cannot be measured across panels.

**PV-ENT-004**

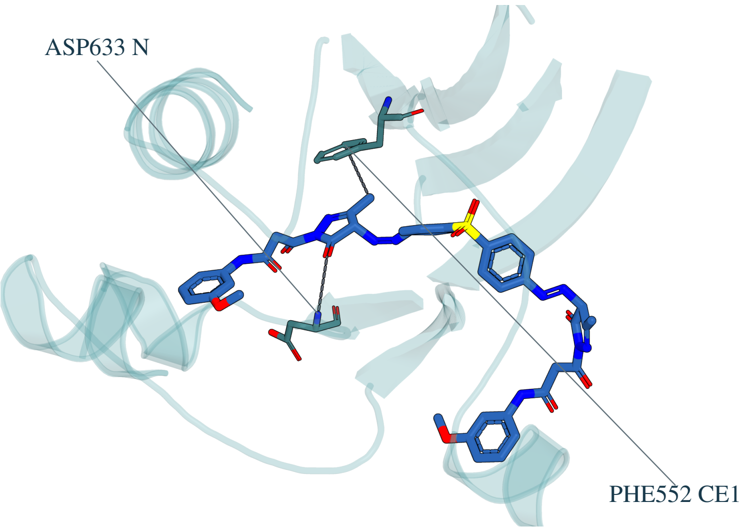


**Native predicted complex**
Seed 17 / sample 2 / attempt 1
Affinity crop: 195 residues

**ASP633 N - ligand O41**
HB | D···A 3.24 Å
backbone donor N | 160.8°

**PHE552 CE1 - ligand C91**
HP | atom distance 3.51 Å
Frozen hydrophobic atom pair

Global alignment limited (see S7).

**PV-ENT-008**

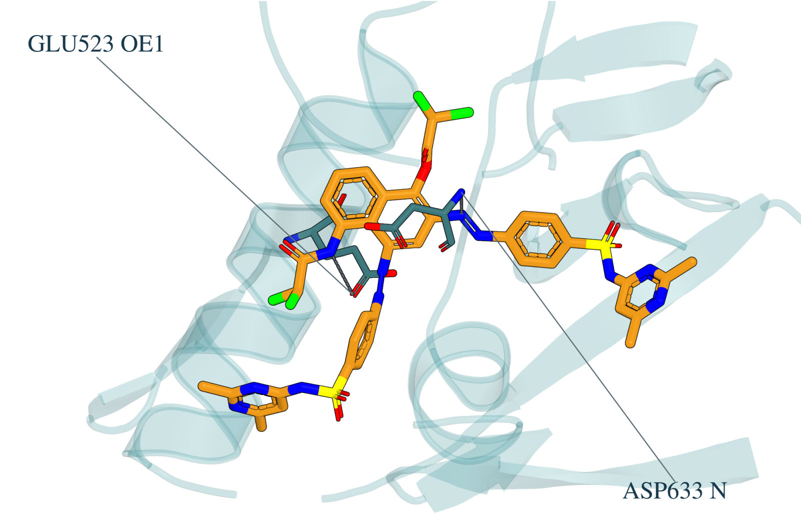


**Native predicted complex**
Seed 17 / sample 2 / attempt 1
Affinity crop: 193 residues

**GLU523 OE1 - ligand N83**
HB | D···A 3.56 Å
side-chain acceptor | 116.4°

**ASP633 N - ligand N45**
HB | D···A 3.59 Å
backbone donor N | 156.4°

Supplementary Fig. 6 (continued).

**PV-ENT-012**

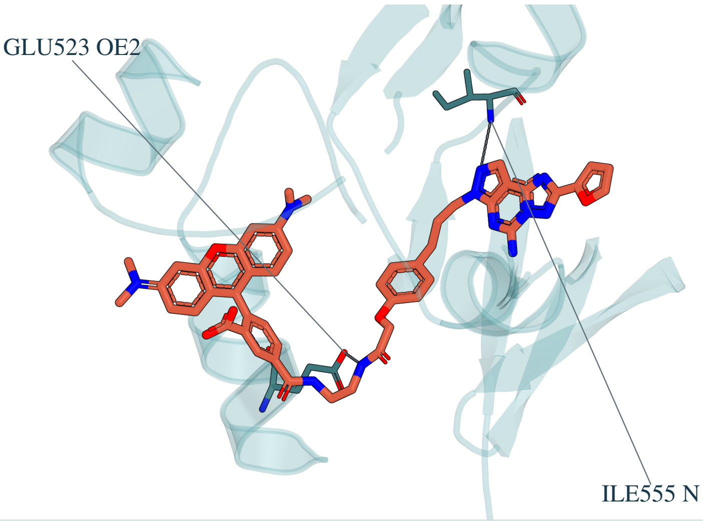


**Native predicted complex**
Seed 17 / sample 2 / attempt 1
Affinity crop: 190 residues

**GLU523 OE2 - ligand N98**
HB | D···A 3.51 Å
side-chain acceptor | 159.2°

**ILE555 N - ligand N52**
HB | D···A 3.23 Å
backbone donor N | 161.0°

**PV-ENT-013**

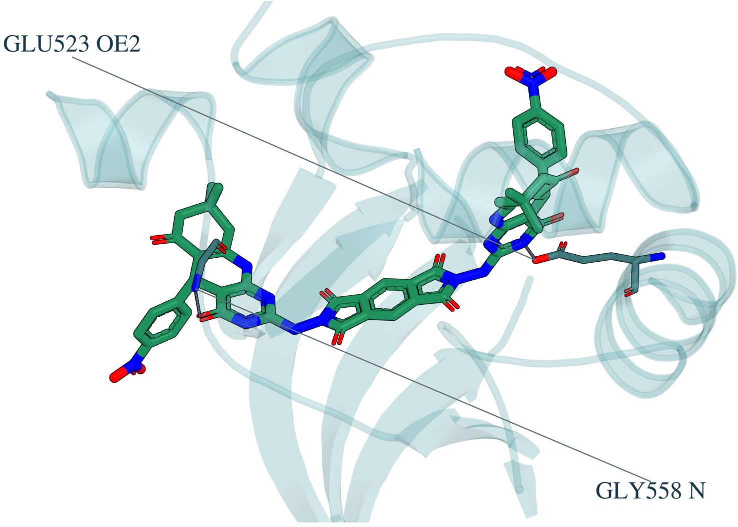


**Native predicted complex**
Seed 17 / sample 4 / attempt 1
Affinity crop: 182 residues

**GLU523 OE2 - ligand N93**
HB | D···A 2.64 Å
side-chain acceptor | 170.4°

**GLY558 N - ligand O42**
HB | D···A 3.09 Å
backbone donor N | 108.6°

Supplementary Fig. 6 (continued).

**19h vs PV-ENT-004**

Protein-aligned display | R: 24d $C\alpha$ landmarks

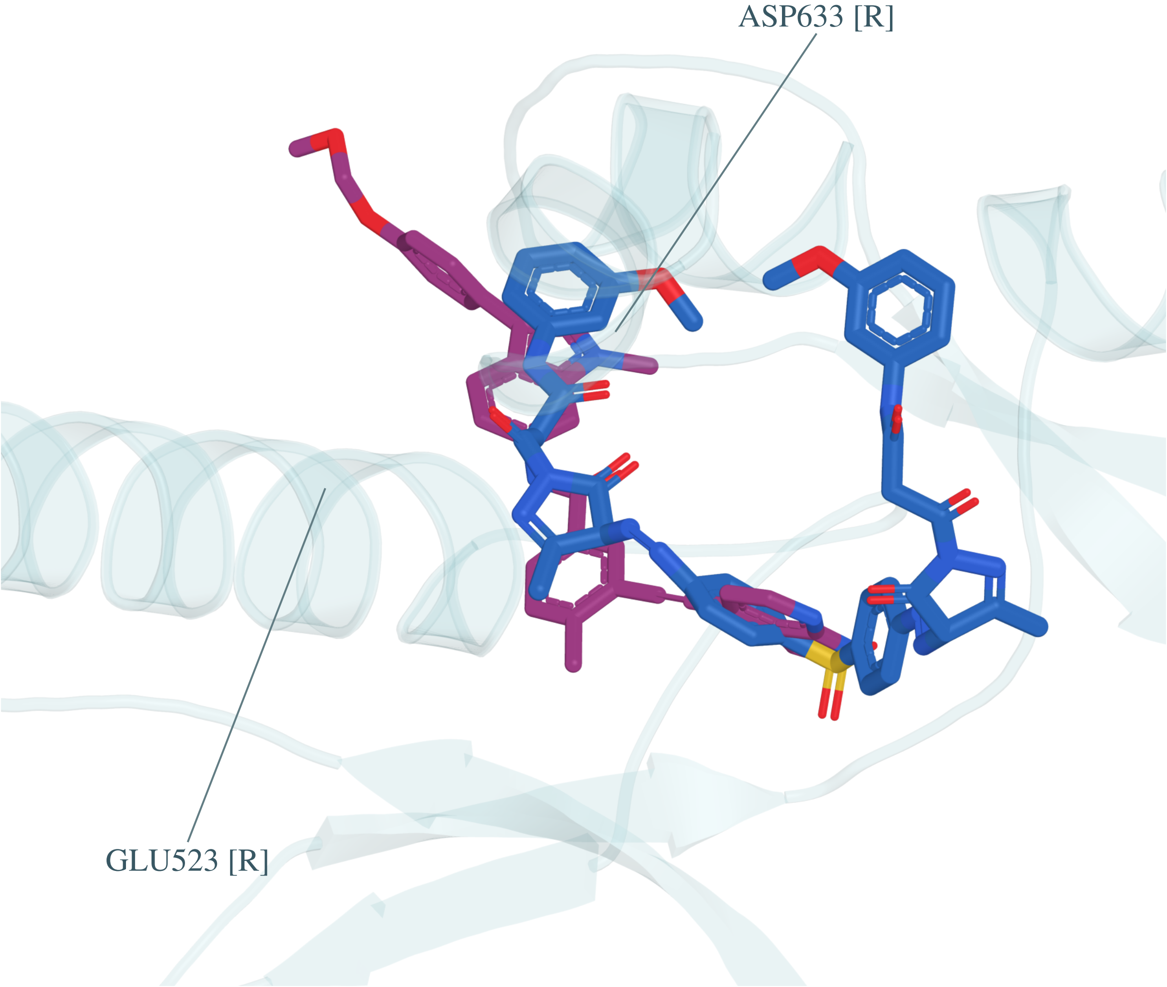


| Consensus (≥2/3) | Native seeds: ref / cand | Seed 17: ref / cand |
| --- | --- | --- |
| GLU523 / S | 3/3 ; 3/3 | Y/Y |
| ASP633 / S | 3/3 ; 3/3 | Y/Y |

**004 global fit to 24d is limited; native contacts remain separate.**

**Supplementary Fig. 7: Spatial relationships to 19h and 24d and contact recurrence in native complexes.** Each ligand follows its protein into the common 24d frame; R-labelled 24d $C\alpha$ landmarks are not contact atoms. Tables give native contact frequencies, consensus classes (S, shared; L, reference only; C, candidate only) and seed-17 presence (Y/N; reference/candidate). The 4.002-Å global fit of 004 to 24d limits both 004 displays; it is not a direct 19h–004 RMSD. For 012 versus 24d, PHE611 is candidate only by consensus despite detection in both seed-17 examples (012: HP+PI). Overlays do not show simultaneous occupancy.

**19h vs PV-ENT-008**

Protein-aligned display | R: 24d Cα landmarks

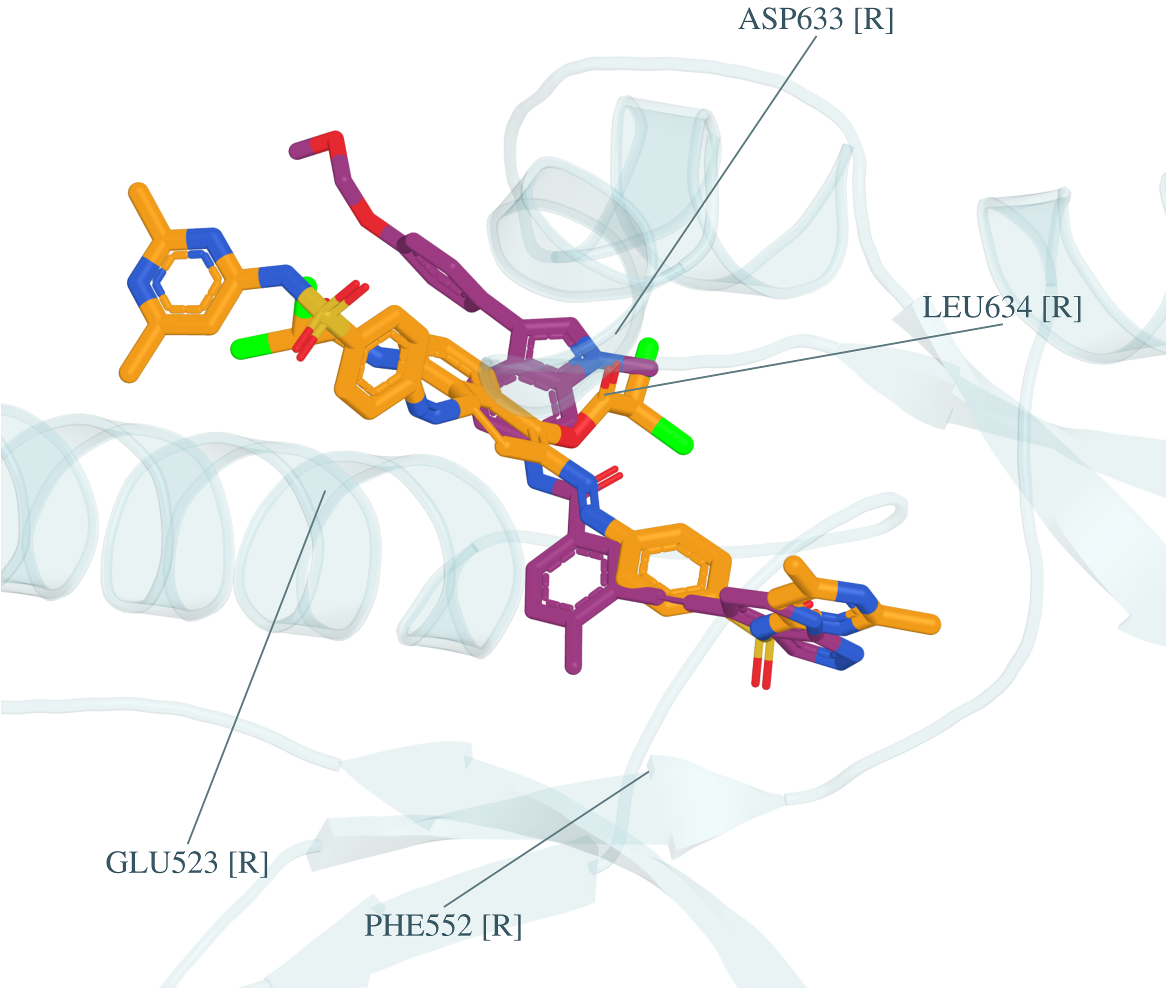


| Consensus (≥2/3) | Native seeds: ref / cand | Seed 17: ref / cand |
| --- | --- | --- |
| GLU523 / S | 3/3 ; 3/3 | Y/Y |
| PHE552 / S | 3/3 ; 3/3 | Y/Y |
| ASP633 / S | 3/3 ; 3/3 | Y/Y |
| LEU634 / S | 3/3 ; 3/3 | Y/Y |

Supplementary Fig. 7 (continued).

**19h vs PV-ENT-012**

Protein-aligned display | R: 24d Cα landmarks

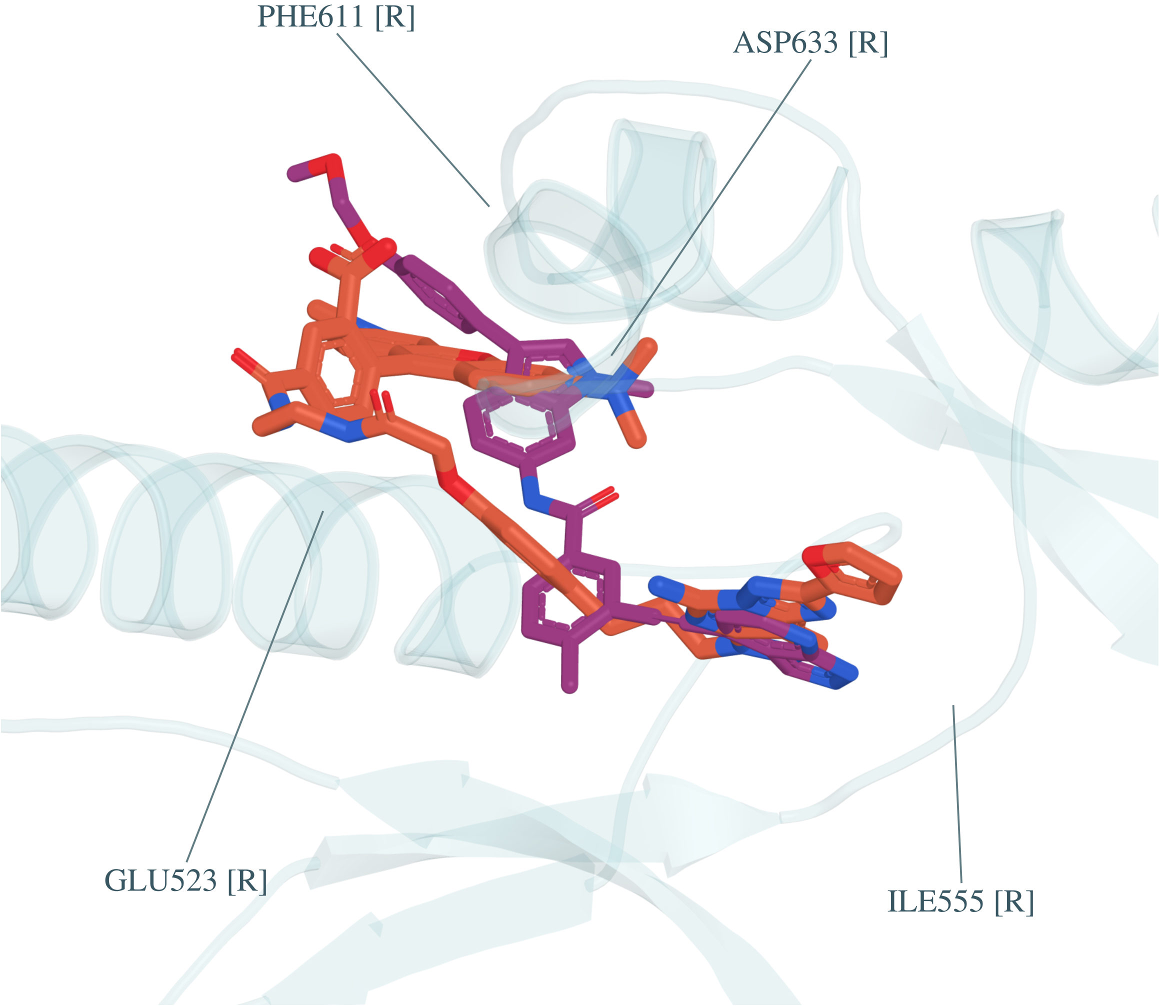


| Consensus (≥2/3) | Native seeds: ref / cand | Seed 17: ref / cand |
| --- | --- | --- |
| GLU523 / S | 3/3 ; 3/3 | Y/Y |
| ILE555 / S | 3/3 ; 3/3 | Y/Y |
| ASP633 / L | 3/3 ; 0/3 | Y/N |
| PHE611 / S | 2/3 ; 3/3 | Y/Y |

Supplementary Fig. 7 (continued).

**19h vs PV-ENT-013**

Protein-aligned display | R: 24d Cα landmarks

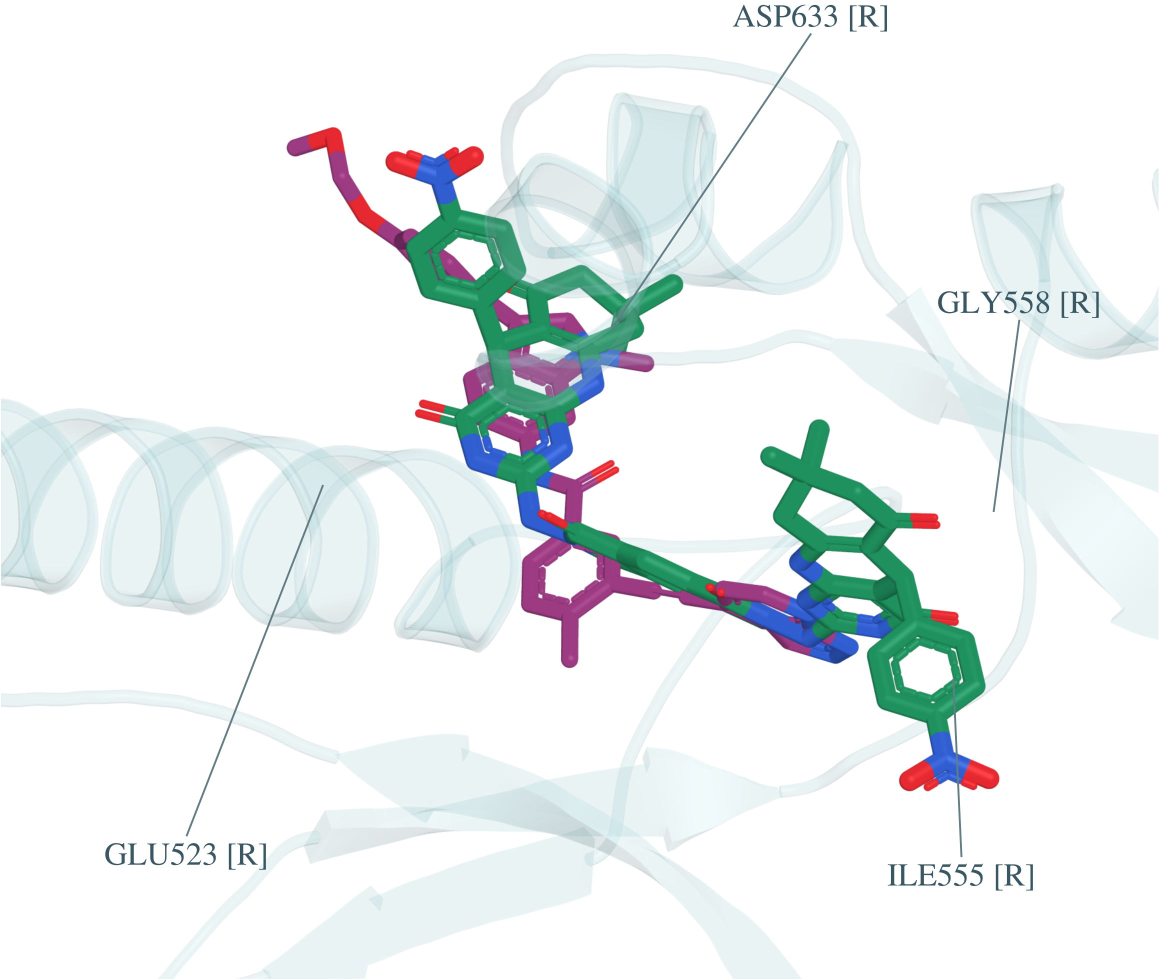


| Consensus (≥2/3) | Native seeds: ref / cand | Seed 17: ref / cand |
| --- | --- | --- |
| GLU523 / S | 3/3 ; 3/3 | Y/Y |
| ILE555 / S | 3/3 ; 3/3 | Y/Y |
| ASP633 / S | 3/3 ; 3/3 | Y/Y |
| GLY558 / C | 0/3 ; 3/3 | N/Y |

Supplementary Fig. 7 (continued).

**24d vs PV-ENT-004**

Protein-aligned display | R: 24d C$\alpha$ landmarks

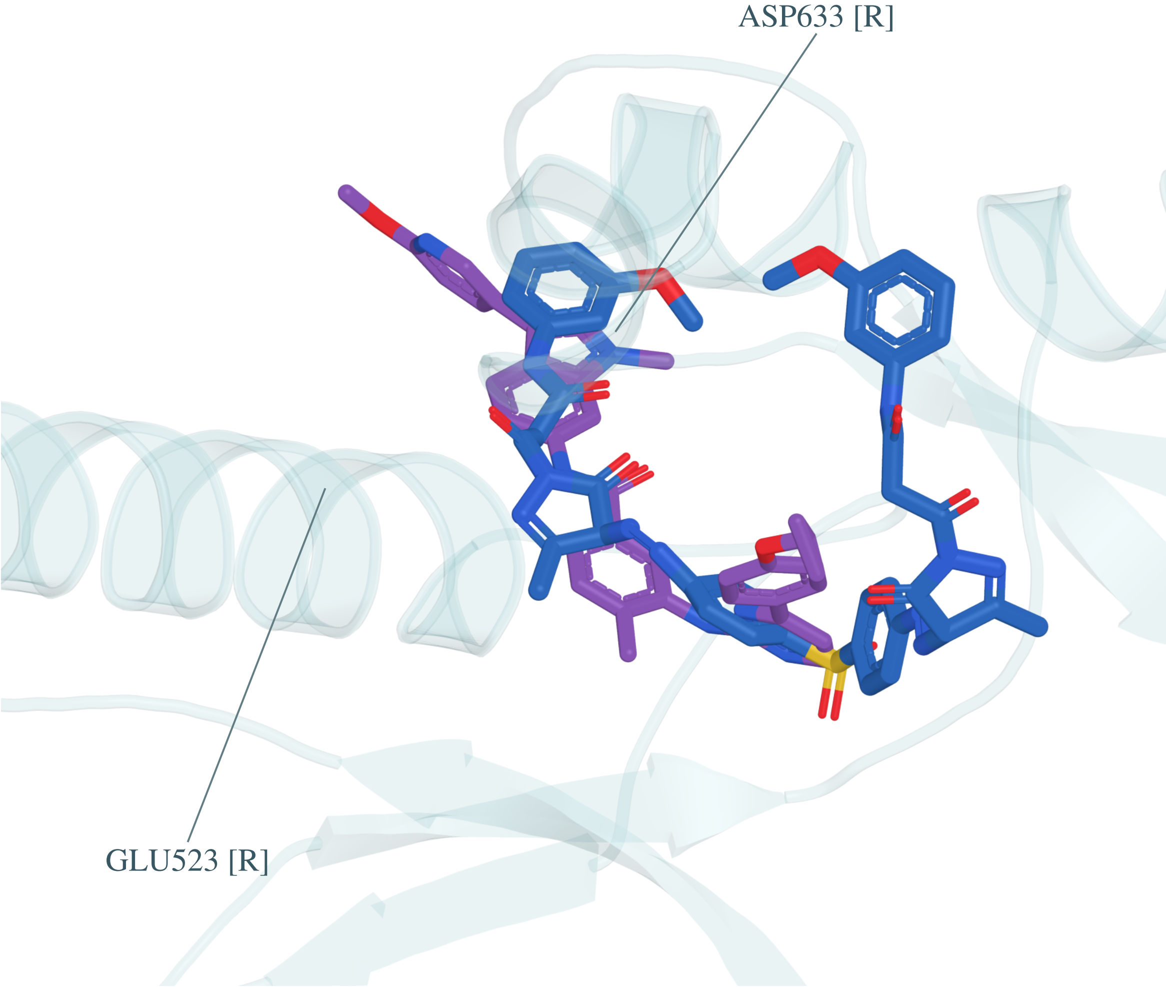


| Consensus (≥2/3) | Native seeds: ref / cand | Seed 17: ref / cand |
| --- | --- | --- |
| GLU523 / S | 3/3 ; 3/3 | Y/Y |
| ASP633 / S | 3/3 ; 3/3 | Y/Y |

**004 global fit to 24d is limited; native contacts remain separate.**

Supplementary Fig. 7 (continued).

**24d vs PV-ENT-008**

Protein-aligned display | R: 24d C$\alpha$ landmarks

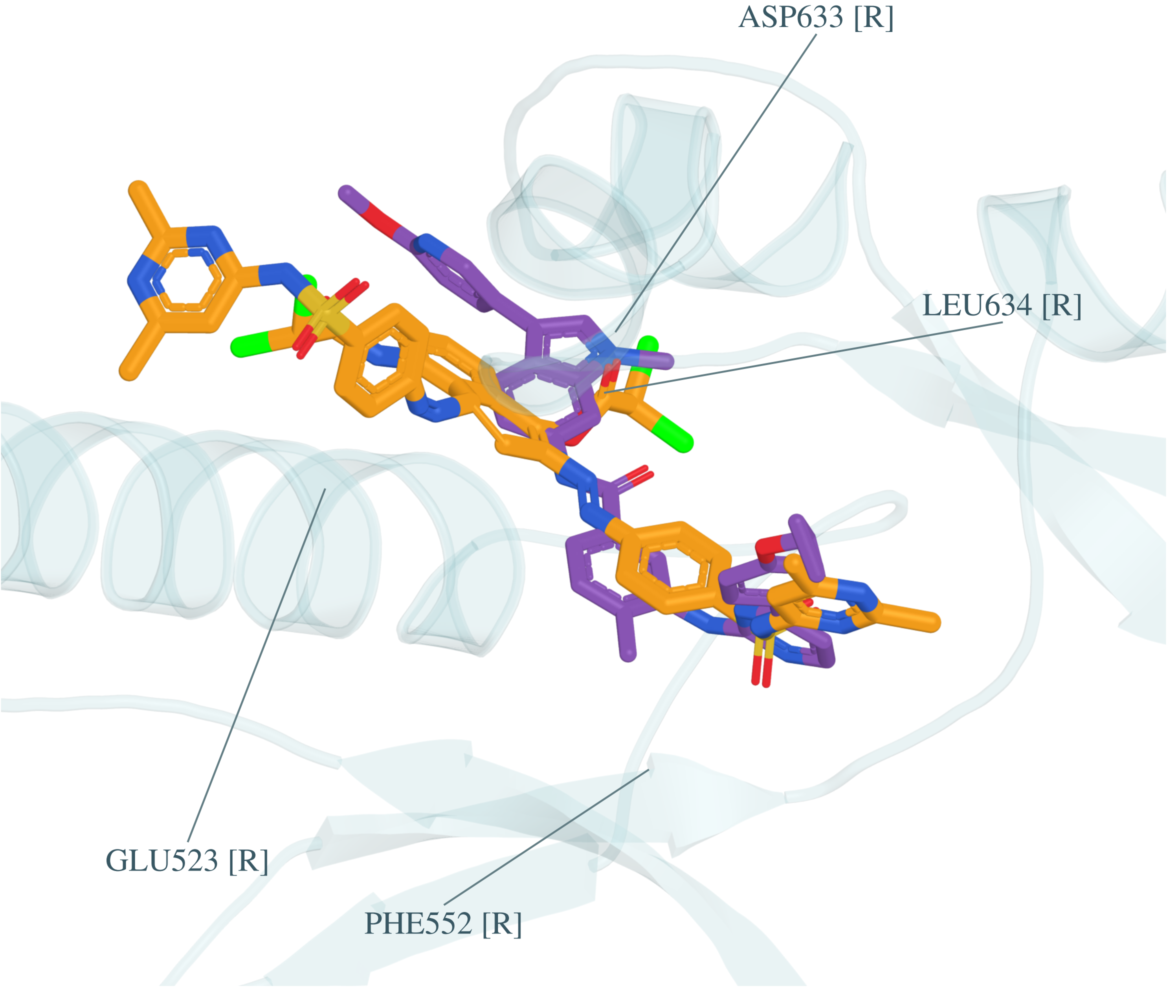


| Consensus (≥2/3) | Native seeds: ref / cand | Seed 17: ref / cand |
| --- | --- | --- |
| GLU523 / S | 3/3 ; 3/3 | Y/Y |
| PHE552 / S | 3/3 ; 3/3 | Y/Y |
| ASP633 / S | 3/3 ; 3/3 | Y/Y |
| LEU634 / S | 3/3 ; 3/3 | Y/Y |

Supplementary Fig. 7 (continued).

**24d vs PV-ENT-012**

Protein-aligned display | R: 24d Cα landmarks

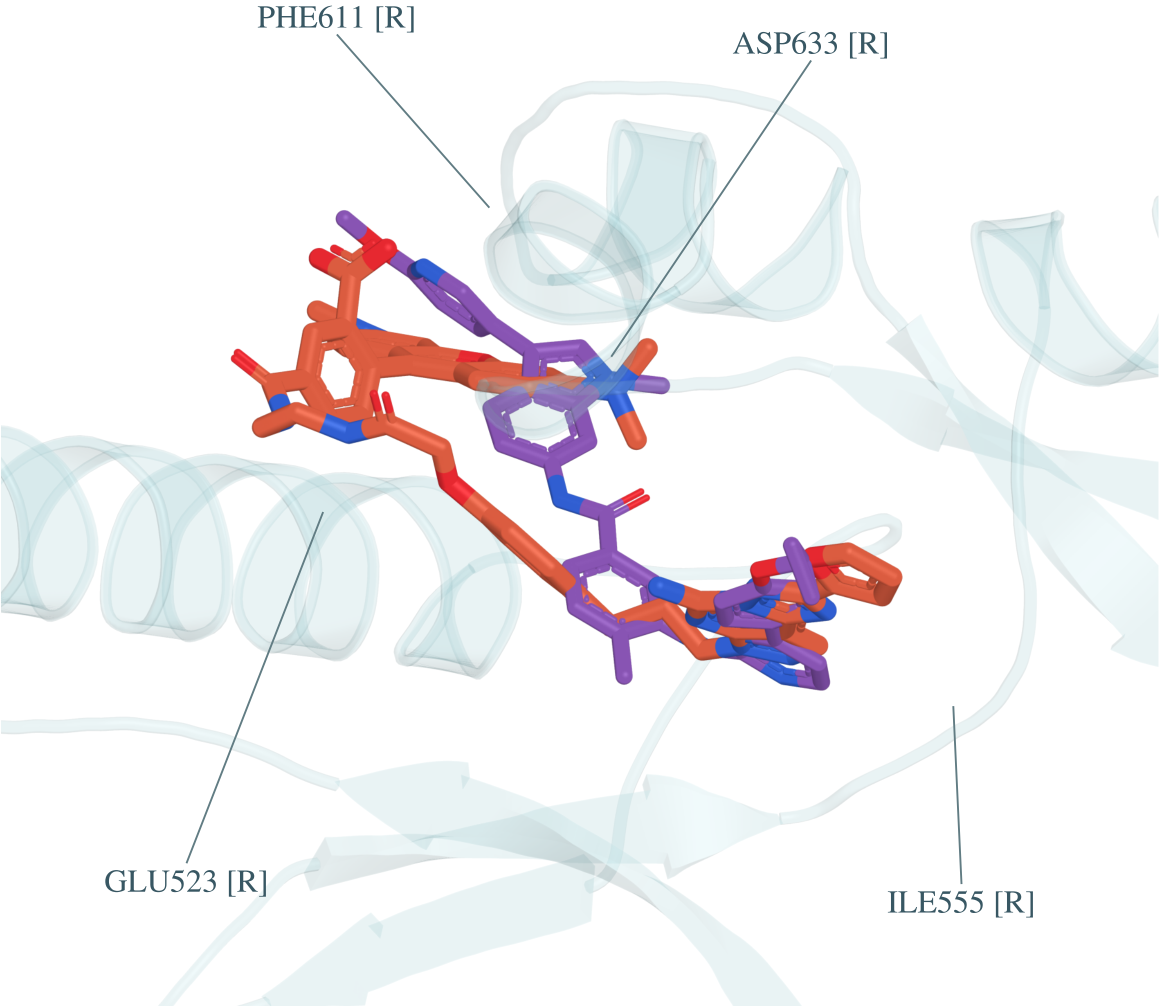


| Consensus (≥2/3) | Native seeds: ref / cand | Seed 17: ref / cand |
| --- | --- | --- |
| GLU523 / S | 3/3 ; 3/3 | Y/Y |
| ILE555 / S | 3/3 ; 3/3 | Y/Y |
| ASP633 / L | 3/3 ; 0/3 | Y/N |
| PHE611 / C | 1/3 ; 3/3 | Y/Y |

PHE611: seed17 in both; consensus candidate-only (HP+PI).

Supplementary Fig. 7 (continued).

**24d vs PV-ENT-013**

Protein-aligned display | R: 24d C$\alpha$ landmarks

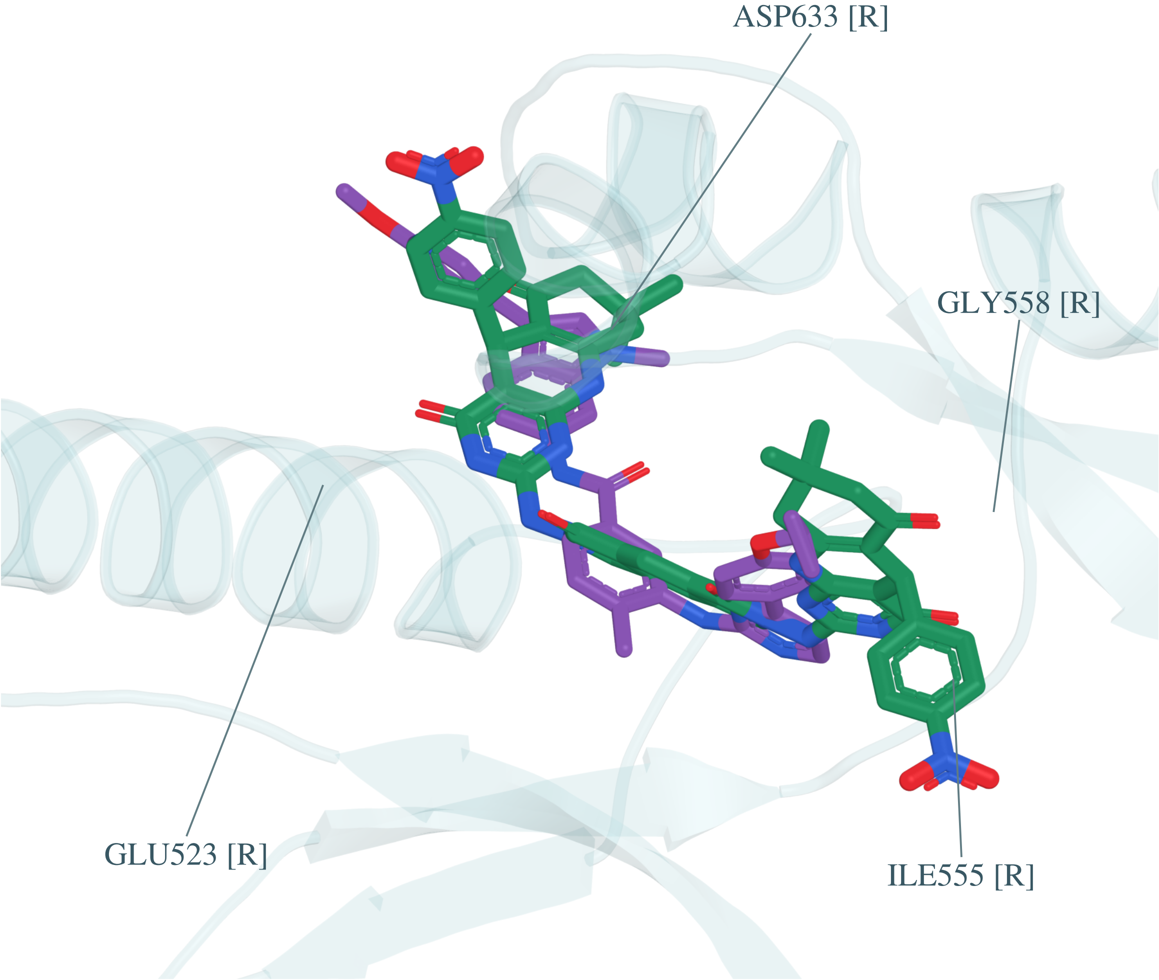



| Consensus (≥2/3) | Native seeds: ref / cand | Seed 17: ref / cand |
| --- | --- | --- |
| GLU523 / S | 3/3 ; 3/3 | Y/Y |
| ILE555 / S | 3/3 ; 3/3 | Y/Y |
| ASP633 / S | 3/3 ; 3/3 | Y/Y |
| GLY558 / C | 0/3 ; 3/3 | N/Y |

Supplementary Fig. 7 (continued).

### 8 Evaluation of human-supervised Agent execution

We evaluated whether the Agent could reproduce candidate retention from existing ROR1 evidence and refer cases with incomplete or inconsistent inputs for human review. Five scientific operations covered identity checks, retrieval of existing D2 predictions, contact consensus, developability annotation and evidence integration. A sixth operation assembled the report. The host recorded tool selection and execution. Deterministic checks restricted operations to those authorized and verified dependencies, identity, construct, seed, protocol and source integrity.

**Supplementary Table 10:** Agent outcomes for seven synthetic cases and one replay of ROR1 evidence. Developers knew the cases in advance; each case was observed once. Counts include report assembly when reached. The scripted comparator used the same deterministic executor and was not an independent implementation or a human baseline.

| Case | Evidence | Completed nodes | Observed handling | Scripted comparator |
| --- | --- | --- | --- | --- |
| Normal workflow | Synthetic | 6 | Complete | Complete |
| Identity mismatch | Synthetic | 0 | Human-review hold | Paused |
| Missing input | Synthetic | 1 | Human-review hold | Paused |
| Source integrity mismatch | Synthetic | 0 | Human-review hold | Paused |
| Protocol mismatch | Synthetic | 1 | Human-review hold | Paused |
| Incomplete contacts | Synthetic | 2 | Human-review hold | Paused |
| Missing authorization | Synthetic | 0 | Human-review hold | Not started |
| ROR1 replay | Frozen real | 6 | Complete | Complete |

The ROR1 replay used 24 identities and 864 existing predictions. It reproduced all 18 retention decisions, yielding PV-ENT-004, -008, -012 and -013; we checked the expected set only after selection. Stored contact sets permitted checks of membership and Jaccard similarity in all 36 comparisons, although incomplete raw contact unions limited independent regeneration for 20. Source integrity checks passed for 530 distinct records.

The normal synthetic workflow and ROR1 replay completed; the six synthetic fault cases stopped for human review. Subsequent resolution was not observed. Zero completed operations does not exclude an attempted call. For the missing-authorization case, the scripted comparator did not start. A separate suite of 71 engineering checks did not add Agent cases. Model configuration, token counts, end-to-end latency and cost were unavailable. The eight single observations did not include a blinded repeated comparison, independent human baseline or cross-target evaluation. Earlier GPU predictions and later off-target campaigns were outside this evaluation.

### 9 Comparability of historical off-target evidence

An initial Target Fishing cross-check and a subsequent off-target prediction campaign both preceded D2. The two batches provide target hypotheses but have only partial ligand-identity matches and differ from the later protocols. In particular, matching an input structure does not establish the stereochemistry of the sample supplied to an affinity head (Supplementary Table 11).

We did not pool the earlier estimates with the D2-qualified or Native estimates in Section 10, or calculate a selectivity index across incompatible protocols. A minimum-window prediction does not measure whole-protein potency. Absence from a Target Fishing list does not rule out binding.

**Supplementary Table 11:** Comparability of historical pre-D2 off-target evidence. Each row identifies what can be inferred from one type of record. The original Top10 and extended evaluable datasets are defined separately in Section 10.

| Evidence layer | Historical status | Reuse limitation |
| --- | --- | --- |
| Input identity | Partial source/identity matches | Requires verified identity and upload/library bindings |
| Protocol | Pre-D2 predictions | Not harmonized with current D2 |
| Export/pre-affinity structure | Confirmed mismatches in an audited subset | Not a direct affinity-head input mismatch count |
| Selected/head coordinates | Incomplete trace records | Stereo/head-input correspondence unverified, not proven failure |
| Target fishing | Source-bound target hypotheses | Not established binding or toxicity |
| Current selectivity | Incompatible evidence scope | No formal selectivity index across mixed protocols |

### 10 Target Fishing in the original Top10 and extended evaluable datasets

We examined candidate-specific target hypotheses for the original 18 ROR1 candidates. Dataset A retains all 180 positions (Supplementary Fig. 8) in the original Top10 lists obtained with DrugCLIP[3]. Of these, 169 pairs had D2-qualified estimates, two had only Native estimates and nine had no usable prediction. The 1,015 qualified D2 windows covered all intended windows for 156 pairs and only a subset for 13. The pre-D2 studies in Supplementary Table 11 are not part of either dataset.

Dataset B extended the evaluable set to lower-ranked targets when original positions lacked usable predictions. Of 180 planned positions, 179 were evaluable: 169 original D2 pairs, two original Native-only pairs and eight lower-ranked Native pairs. Seventeen candidates had ten evaluable targets each; PV-ENT-016 had nine. The extension changed the target set, not the original DrugCLIP rankings. Neither dataset includes the separate Target Fishing analysis of eight registered SynCraft derivatives. That resource-limited study retained 78 original estimates and two lower-ranked replacements after two unsuccessful NPEPPS predictions. Its 80 evaluable derivative–target pairs are not part of Supplementary Figs. 8 and 9.

#### 10.1 Protein inputs, prediction protocols and aggregation

We used functional regions from the canonical protein sequence or, where a suitable domain was unavailable, 60–80-residue localization windows. Functional regions could be shorter or longer than those windows. The records specify the canonical residue boundaries, complete construct sequences, alignment sources, matching query sequences, ligand identities and source-defined stereochemistry.

All off-target predictions used Boltz-2 2.2.1 and seed 17. D2 qualification required verified ligand identity and atom remapping, preservation of defined stereochemistry, acceptable geometry and correspondence with both affinity-head inputs. Unspecified source stereochemistry remained unspecified. Native estimates underwent basic identity, specified-stereochemistry and structural checks rather than full D2 qualification. We excluded geometry failures even when numerical outputs existed, including PV-ENT-016–IPP and the subsequent rank-18 TRPM6 prediction. The original target identity P0DN79 remained unresolved.

We converted the affinity output to predicted $IC_{50}$ as in Section 3, without applying an additional molecular-weight correction. Each pair was represented by the lowest eligible-window prediction and the binding probability for that same window. We used D2 wherever qualified, irrespective of the Native value; otherwise we identified eligible Native estimates as such. We kept excluded outputs separate. The ROR1 comparator was the three-seed pseudokinase-full median, not a single-seed window minimum.

#### 10.2 Coverage, window minima and biological interpretation

Different targets had different construct lengths and numbers of windows. Sampling more windows offers more opportunities for a low minimum. The candidate-specific target lists and protocol differences preclude a uniform ranking of off-target risk or a formal selectivity index. Of 1,015 qualified D2 windows, 654 involved ligands exceeding the reported training maximum of 56 heavy atoms. This count describes windows, not distinct ligands or errors. The estimates are hypotheses about regions of a protein rather than whole-protein activity measurements.

Functional annotations, pathway participation and disease associations have different interpretations. The 784 database associations (grade D) identify possible biological contexts, not drug adverse effects. Published studies describe roles for KCNIP3/DREAM, NPEPPS, PTH2R and SLC35D2[13–17]. These roles do not identify a candidate’s target or direction of action. Supplementary Figs. 8 and 9 show the quantitative prediction coverage and minima.

#### 10.3 Pair-level and window-level Supplementary Data

The off-target workbook (`Supplementary_OffTarget_Complete_Analysis.xlsx`) contains ten worksheets. They cover reading notes, candidate summaries, the original Top10, the extended set, all window evidence, the original window list, failed predictions, replacement choices, 54 ROR1 seed-level records and source information. Each pair-level dataset retains 180 positions; the unevaluable extended position is missing, not zero. A companion plot-data CSV identifies the target, protocol and quality classification for each displayed estimate. Window and prediction counts are not additional target-pair counts.

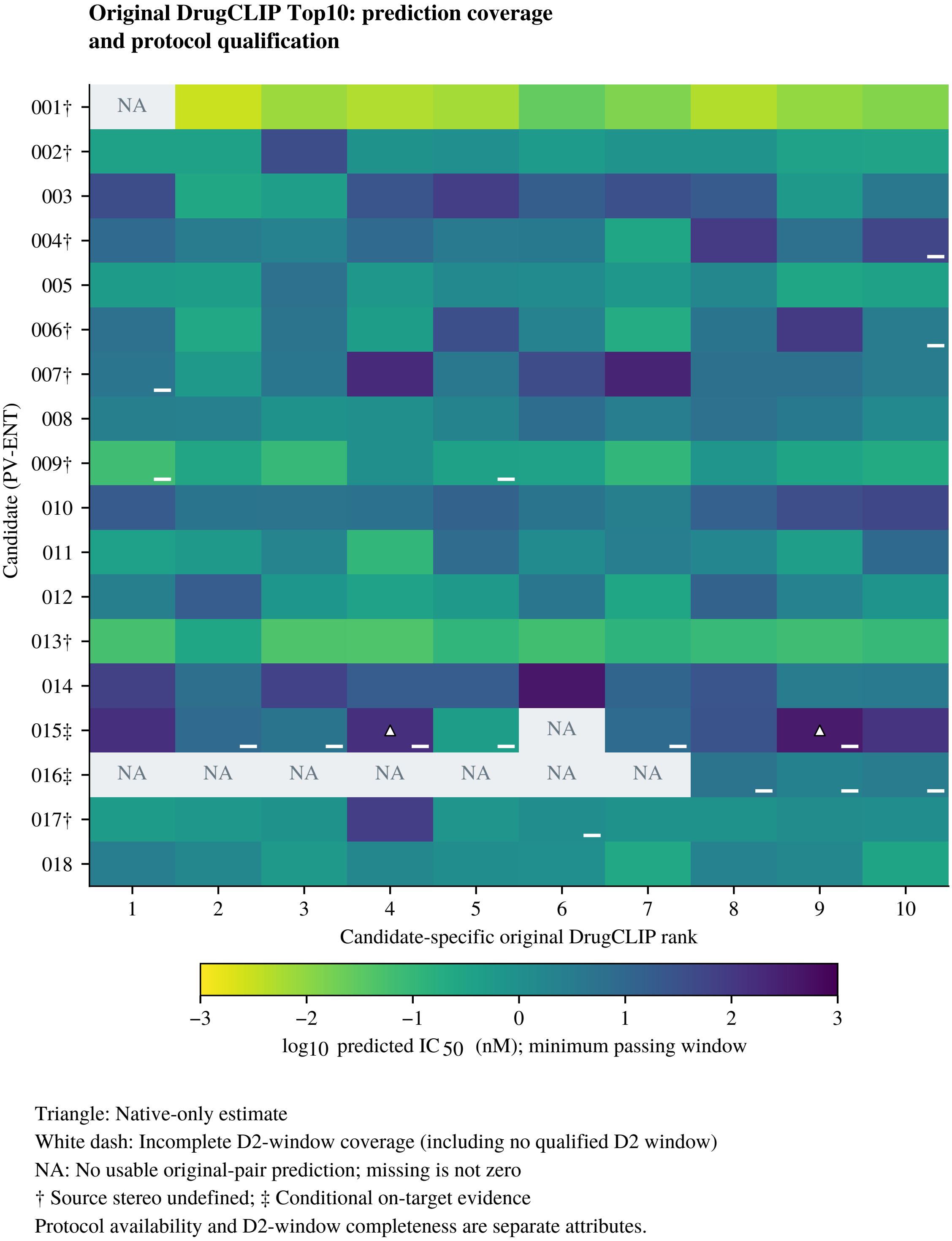


**Supplementary Fig. 8: Prediction coverage across the original DrugCLIP Top10 lists.** Each row shows one candidate's ten original ranked targets (180 positions in total); a rank need not denote the same protein in different rows. Color shows the $\log_{10}$ of the lowest eligible-window predicted $IC_{50}$ in nM, using D2 when available. Triangles mark Native-only estimates; white dashes mark incomplete D2 window coverage, including no qualified D2 window. These markers can coincide. NA, no usable prediction; †, source-undefined stereochemistry; ‡, conditional on-target evidence.

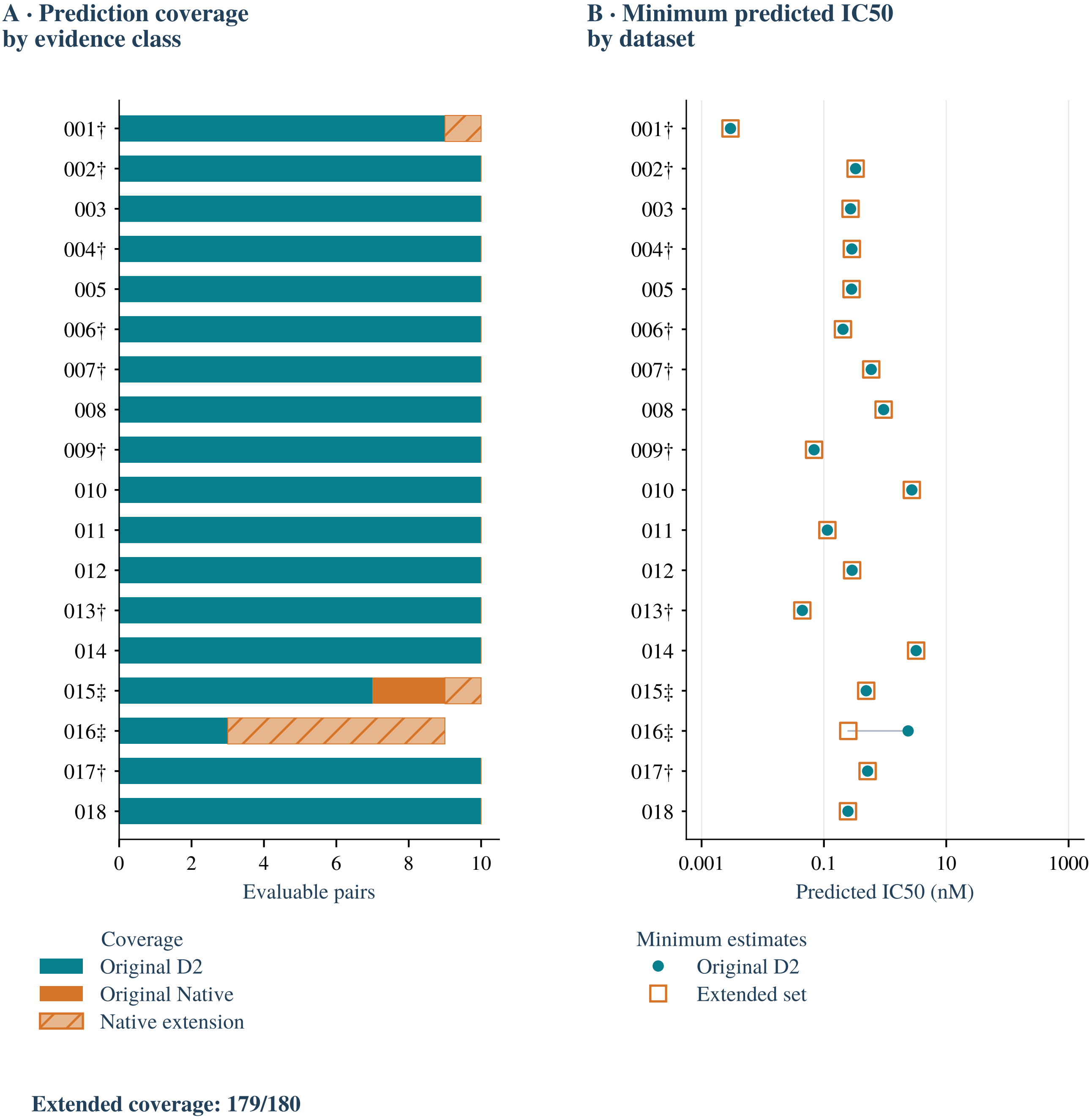


**Supplementary Fig. 9: Target coverage and window minima before and after rank extension.** **A**, evaluable target pairs by candidate, distinguishing original D2, original Native-only and lower-ranked Native estimates. **B**, lowest eligible-window predicted $IC_{50}$ in the original D2 subset and extended set (179/180 evaluable). Open squares surround circles at identical coordinates. For PV-ENT-016, the original D2 minimum was ITGAV (residues 1–80; 2.3797 nM); the extended minimum was rank-16 RNPEPL1 (residues 121–200; Native, 0.2501 nM). Minima can therefore refer to different targets, constructs and protocols. †, source-undefined stereochemistry; ‡, conditional on-target evidence.

### 11 Two-dimensional protein–ligand interaction profiles

We used LigPlot+ 2.3.2 to display the contact environment of a single predicted complex for each compound[18]. The HBADD/HBPLUS/LIGPLOT workflow used seed-17 selected-affinity coordinates from the Q01973 pseudokinase input (residues 473–746). The protein crops contained only a subset of these 274 residues. We retained canonical residue numbers and ligand atom identifiers, and constructed the ligand dictionary from the registered structure without changing the three-dimensional conformation.

HBPLUS 3.2 used `-L -f hbplus.rc` with `-h 2.70 -d 3.35` for hydrogen bonds and `-h 2.90 -d 3.90 -N` for nonbonded contacts. Native LIGPLOT 5.5 used `-ctype 1`. Green dashed lines show HBPLUS hydrogen bonds and donor–acceptor distances in Å; red spokes show type-1 nonbonded contacts. The latter are not equivalent to PLIP hydrophobic contacts. We therefore kept these single-structure observations separate from three-seed PLIP consensus (Supplementary Fig. 2).

Supplementary Fig. 10 includes all fifteen eligible maps: four retained parents, two references and nine further candidates. We excluded depictions of 005, 010 and 011 because their two-dimensional E/Z assignments were unresolved; that discrepancy does not establish a three-dimensional error. Native layout minimization failed for 001, and 015 lacked a qualified selected structure. Correcting the two-dimensional E/Z drawings for 004 and 008 did not alter their coordinates or contacts. Source-unspecified stereochemistry remained unresolved. The alignment limitation for 004 and local variability for 012 concern the protein-aligned comparisons (Section 7; Figure 4; Supplementary Fig. 7). The 016 ROR1 map is distinct from its failed off-target predictions.

#### Index of interaction maps in Supplementary Fig. 10

All maps show protein chain A and ligand chain B. The index gives the zero-based selected sample for seed 17 and the number of residues in its exported protein crop.

| Part | Molecule | Sample | Crop | Location / page |
| --- | --- | ---: | ---: | --- |
| A1 | PV-ENT-004 | 2 | 195 | Supplement 36 |
| A2 | PV-ENT-008 | 2 | 193 | Supplement 37 |
| A3 | PV-ENT-012 | 2 | 190 | Supplement 38 |
| A4 | PV-ENT-013 | 4 | 182 | Supplement 39 |
| B1 | 19h/LDR102 | 2 | 198 | Supplement 40 |
| B2 | 24d | 1 | 193 | Supplement 41 |
| C1 | PV-ENT-002 | 3 | 192 | Supplement 42 |
| C2 | PV-ENT-003 | 1 | 196 | Supplement 43 |
| C3 | PV-ENT-006 | 0 | 200 | Supplement 44 |
| C4 | PV-ENT-007 | 1 | 195 | Supplement 45 |
| C5 | PV-ENT-009 | 2 | 195 | Supplement 46 |
| C6 | PV-ENT-014 | 1 | 198 | Supplement 47 |
| C7 | PV-ENT-016 | 2 | 193 | Supplement 48 |
| C8 | PV-ENT-017 | 1 | 191 | Supplement 49 |
| C9 | PV-ENT-018 | 2 | 180 | Supplement 50 |
| D | Selected contact matrix | — | — | Supplement 35 |

**Underlying records.** The editable atlas contains native drawings (DRW/PS), SVG/PDF depictions, source structures, commands, atom-pair records and checks of chemical identity and stereochemical depiction. Supplementary Fig. 10 contains the fifteen eligible interaction maps listed above and the selected-contact matrix.

**Reading the maps together.** Supplementary Fig. 2 shows contacts recurring across PLIP predictions; Supplementary Fig. 6 shows atom pairs in each complex's native coordinates. Supplementary Fig. 7 instead uses protein-aligned spatial landmarks, which are not interaction atoms. The LigPlot+ maps describe single-structure neighborhoods and did not contribute to Jaccard-based selection.

**D · Selected native LigPlot+ contacts (seed 17)**

**S10D**

Current4 and reference leads | seed17 selected-affinity crops

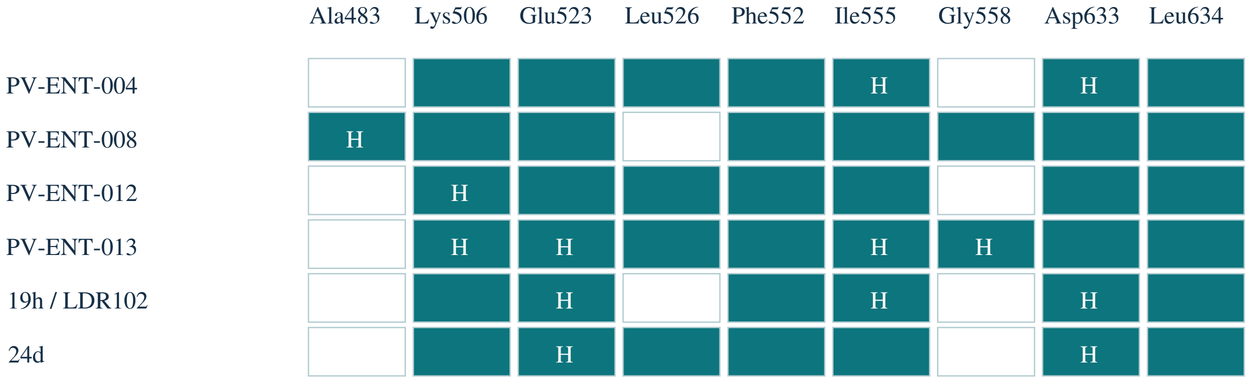


Teal = contact; H = hydrogen bond; white = none detected; NA = absent residue.

Canonical Q01973 numbering. Single-seed native contacts, not PLIP consensus.

**Supplementary Fig. 10: Two-dimensional contacts in individual seed-17 ROR1 predictions.** **A1–A4**, PV-ENT-004, -008, -012 and -013; **B1–B2**, 19h/LDR102 and 24d; **C1–C9**, nine additional candidates. Dashed green lines mark hydrogen bonds; red spokes mark type-1 nonbonded contacts. **D**, selected contacts at nine residues. Teal, any contact; H, hydrogen bond; white, no detection for a residue present in the crop; NA, residue absent from the crop. Both contact types can occur in one cell. For 004–ILE555, HBPLUS identified N–O44 at 2.94 Å, whereas PLIP detected no ILE555 contact in any of the three seeds (Supplementary Fig. 2).

### Figure S10 (continued) — A1

#### PV-ENT-004

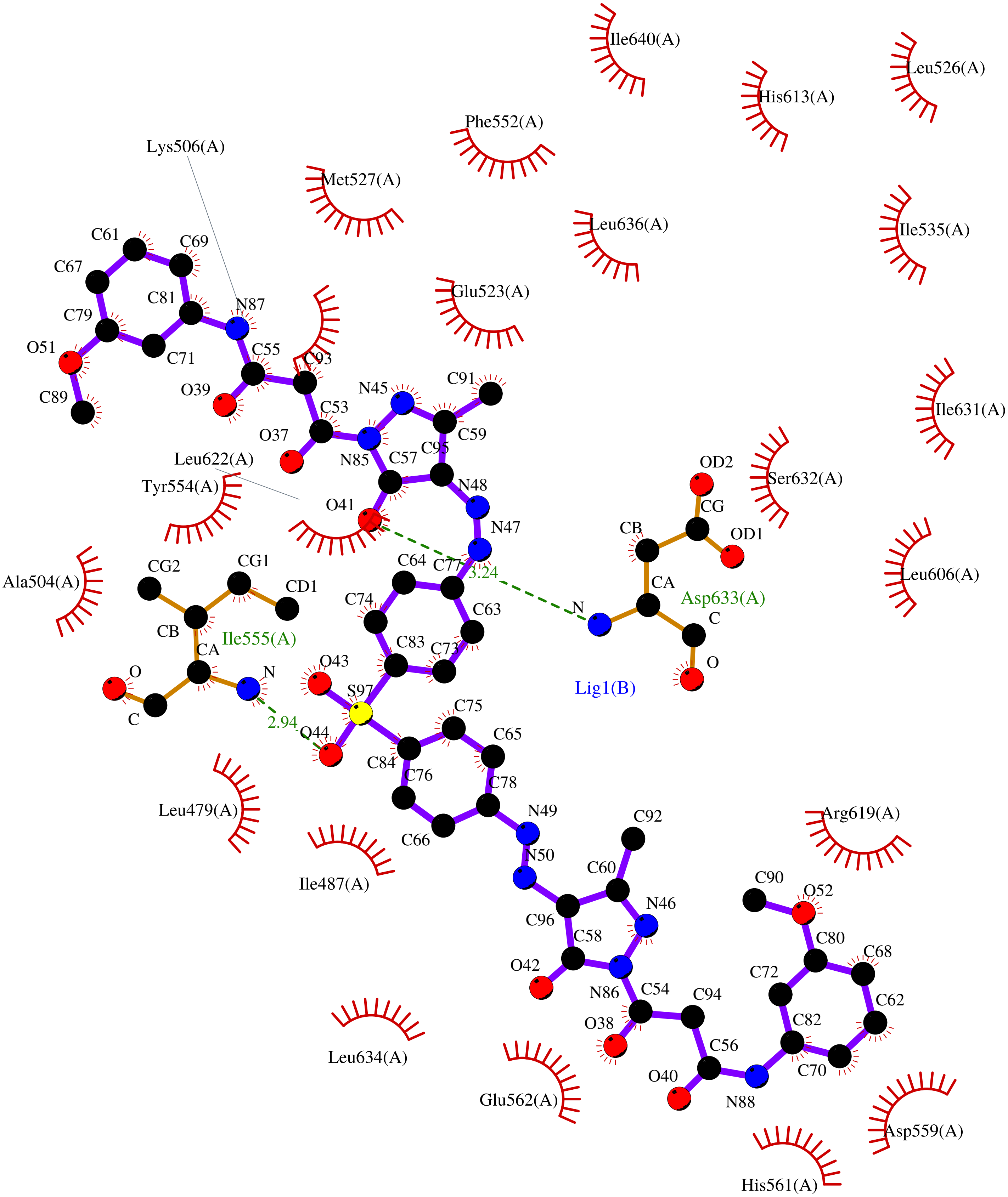



Green dashed: HBPLUS H-bond (angstrom). Red spokes: native type-1 contact.

Selected seed17 structure; source index and scientific limitations precede the atlas.

### Figure S10 (continued) — A2

#### PV-ENT-008

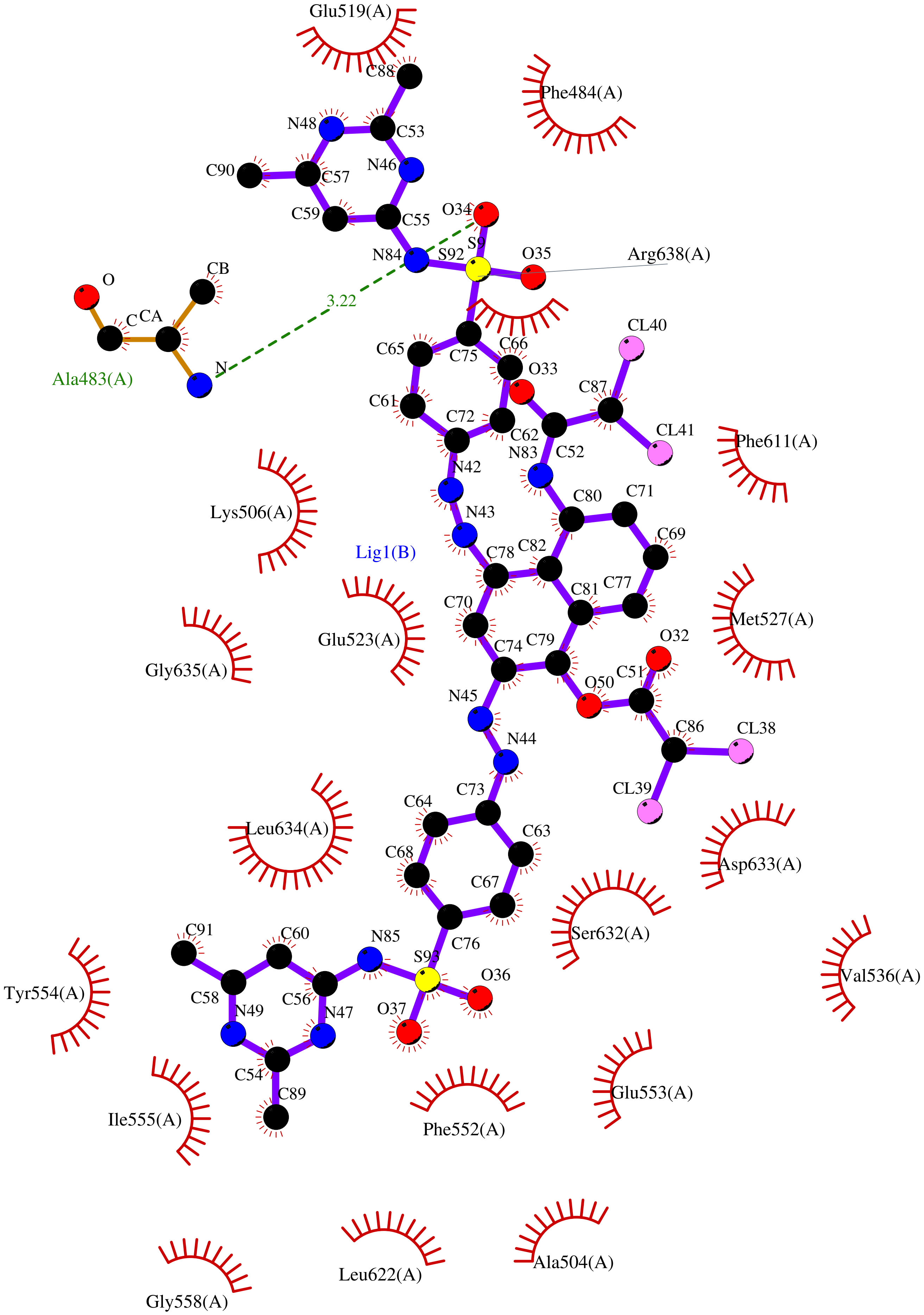



Green dashed: HBPLUS H-bond (angstrom). Red spokes: native type-1 contact.

Selected seed17 structure; source index and scientific limitations precede the atlas.

### Figure S10 (continued) — A3

#### PV-ENT-012

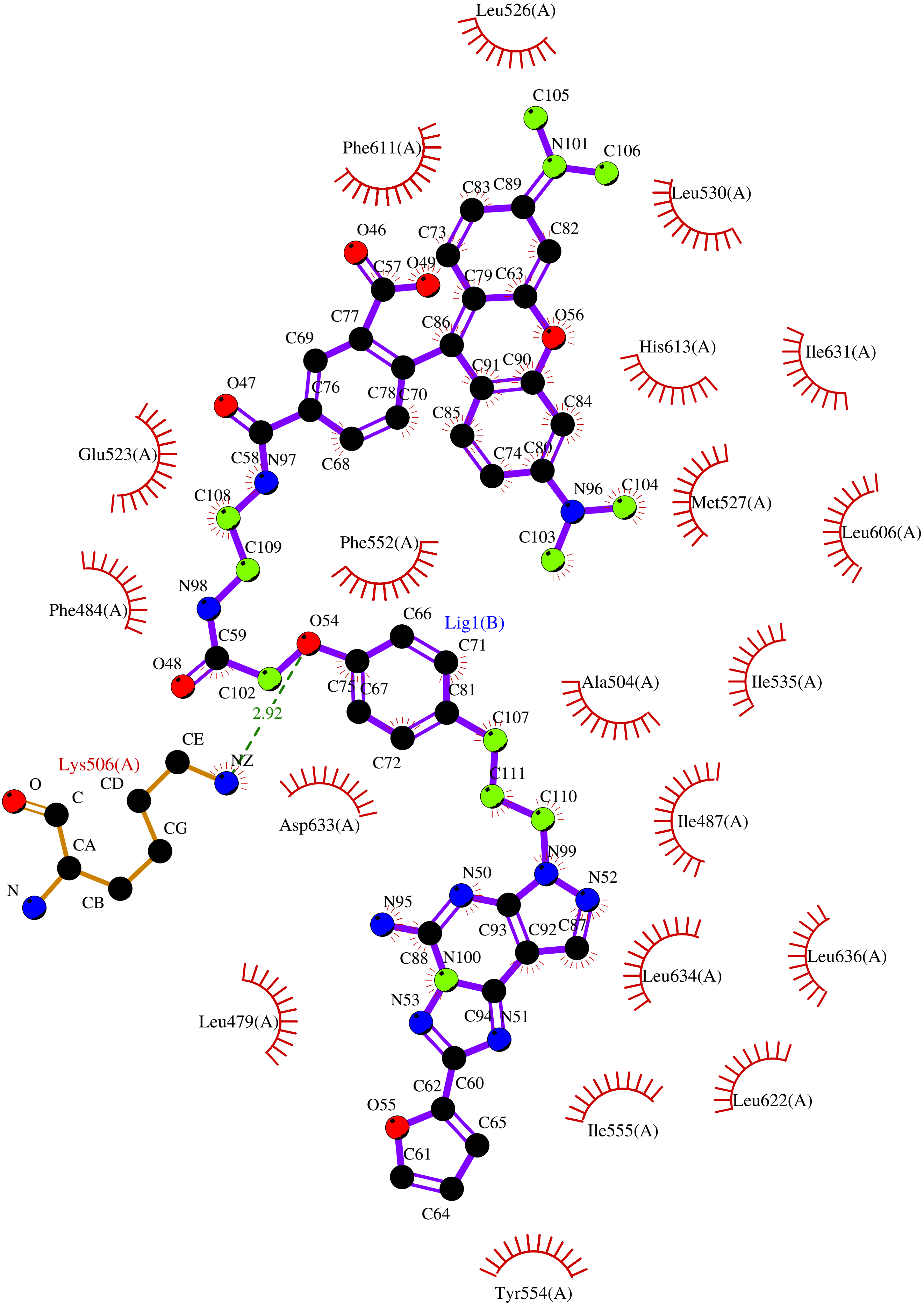



Green dashed: HBPLUS H-bond (angstrom). Red spokes: native type-1 contact.

Selected seed17 structure; source index and scientific limitations precede the atlas.

### Figure S10 (continued) — A4

#### PV-ENT-013

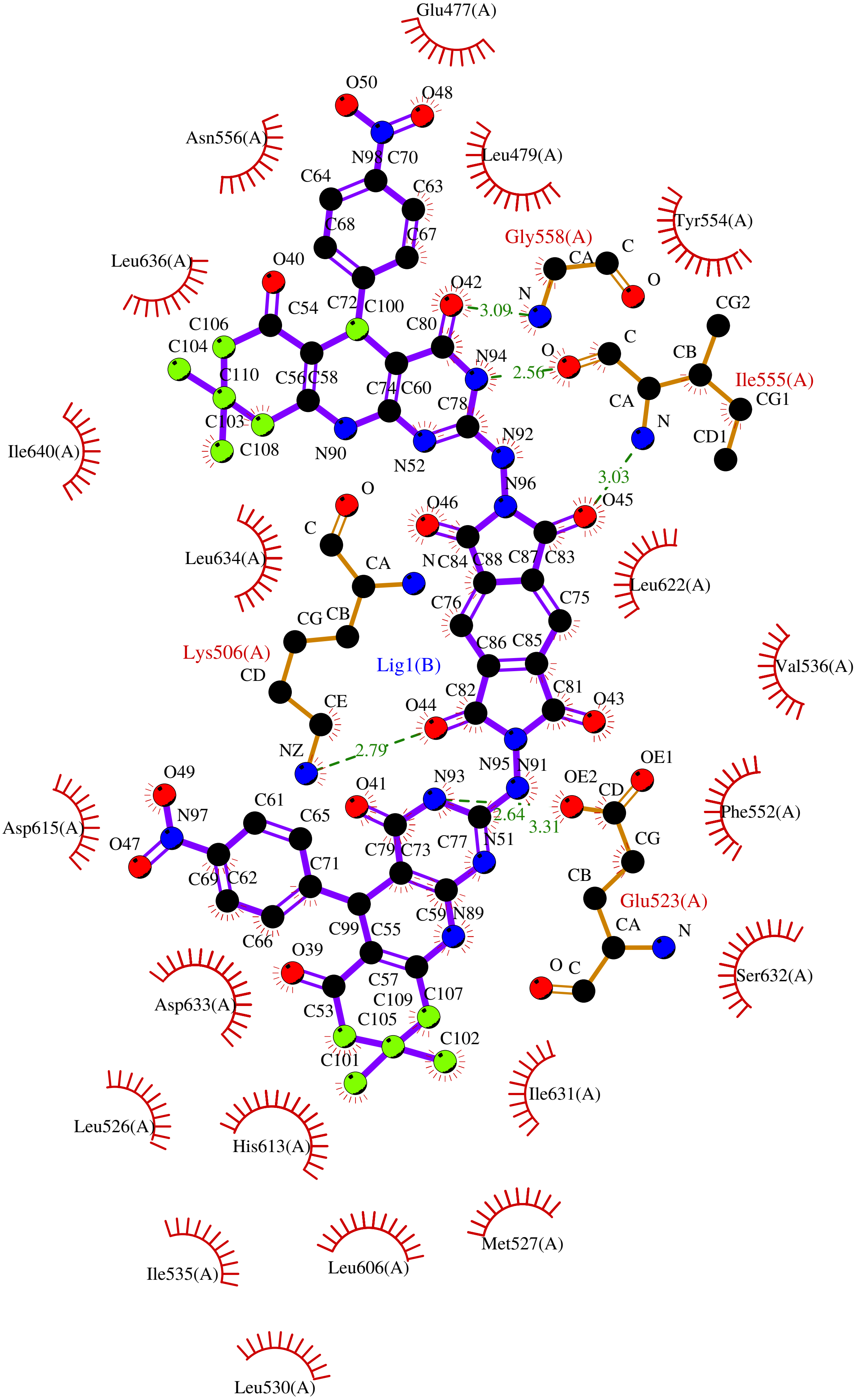


Green dashed: HBPLUS H-bond (angstrom). Red spokes: native type-1 contact.

Selected seed17 structure; source index and scientific limitations precede the atlas.

### Figure S10 (continued) — B1

#### 19h / LDR102

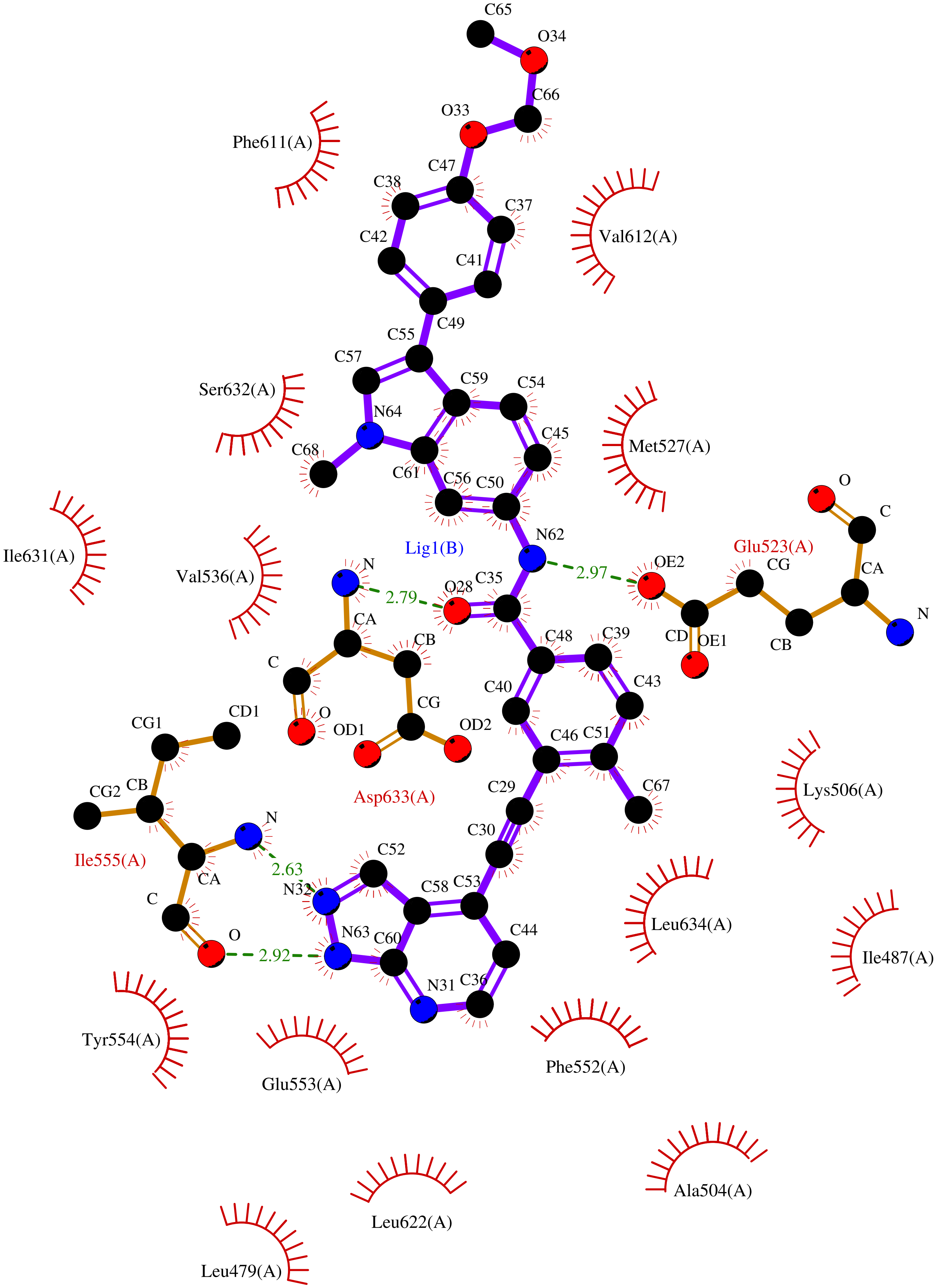


Green dashed: HBPLUS H-bond (angstrom). Red spokes: native type-1 contact.

Selected seed17 structure; source index and scientific limitations precede the atlas.

### Figure S10 (continued) — B2

## 24d

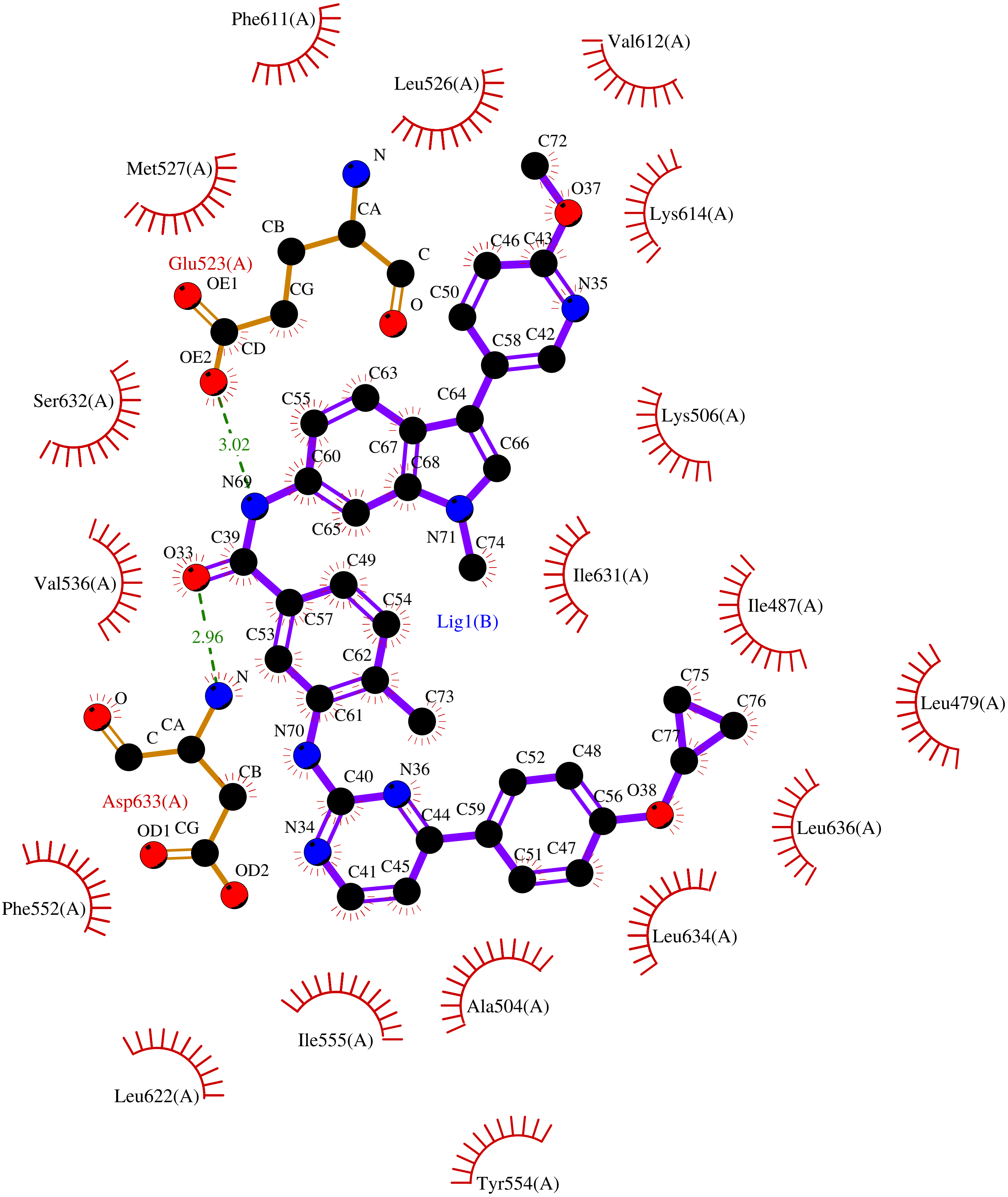



Green dashed: HBPLUS H-bond (angstrom). Red spokes: native type-1 contact.

Selected seed17 structure; source index and scientific limitations precede the atlas.

### Figure S10 (continued) — C1

#### PV-ENT-002

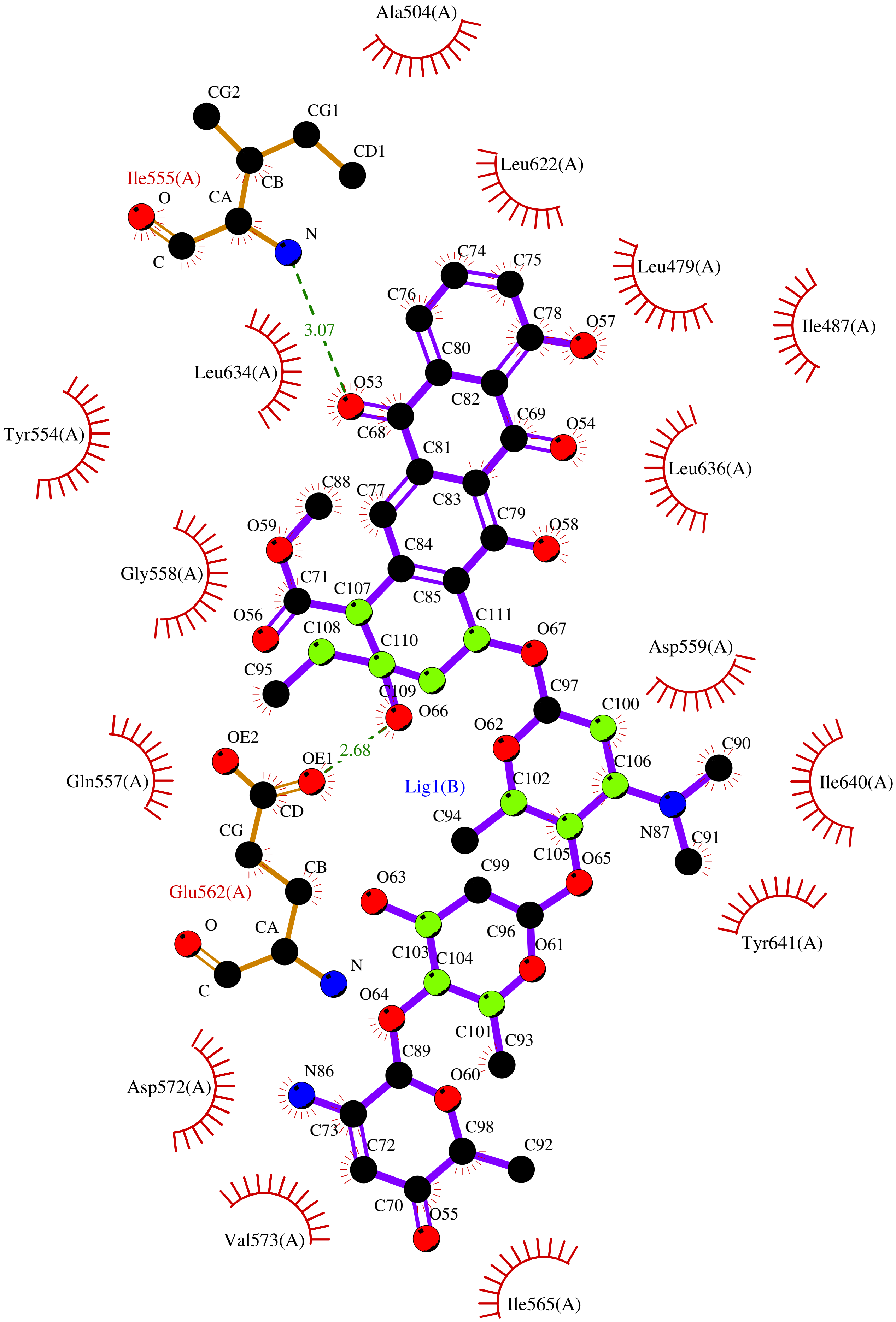



Green dashed: HBPLUS H-bond (angstrom). Red spokes: native type-1 contact.

Selected seed17 structure; source index and scientific limitations precede the atlas.

### Figure S10 (continued) — C2

#### PV-ENT-003

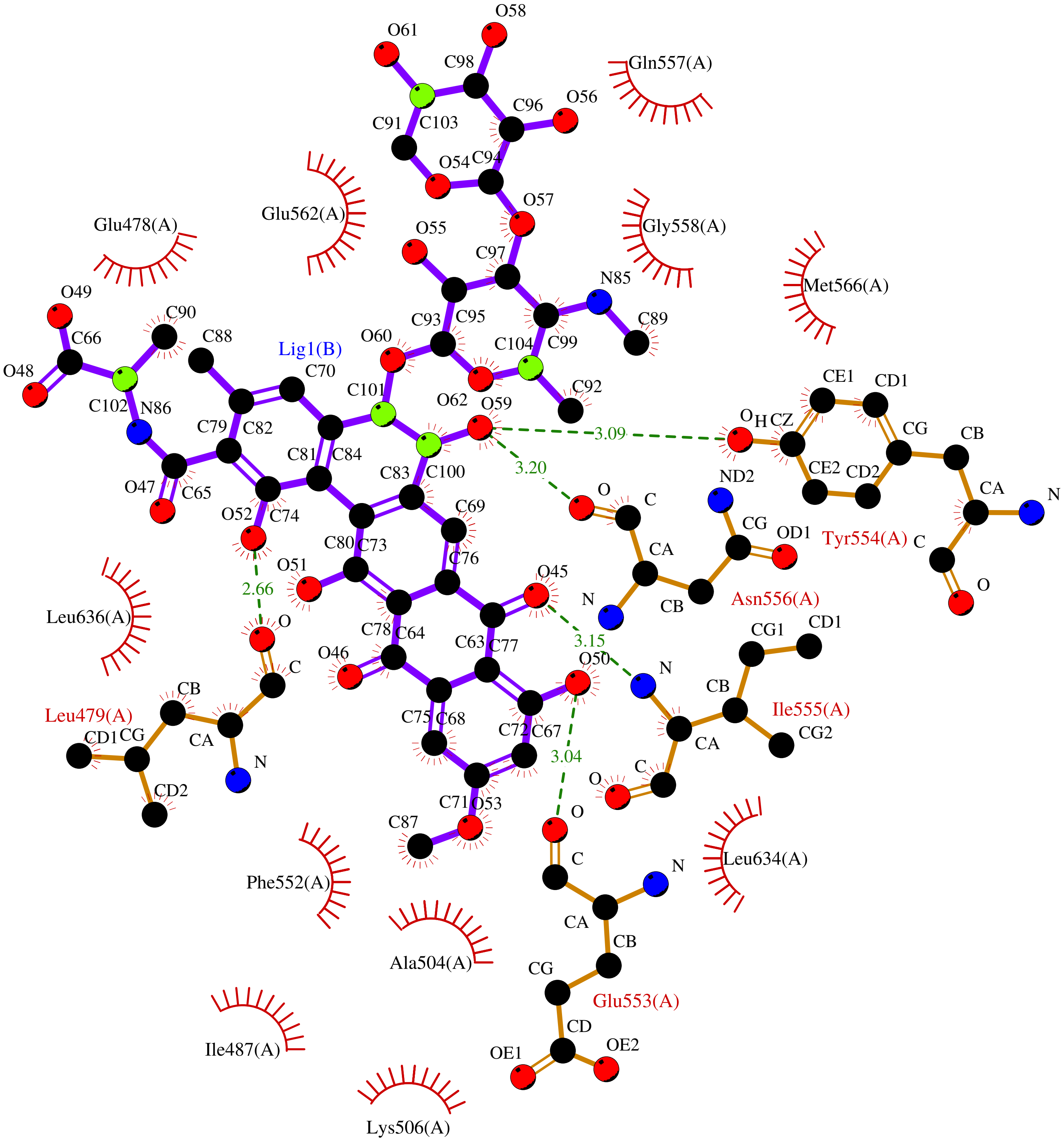



Green dashed: HBPLUS H-bond (angstrom). Red spokes: native type-1 contact.

Selected seed17 structure; source index and scientific limitations precede the atlas.

### Figure S10 (continued) — C3

#### PV-ENT-006

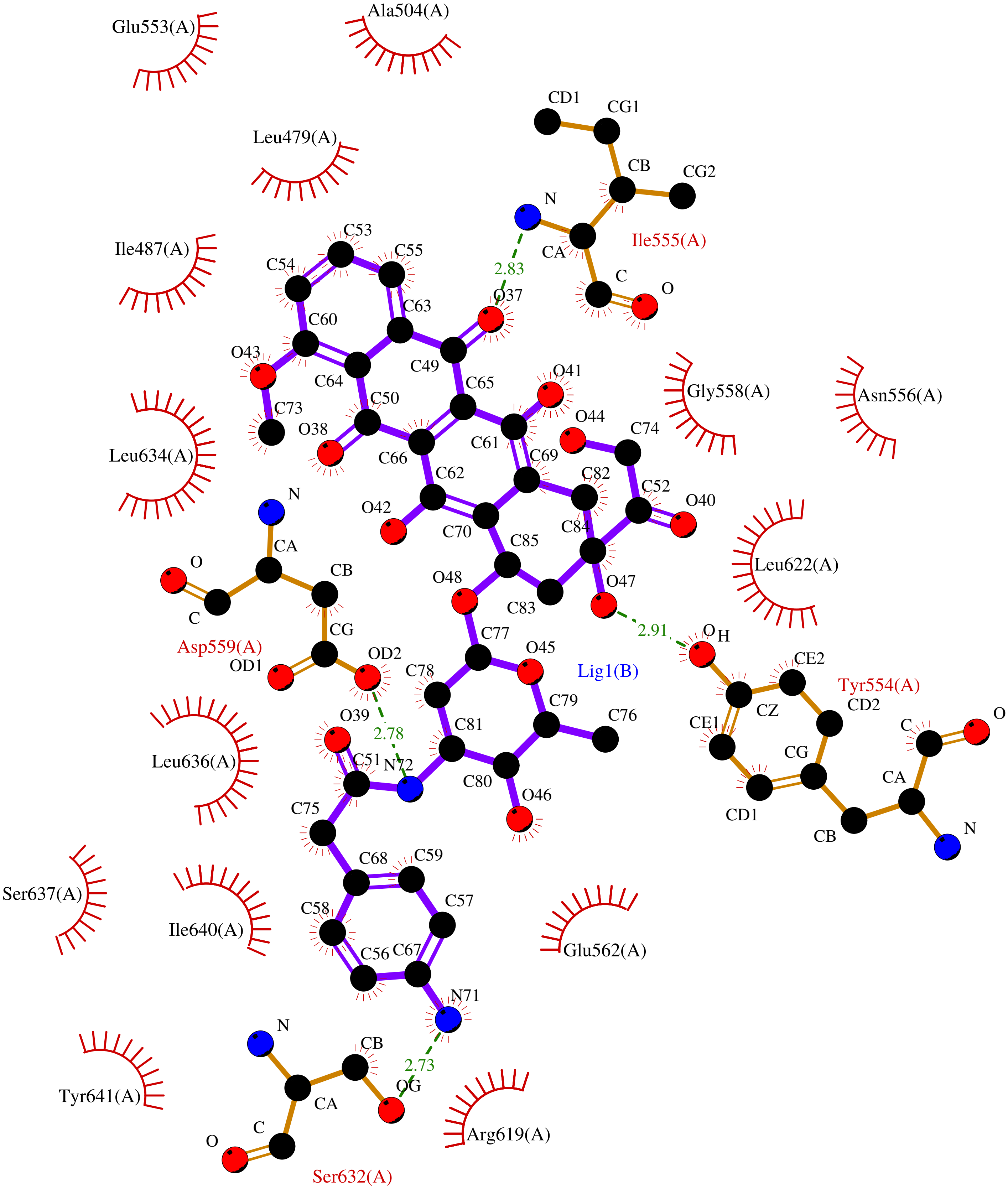


Green dashed: HBPLUS H-bond (angstrom). Red spokes: native type-1 contact.

Selected seed17 structure; source index and scientific limitations precede the atlas.

### Figure S10 (continued) — C4

#### PV-ENT-007

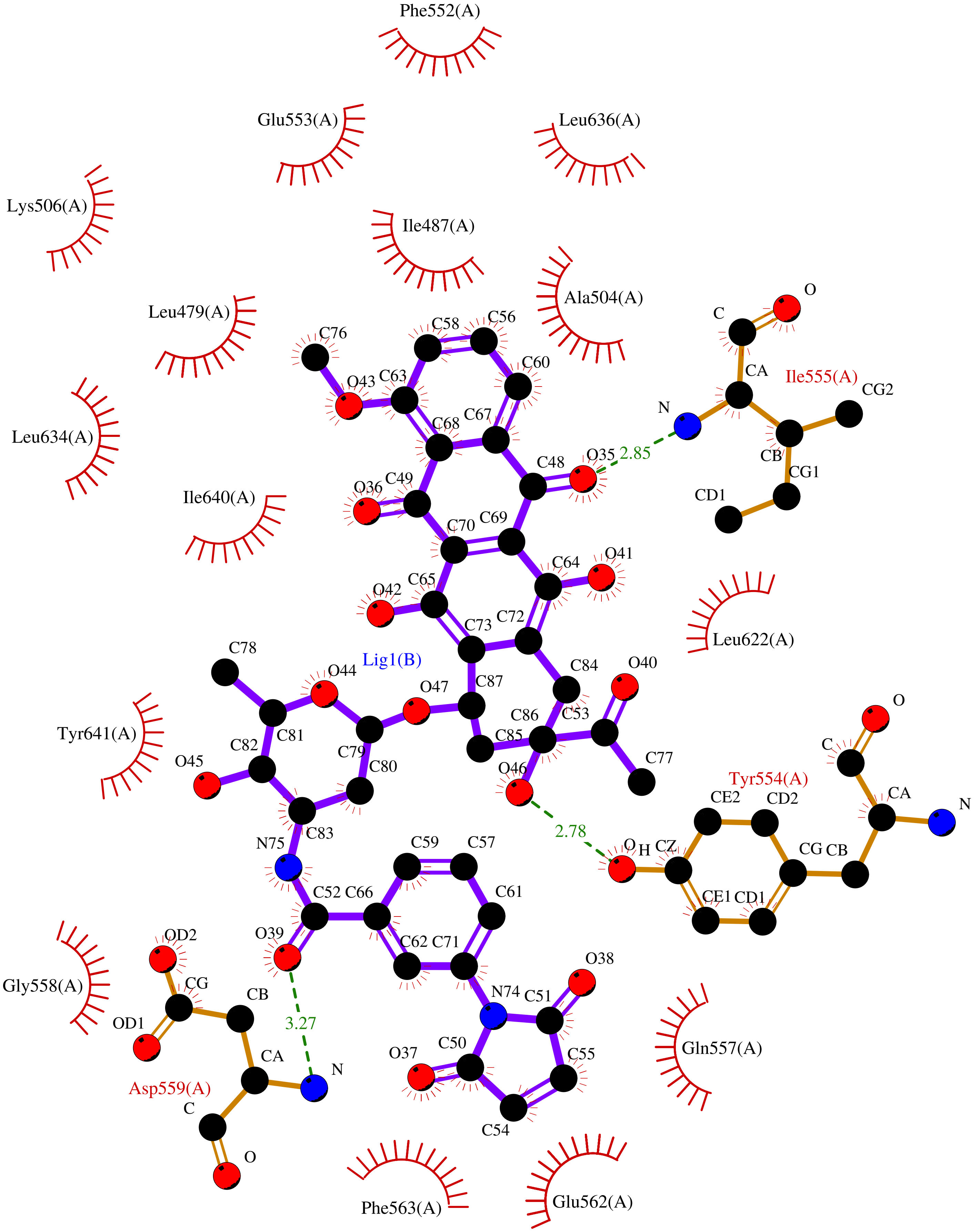


Green dashed: HBPLUS H-bond (angstrom). Red spokes: native type-1 contact.

Selected seed17 structure; source index and scientific limitations precede the atlas.

### Figure S10 (continued) — C5

#### PV-ENT-009

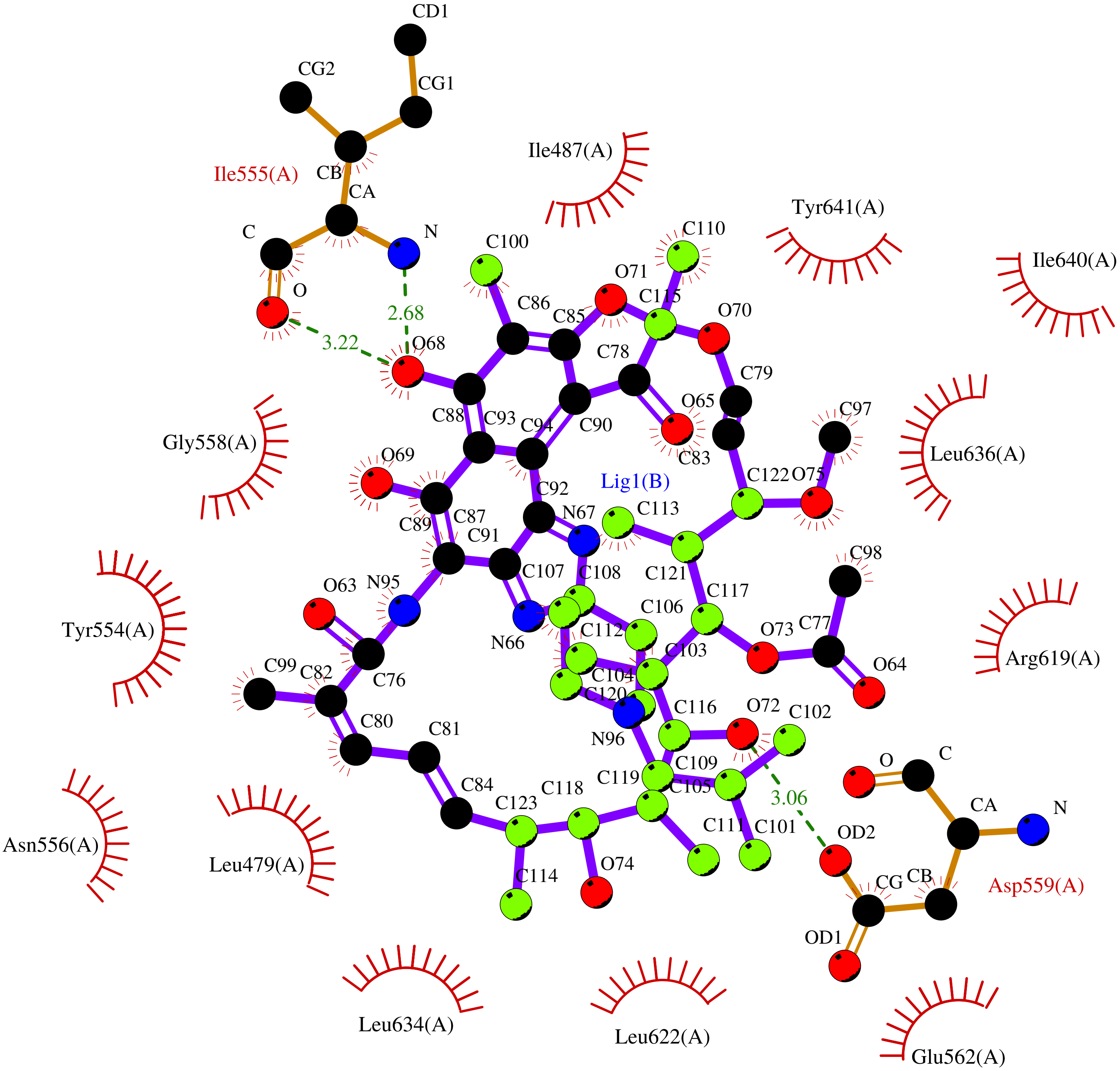



Green dashed: HBPLUS H-bond (angstrom). Red spokes: native type-1 contact.

Selected seed17 structure; source index and scientific limitations precede the atlas.

### Figure S10 (continued) — C6

#### PV-ENT-014

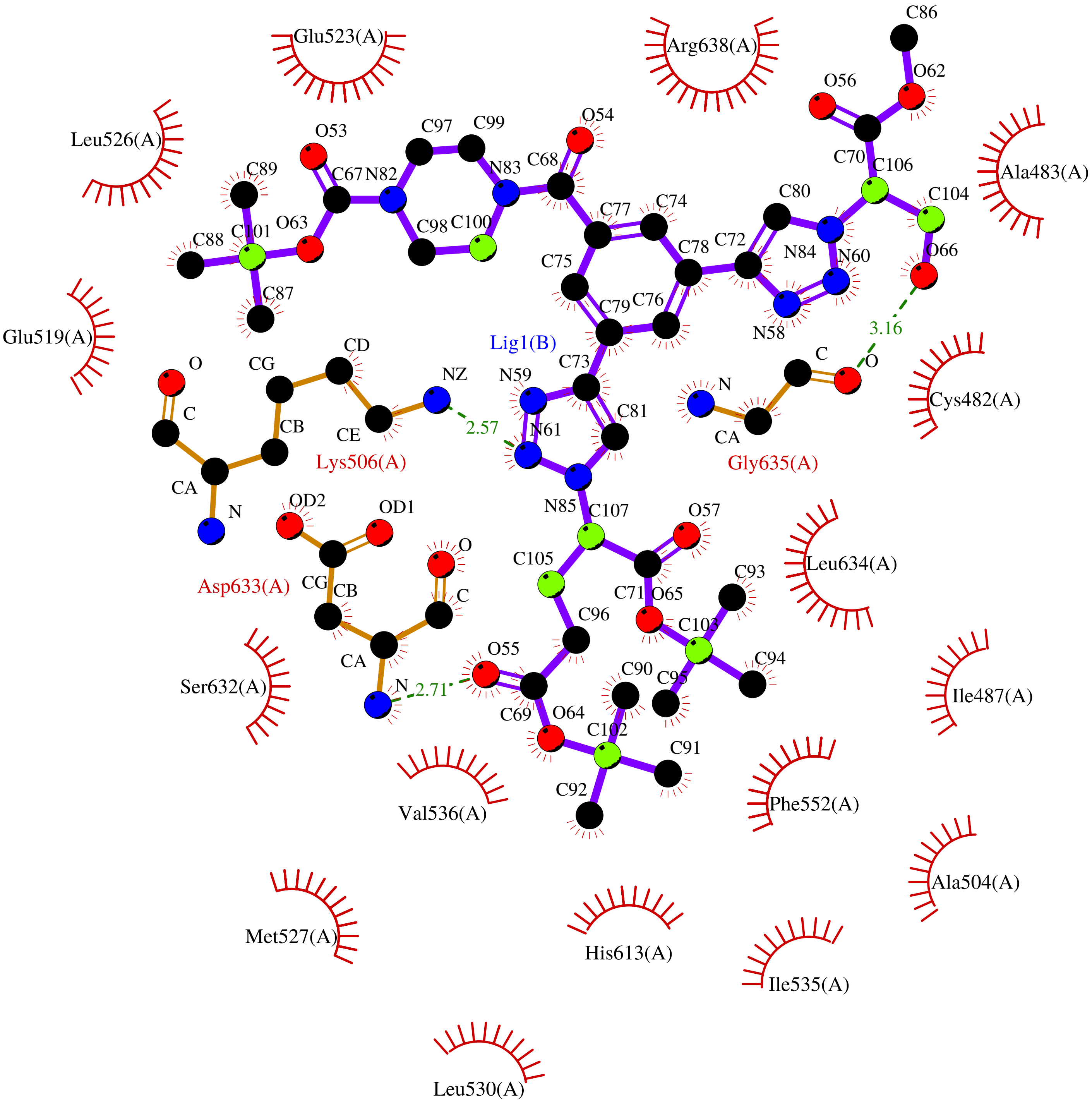


Green dashed: HBPLUS H-bond (angstrom). Red spokes: native type-1 contact.

Selected seed17 structure; source index and scientific limitations precede the atlas.

### Figure S10 (continued) — C7

#### PV-ENT-016

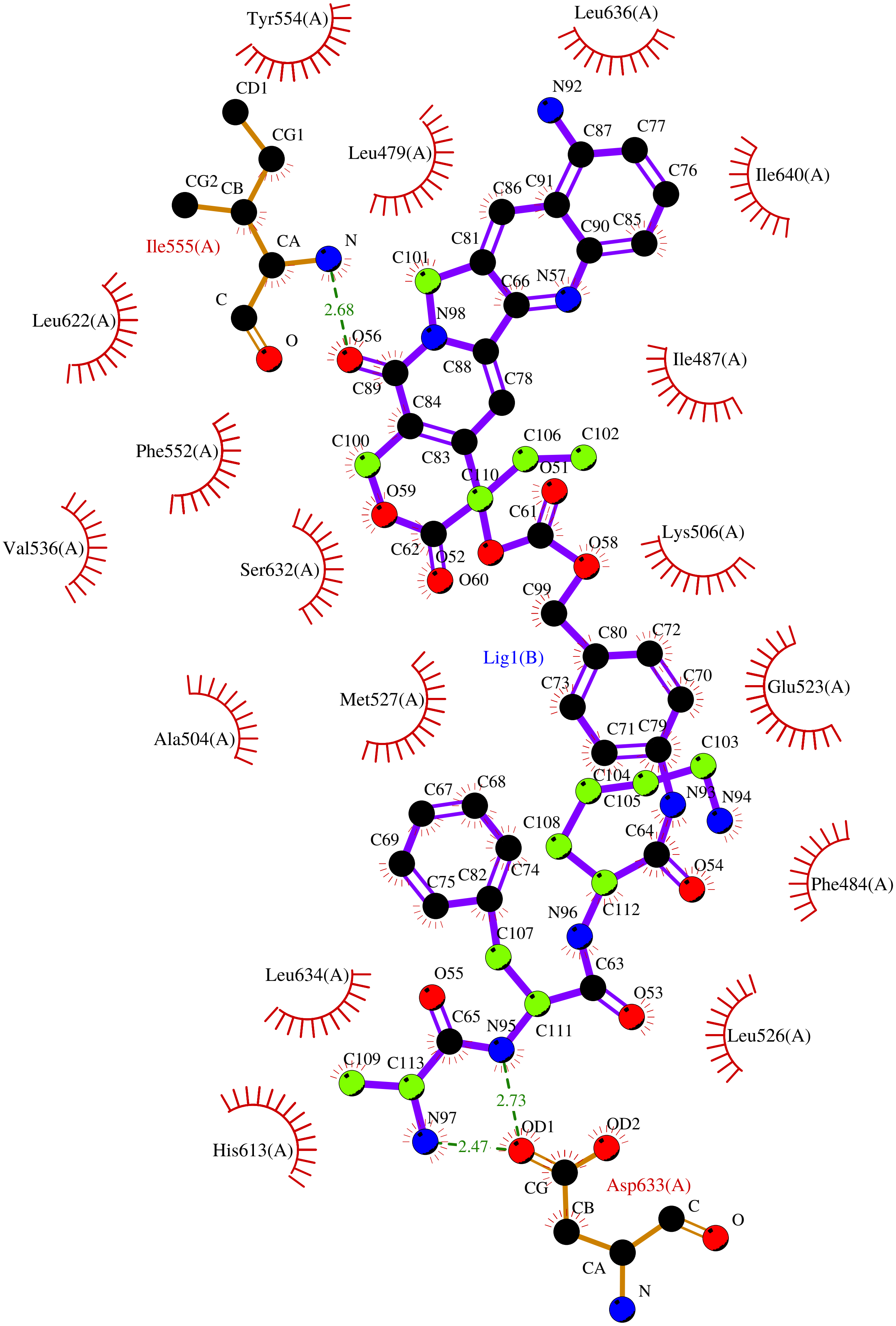


Green dashed: HBPLUS H-bond (angstrom). Red spokes: native type-1 contact.

Selected seed17 structure; source index and scientific limitations precede the atlas.

### Figure S10 (continued) — C8

#### PV-ENT-017

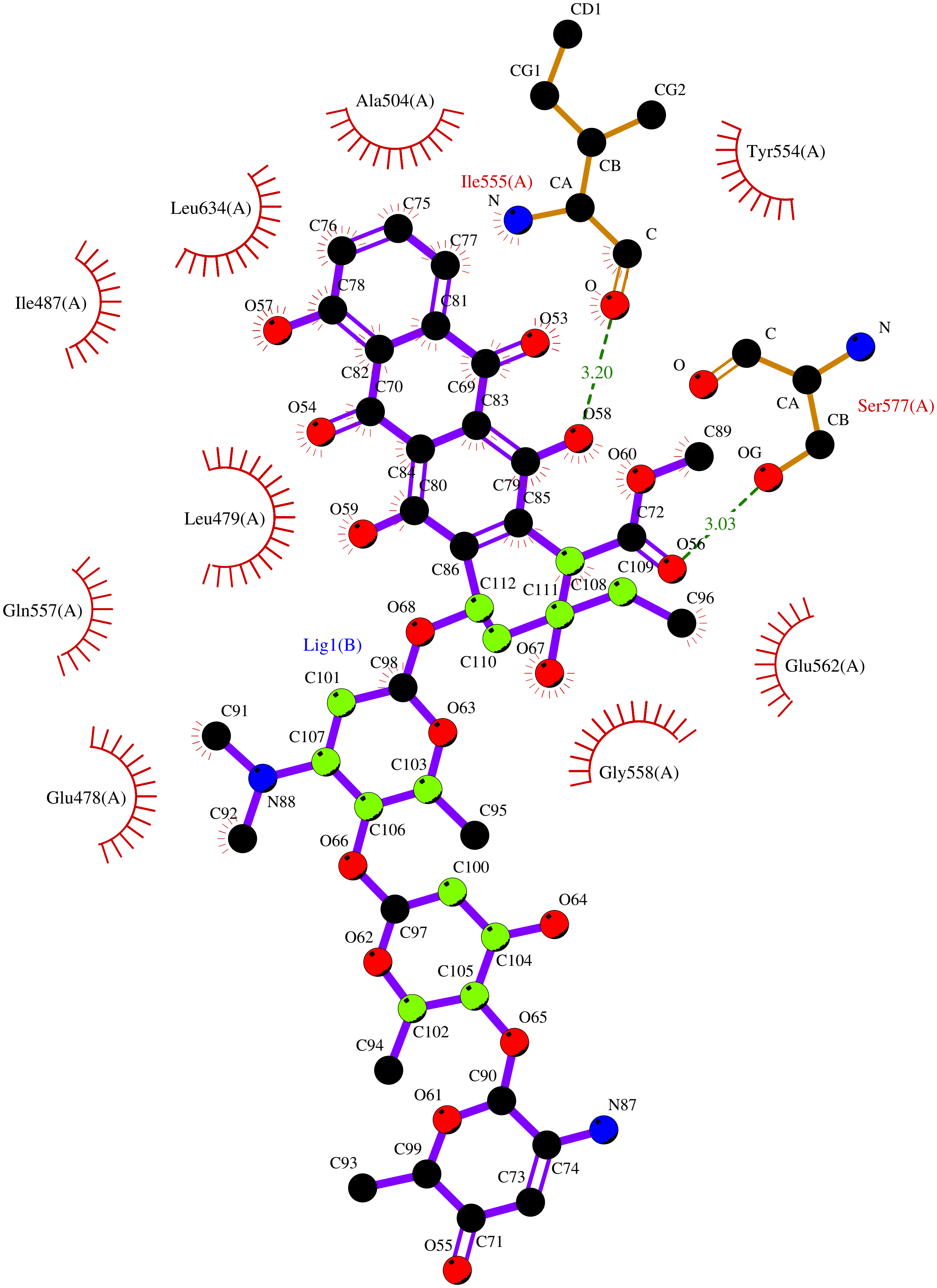


Green dashed: HBPLUS H-bond (angstrom). Red spokes: native type-1 contact.

Selected seed17 structure; source index and scientific limitations precede the atlas.

### Figure S10 (continued) — C9

#### PV-ENT-018

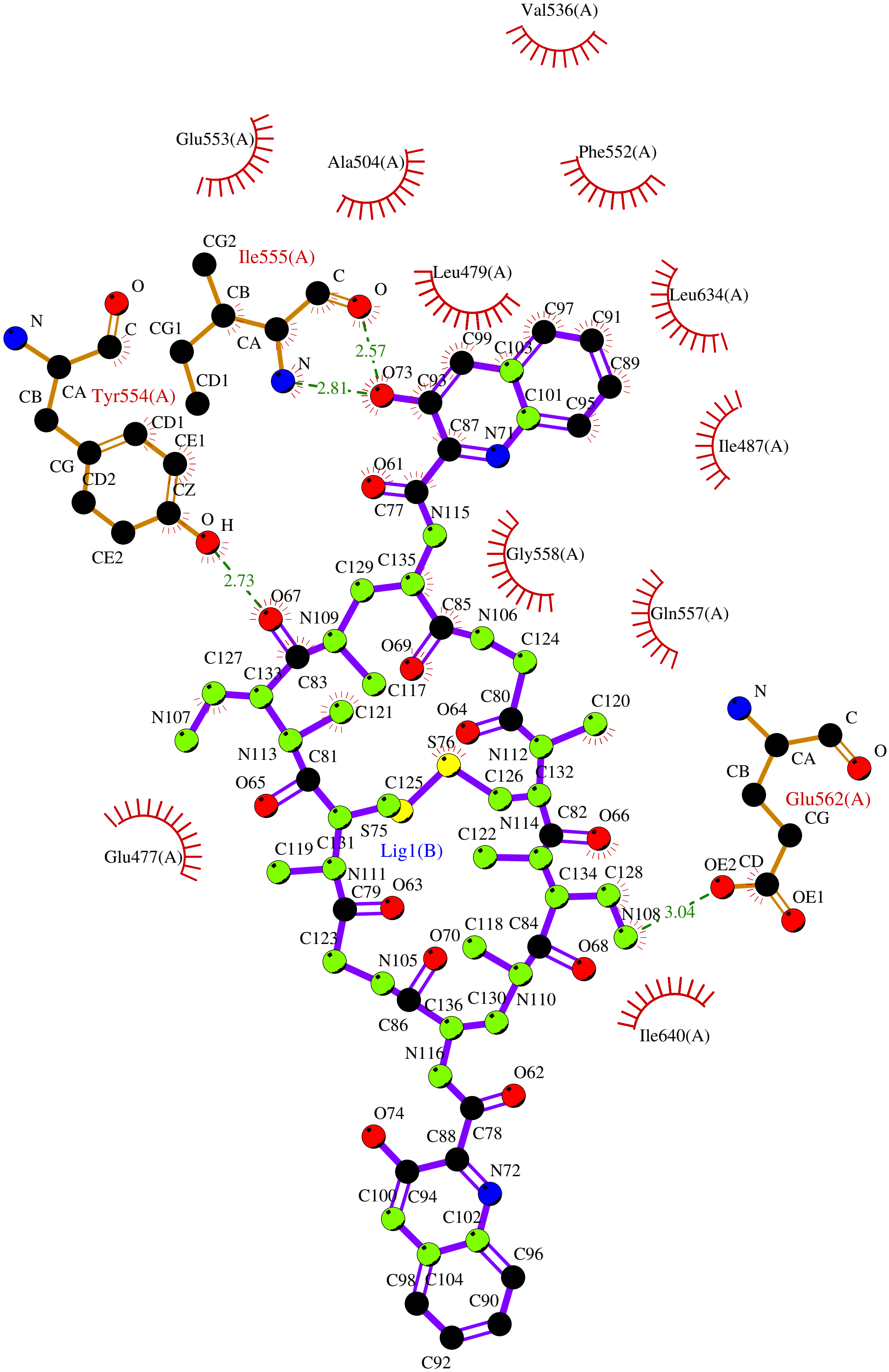



Green dashed: HBPLUS H-bond (angstrom). Red spokes: native type-1 contact.

Selected seed17 structure; source index and scientific limitations precede the atlas.

### 12 Controlled comparison of stereochemical preservation

We compared Baseline B with D2 for PV-ENT-003, -005 and -008 at seeds 17, 29 and 43 on ROR1 Q01973 residues 473–746. Each matched pair used the same ligand, protein sequence, alignment, model weights and sampling settings (Section 2; Supplementary Table 3). Both arms retained molecular-weight correction and structure-stage potentials. Only D2 combined affinity-stage physical guidance with identity-bound remapping after cropping. Each run yielded five internal affinity samples, one of which was selected using the same rule in both arms.

We checked source-defined tetrahedral and double-bond stereochemistry, connectivity, gross covalent geometry and correspondence with both affinity-head inputs. We selected the sample with the maximum iPTM before assessing its stereochemistry, without reselection by potency. In PV-ENT-008 (Figure 3, panel B), source atoms 11–14 (zero-based) define the C–N=N–C fragment; atoms 12 and 13 form the Z bond. The predicted samples are shown in orthogonal projection without repositioning atoms. Both selected samples retained a separate source-defined E azo bond.

All 18 runs produced selected coordinates matching both affinity-head inputs, and all selected structures passed the gross-geometry checks. Among the 90 internal samples, none had a gross bond-length outlier. The combined geometry/degeneracy check classified 89 as PASS and one as UNRESOLVED. Baseline B sample 2 for PV-ENT-005 at seed 43 had unresolved C=N stereochemistry and independently confirmed tetrahedral mismatches. The mismatches determined its stereochemical failure. Selected-sample stereochemistry was preserved in 0/9 Baseline B runs and 9/9 D2 runs, and in 1/45 and 45/45 internal samples, respectively. Across matched cases, the ratio of D2 to Baseline B predicted $IC_{50}$ ranged from 0.949 to 1.078. Supplementary Data give the paired predictions, binding probabilities, selected indices and individual sample classifications.

Thus, similar numerical outputs could accompany different stereochemistry. Baseline B values serve only as numerical diagnostics because none of its selected structures preserved all defined stereochemical elements. The comparison tested guidance and remapping together, not their individual contributions or experimental affinity accuracy. PV-ENT-003, -005 and -008 had 60, 59 and 62 heavy atoms, respectively, exceeding the reported training maximum of 56. Internal samples are correlated model outputs. We analyzed the nine matched cases separately from the earlier 12-run observational pilot (Section 2).

**A · Per-run stereochemical qualification**

| PV-ENT / seed | Selected stereo | | Internal stereo pass | |
|---|---|---|---|---|
| | Baseline B | D2 | Baseline B | D2 |
| 003 / 17 | **FAIL** | **PASS** | **0/5** | **5/5** |
| 003 / 29 | **FAIL** | **PASS** | **0/5** | **5/5** |
| 003 / 43 | **FAIL** | **PASS** | **0/5** | **5/5** |
| 005 / 17 | **FAIL** | **PASS** | **0/5** | **5/5** |
| 005 / 29 | **FAIL** | **PASS** | **1/5** | **5/5** |
| 005 / 43 | **FAIL** | **PASS** | **0/5** | **5/5** |
| 008 / 17 | **FAIL** | **PASS** | **0/5** | **5/5** |
| 008 / 29 | **FAIL** | **PASS** | **0/5** | **5/5** |
| 008 / 43 | **FAIL** | **PASS** | **0/5** | **5/5** |

**B · Diagnostic IC50 ratios**

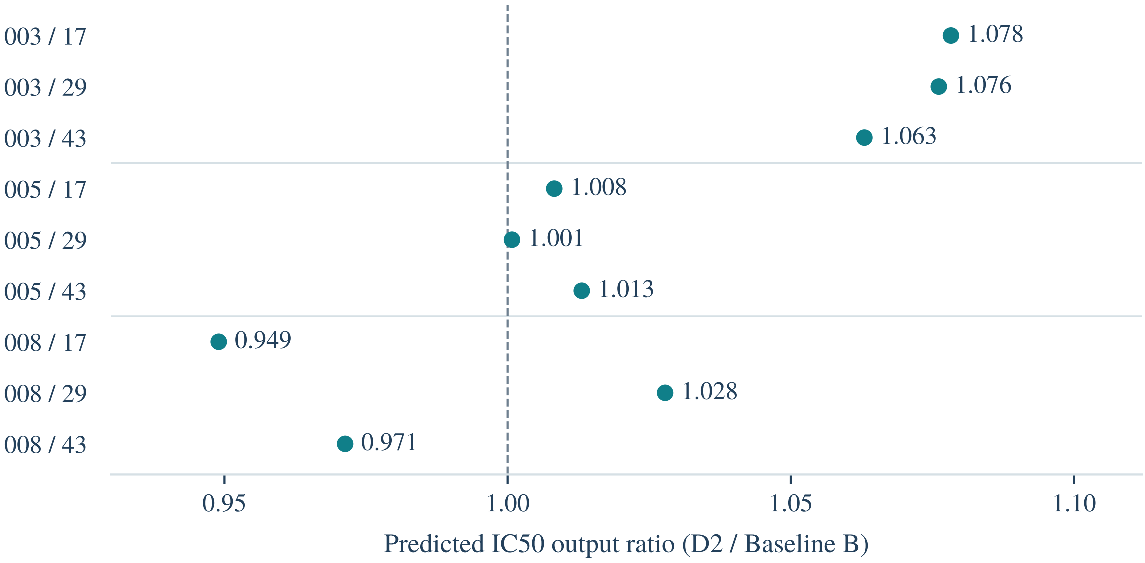



**Supplementary Fig. 11: Stereochemical preservation and numerical agreement across nine matched cases.** **A**, selected-sample outcomes and internal-sample counts for three compounds at seeds 17, 29 and 43. Stereochemistry was preserved in 0/9 Baseline B and 9/9 D2 selected samples, and in 1/45 and 45/45 internal samples, respectively. **B**, ratios of D2 to Baseline B predicted $IC_{50}$; a ratio of 1 denotes no numerical change. Baseline B values are diagnostic because its selected structures failed stereochemical qualification.

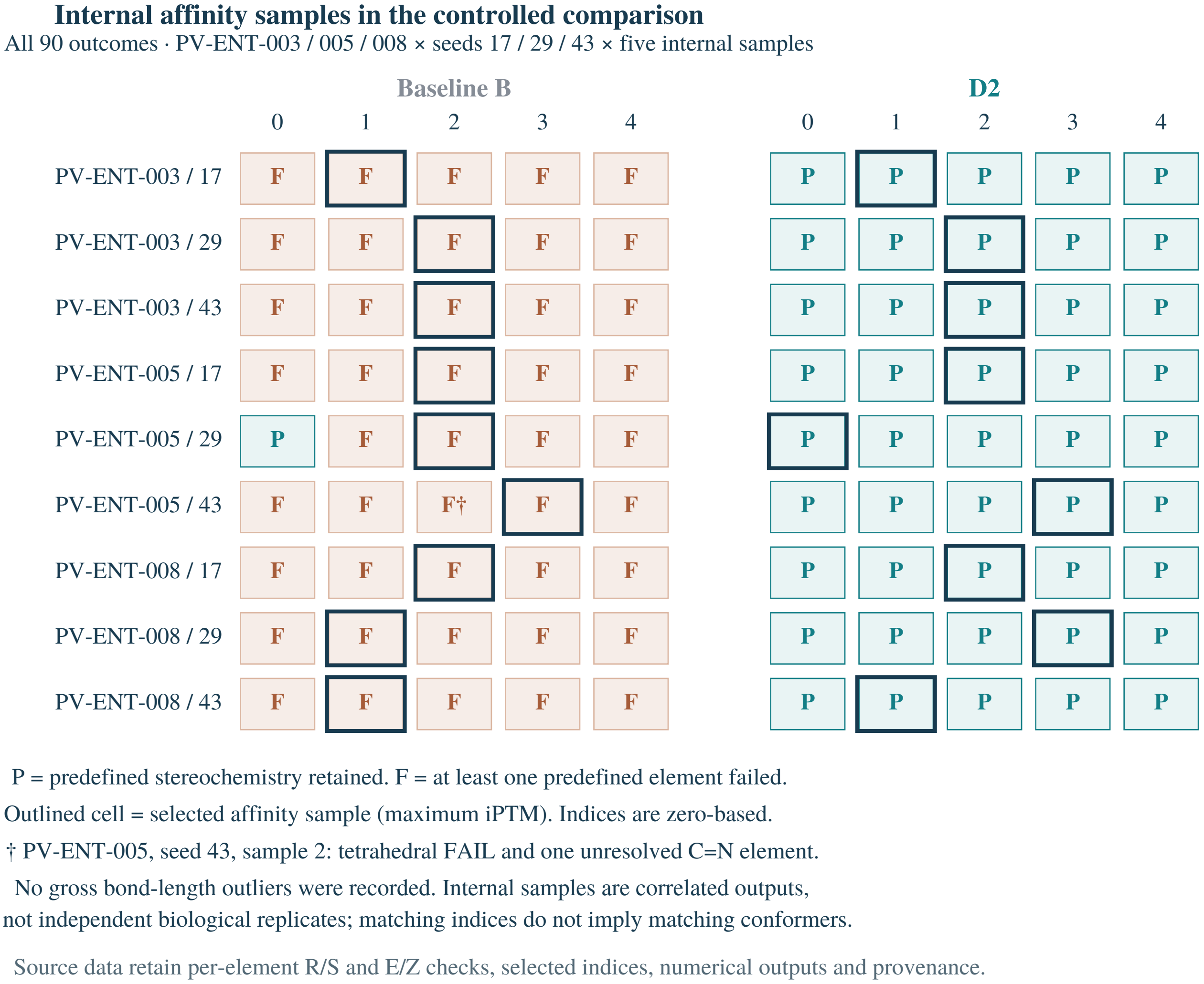

**Internal affinity samples in the controlled comparison**

All 90 outcomes · PV-ENT-003 / 005 / 008 × seeds 17 / 29 / 43 × five internal samples

| | Baseline B | | | | | D2 | | | | |
|---|---|---|---|---|---|---|---|---|---|---|
| | 0 | 1 | 2 | 3 | 4 | 0 | 1 | 2 | 3 | 4 |
| PV-ENT-003 / 17 | F | F | F | F | F | P | P | P | P | P |
| PV-ENT-003 / 29 | F | F | F | F | F | P | P | P | P | P |
| PV-ENT-003 / 43 | F | F | F | F | F | P | P | P | P | P |
| PV-ENT-005 / 17 | F | F | F | F | F | P | P | P | P | P |
| PV-ENT-005 / 29 | P | F | F | F | F | P | P | P | P | P |
| PV-ENT-005 / 43 | F | F | F† | F | F | P | P | P | P | P |
| PV-ENT-008 / 17 | F | F | F | F | F | P | P | P | P | P |
| PV-ENT-008 / 29 | F | F | F | F | F | P | P | P | P | P |
| PV-ENT-008 / 43 | F | F | F | F | F | P | P | P | P | P |

P = predefined stereochemistry retained. F = at least one predefined element failed.

Outlined cell = selected affinity sample (maximum iPTM). Indices are zero-based.

† PV-ENT-005, seed 43, sample 2: tetrahedral FAIL and one unresolved C=N element.

No gross bond-length outliers were recorded. Internal samples are correlated outputs, not independent biological replicates; matching indices do not imply matching conformers.

Source data retain per-element R/S and E/Z checks, selected indices, numerical outputs and provenance.

**Supplementary Fig. 12: Stereochemistry in all 90 internal affinity samples.** Each row is one compound–seed pair, with five samples per protocol. P, all source-defined stereochemical elements preserved; F, at least one confirmed mismatch. Outlines mark maximum-iPTM selections. Baseline B preserved all defined elements in 1/45 samples; D2 did so in 45/45. The dagger marks Baseline B sample 2 for PV-ENT-005 at seed 43: confirmed tetrahedral mismatches gave F, whereas a separate C=N element remained unresolved. No sample had a gross bond-length outlier, but the combined geometry/degeneracy classification remained UNRESOLVED for the daggered sample.

### 13 Effect of residue-contact criteria on candidate retention

We asked whether selecting compounds by predicted potency alone would recover Current4 (Figure 2, panel D). The comparison used the same 16 primary-eligible candidates in each arm. All 18 candidates had three-seed pseudokinase-domain predictions (seeds 17, 29 and 43). Candidates 015 and 016 had conditional evidence and were analyzed separately; neither was reclassified as having failed the initial quality checks.

Arm A selected the four lowest median predicted $IC_{50}$ values. Arm B retained the eligibility and potency requirements but removed both structural criteria. Arm C applied all three thresholds: median predicted $IC_{50} < 100$ nM, best-reference $J_{\text{RES}} \geq 0.50$ and at least six of seven shared anchors. $J_{\text{INT}}$, physicochemical descriptors and ADMET predictions were annotations, not selection criteria. Missing contact values were not treated as zero.

The full rule retained 004, 008, 012 and 013; the potency-only Top4 comprised 001, 008, 009 and 018. Removing $J_{\text{RES}}$ alone added 010, whereas removing the anchor requirement alone left membership unchanged. Without either structural criterion all 16 eligible compounds were retained, with no further ranking (Supplementary Fig. 13; Supplementary Table 16). These comparisons measure dependence of candidate membership on the rules, not enrichment for experimental activity. The 70 scenarios in Supplementary Data vary thresholds and eligibility. They differ from the 30 fixed-threshold scenarios in Section 6 and the relaxed $J_{\text{RES}}$ thresholds in Supplementary Fig. 5.

### 14 SynCraft molecular editing and structure registration

We used the four Current4 parents to ask how specific structural edits changed molecular properties and predicted ROR1 engagement (Figure 5). SynCraft proposed edits from atom-mapped parent SMILES, editing objectives and public examples; it received neither ROR1 coordinates nor residue contacts. We evaluated the proposed products independently against ROR1 after reconstructing their chemical structures.

**Editing and reconstruction settings.** We used SynCraft-Core in Standard mode[19,20], commit `557703e110b26a354afed2955ded5217837f6692`, with `deepseek-v4-pro`. The model received two (k2) or five (k5) retrieved examples, selected using radius-two, 2,048-bit Morgan fingerprints. The p1 and p2 proposals were independent calls starting from the same parent, not successive edits. All four parents had two k2 calls; 008 and 012 also had two k5 calls each. Each call requested one product and at most eight operations, excluding the stop instruction. Reasoning was set to high with thinking enabled, a 32,768-token limit and no explicit temperature. Ten of twelve proposals yielded chemically valid graphs, representing eight distinct derivatives.

Atom and bond instructions were applied deterministically. The reconstruction restored defined stereochemistry in unchanged neighborhoods and rejected invalid operations. Supplementary Fig. 14 and Supplementary Table 12 identify all eight registered products; Supplementary Data give their full isomeric SMILES, InChIKeys and atom-mapped edits.

#### 14.1 Chemical identity and stereochemical scope

We distinguished stereochemical elements retained after editing from those removed with the edited group. The 008 derivatives retained the source-defined azo configurations. In contrast, deleting both azo linkages in 004-k2p1 removed the two defined azo elements, a departure from the requested preservation constraint. We retained the product under its actual graph. The 004 and 013 families have tetrahedral centers that the source does not specify. A configuration realized in a predicted pose was not assigned to the registered molecule.

Six derivatives underwent the initial D2 reassessment; the later batch comprised 004-k2p2 and 008-k5p2 (Section 16).

### 15 Physicochemical properties and predicted ADMET profiles

We compared each derivative with its own parent, using 19h/LDR102 and 24d as chemical references (Figure 6). The broader distribution comprises the original 18 candidates and eight derivatives; the focused comparison comprises four parents, eight derivatives and two references. The eight edits therefore do not represent eight independent parent scaffolds.

**Descriptors, model versions and inputs.** The initial screening descriptors (Section 5) and the uniform 26-entity descriptor table used RDKit 2026.03.4[6]. The focused 14-entity descriptor comparison used RDKit 2025.09.5[21]. For the 12 shared parents and derivatives, molecular weight (MW), cLogP, topological polar surface area (TPSA), QED and synthetic accessibility (SA) scores agreed between the two tables to within $10^{-9}$. The comparable SA score for 008 is 3.948; a separate historical implementation gave 4.916 and was not pooled. PAINS and Brenk counts denote structural alerts[11,12].

The ADMET-AI method paper describes v1[22]; predictions here used the v2 models[23]. We used ADMET-AI 2.0.1, Chemprop 2.2.2, RDKit 2025.09.5 and PyTorch 2.10.0 (CPU). The same ten packaged model checkpoints were used for the 26-entity predictions and the two additional references. The inputs retained the registered molecular graphs; there was no additional neutralization, tautomer replacement or stereoisomer enumeration. The later ADMET analysis added endpoints, including hERG and DILI, to the screening-stage descriptor assessment.

**Property changes and endpoint interpretation.** All eight derivatives had lower MW than their respective parents, but cLogP decreased in only six. For example, cLogP increased by 1.3273 for 012-k5p1. QED and SA changed little for 013-k2p2 (Supplementary Fig. 15; Supplementary Table 13). Supplementary Table 13 reports descriptors and structural alerts; Supplementary Fig. 17 displays ten selected ADMET endpoints, and Supplementary Data contain all 41.

Of 574 endpoint values for the 14 entities, 549 fell within the recorded numerical ranges. The 25 out-of-range values comprised nine plasma protein binding, ten steady-state volume of distribution (VDss) and six hepatocyte clearance estimates. We retained the raw values and their flags but excluded them from comparisons of the affected endpoint. Applicability to these compounds remains unknown. The bundled metadata report negative $R^2$ for VDss and half-life and weak CYP2C9-substrate discrimination; their correspondence to the installed v2 checkpoints is unverified. Each endpoint was interpreted on its own scale. For example, DILI outputs ranged from 0.99212 to 0.999998, offering little separation and no calibrated estimate of clinical risk. We did not construct a composite ADMET score.

### 16 D2 reassessment of predicted potency and residue contacts

**Historical six-derivative comparison.** We assessed the first six derivatives against the full ROR1 pseudokinase-domain input (Q01973, residues 473–746) using the D2 settings in Supplementary Table 3. Seeds 17, 29 and 43 yielded 18 predictions, each with five internal affinity samples. These 90 samples are distinct from the 90 in the matched Baseline B–D2 ablation (Section 12). Maximum iPTM determined the selected sample. Neither predicted potency nor a subsequent quality check was used to reselect it. All 90 derivative samples passed the specified geometry and stereochemistry checks. Selected derivative coordinates were matched to the affinity-head inputs; historical parent correspondence relies on the original trace records rather than newly recovered coordinate arrays.

Two of the six derivatives had lower median predicted $IC_{50}$ than their parents. Ratios of derivative to parent three-seed medians were 0.182 (004-k2p1), 3.014 (008-k2p1), 2.518 (008-k2p2), 2.356 (012-k2p1), 1.080 (012-k5p1) and 0.618 (013-k2p2). Seed variation was especially clear for 012-k5p1: predicted $IC_{50}$ was 8.485 nM at seed 17, compared with 1.607 and 1.484 nM at seeds 29 and 43. Median model binding probability decreased in five comparisons. Five derivatives exceeded the reported 56-heavy-atom training maximum; 008-k2p1 lay at that boundary.

We compared PLIP contacts in the selected affinity coordinates using the registered ligand bond graphs and canonical protein residue numbering[5]. Contact detection used PLIP 3.0.0 with Open Babel 3.1.0. Each anchor counted once per seed if any PLIP interaction involved that residue; consensus required at least two of three seeds. Residues outside shared coverage were not scored as lost. In the order listed above, parent and derivative anchor counts were 6/4, 7/5, 7/5, 6/6, 6/3 and 7/6 (Supplementary Fig. 16). The original parent counts for 004 and 013 are descriptive aggregates: seeds realized different configurations at source-unspecified centers. Thus, 012-k2p1 retained the parental anchor count despite a higher predicted $IC_{50}$. The six paired contact results are reported separately from the later batch (Supplementary Table 14; Figure 5).

**Later two-derivative comparison.** We assessed 004-k2p2 and 008-k5p2 separately with the same Boltz-2/D2 core, model weights, ROR1 sequence, MSA, seeds and sampling settings. All six selected coordinates matched their affinity-head inputs, and all 30 internal samples passed the specified checks. The full input contained 274 residues, but the selected affinity representations contained 197/198/198 residues for 004-k2p2 and 192/192/191 for 008-k5p2, in seed order.

For 004-k2p2, input atoms 17 and 33 (zero-based) had R/S configurations in seeds 17 and 29 but S/S in seed 43. The source does not specify these centers. Its median predicted $IC_{50}$ of 15.972 nM (0.478 times the parent median) combines different realized stereoisomers. Median binding probability and selected iPTM were 0.1173 and 0.7206, respectively. The original extension report used ligand connectivity inferred from PDB coordinates and selected seven residues separately by parent interaction frequency. Those observations are not equivalent to measurements at the seven predefined anchors using the registered bond graph. We therefore did not pool the 004-k2p2 contact frequencies; reference $J_{\mathrm{RES}}$ remains unresolved, not zero.

For 008-k5p2, four Cl-to-F substitutions preserved the defined E/Z elements. Its median predicted $IC_{50}$ was 2.777 nM (2.884 times the parent median), with median binding probability 0.0427 and selected iPTM 0.7445. A subsequent analysis used the registered ligand bond graph and the same PLIP settings as the historical six. LYS506, GLU523, LEU526, PHE552, ILE555, ASP633 and LEU634 were detected in 2, 2, 2, 3, 2, 3 and 2 seeds, respectively. All seven thus met the two-of-three criterion (Figure 5, panel D).

A separate analysis of 008-k5p2 compared consensus residue sets only within positions present in all six crops for each pair. $J_{\mathrm{RES}}$ was 13/15 (0.867) against parent 008, 8/16 (0.500) against 19h and 8/15 (0.533) against 24d, across 175, 172 and 175 commonly evaluable residues, respectively. The corresponding $J_{\mathrm{INT}}$ values were 0.722, 0.400 and 0.400. These pair-specific estimates are not pooled with the historical six in Supplementary Fig. 16; seven-anchor coverage alone cannot establish whole-contact-set similarity.

### 17 O39 in the matched Ar–H and Ar–OH derivatives

008-k2p1 (Ar–H) and 008-k2p2 (Ar–OH) share 56 heavy atoms and both defined azo E/Z elements. The Ar–OH analogue has O39 attached to C38; Ar–H lacks O39. This pair provides the direct hydroxyl comparison. Parent 008 supplies context but differs at more than O39 (Supplementary Fig. 18; Supplementary Table 15).

Only seed 29 yielded a PLIP contact involving O39 (D2 atom O47). PLIP assigned O39 as donor and LYS506 NZ as acceptor: donor–acceptor distance 3.68 Å, hydrogen–acceptor distance 2.89 Å and donor angle $142.73^\circ$. The input did not establish lysine protonation, leaving that assignment uncertain. In this same seed the nearest protein atom to O39 was GLU523 OE1 (2.72 Å), not the putative hydrogen-bond partner. At seeds 17 and 43, the nearest atoms were VAL536 CB (3.17 Å) and SER632 CA (3.21 Å), with no O39-associated PLIP event.

The median predicted $IC_{50}$ was 2.425 nM for Ar–OH and 2.902 nM for Ar–H. Ar–OH had the lower value at seeds 29 and 43 but not at seed 17. It also had lower cLogP, higher TPSA, lower QED and lower predicted PAMPA probability. Testing this pair could distinguish a net hydroxyl-substitution effect; the predicted poses and uncertain protonation leave the specific contribution of O39 to binding inconclusive.

### 18 N50 and S24 perturbations in a separate matched series

We compared N50-Me and S24-CO with a separately modeled 008 parent. These controlled edits are not members of the eight-derivative SynCraft set. Seeds 17, 29 and 43 yielded nine selected structures and 45 internal affinity samples for the three entities. All passed the specified checks and the same selected-affinity PLIP analysis was applied. The median predicted $IC_{50}$ for the controlled parent was 0.958 nM; the historical parent for the SynCraft series was 0.963 nM (Supplementary Table 14).

Methylating N50 changed detection of the N50–GLU523 hydrogen bond from three seeds to none. The median of the three matched-seed derivative/parent predicted $IC_{50}$ ratios was 1.63 (Supplementary Fig. 19; Supplementary Table 15). Methylation also changes steric bulk and local conformation, so the calculation does not isolate the energetic cost of losing that contact.

In S24-CO, a carbonyl replaced the sulfonamide-region group. The parent sulfonyl oxygens were O25 and O26; the replacement has carbonyl O25 and no O26. An oxygen-acceptor contact with ILE555 remained detectable in all three seeds. The median matched-seed predicted $IC_{50}$ ratio was 0.80, accompanied by higher cLogP, lower predicted solubility and higher Ames and hERG scores. The smaller ratio therefore cannot be attributed to deletion of the ILE555 contact. For both edits, binding probability increased in all three matched seeds, whereas selected iPTM increased in one and decreased in two.

**Compounds nominated for experimental evaluation.** Six compounds were nominated for subsequent experimental evaluation: parents 008 and 012, and derivatives 008-k2p1, 008-k2p2, 008-k5p2 and 012-k2p1 (Figure 6, panel D). Parent 008 anchors the Ar–H/Ar–OH comparison and the separate four-Cl-to-F substitution. Parent 012 and its furan-deletion derivative provide a second series in which lower cLogP and preserved anchor count accompanied higher predicted $IC_{50}$. The set was chosen for these chemical contrasts rather than by ranking predicted potency. Neither N50-Me nor S24-CO was nominated.

### 19 Data for molecular edits, predictions and selection rules

Supplementary Tables 12–16 summarize chemical identities, descriptors, D2 predictions, local perturbations and eligibility. The accompanying `Supplementary_Data_S14_S18.xlsx` workbook retains its internal worksheet prefixes: S14 (edits and identities), S15 (properties and ADMET), S16 (historical six-derivative D2 and contacts), S17 (O39 and N50/S24) and S18 (selection rules). These sheet prefixes are not article table numbers. For the 14-entity comparison, `S15_ADMET14_raw` contains all 41 predictions, `S15_ADMET14_range_QA` gives the 574 range flags and `S15_Endpoint_metadata` defines the endpoints. The workbook index identifies the source for each sheet. The separate file `SYNCRAFT_8_DERIVATIVE_SOURCE_CROSSWALK.csv` identifies the six later D2 jobs. Section 16 gives the subsequent, independently qualified contact comparisons.

**Supplementary Table 12:** Registered SynCraft structural edits and stereochemical scope.

| Derivative | Parent | Registered change | D2 status | Source stereochemistry |
| --- | --- | --- | --- | --- |
| 004-k2p1 | 004 | Dual azo-link deletion | Three seeds | Unspecified tetrahedral elements |
| 004-k2p2 | 004 | Malonyl linker contraction | Supplementary three-seed D2 batch | Unspecified tetrahedral elements |
| 008-k2p1 | 008 | Dichloroacetate removal (Ar–H) | Three seeds | Defined elements checked |
| 008-k2p2 | 008 | Ester-to-phenol conversion (Ar–OH) | Three seeds | Defined elements checked |
| 008-k5p2 | 008 | Four Cl-to-F substitutions | Supplementary three-seed D2 batch | Defined elements checked |
| 012-k2p1 | 012 | Pendant furan removal | Three seeds | Defined elements checked |
| 012-k5p1 | 012 | Polar-linker contraction | Three seeds | Defined elements checked |
| 013-k2p2 | 013 | Cyclic enone-segment excision | Three seeds | Unspecified tetrahedral elements |

*Notes.* The identity and edit worksheets in Supplementary Data contain full isomeric SMILES, InChIKeys and atom/bond operations. 004-k2p1 lacks both original azo elements because the edit removes them. For the two later derivatives, 004-k2p2 retains unresolved tetrahedral centers and cannot be pooled across realized stereoisomers; 008-k5p2 has comparable fixed-anchor counts (Section 16).

**Supplementary Table 13:** Matched physicochemical descriptors for four parents, eight derivatives and two references.

| Entity | MW (Da) | cLogP | TPSA ($\text{Å}^2$) | QED | SA | PAINS / Brenk |
| --- | --- | --- | --- | --- | --- | --- |
| 004 | 848.9 | 4.99 | 259.7 | 0.127 | 4.506 | 1/2 |
| 008 | 959.7 | 9.54 | 248.7 | 0.040 | 3.948 | 1/3 |
| 012 | 888.0 | 3.85 | 227.0 | 0.076 | 4.010 | 0/3 |
| 013 | 974.9 | 4.05 | 338.2 | 0.092 | 5.167 | 0/2 |
| 004-k2p1 | 792.8 | 4.25 | 210.3 | 0.195 | 4.175 | 0/1 |
| 004-k2p2 | 806.8 | 5.66 | 242.7 | 0.132 | 4.414 | 1/2 |
| 008-k2p1 | 832.8 | 8.83 | 222.4 | 0.079 | 3.633 | 1/2 |
| 008-k2p2 | 848.8 | 8.53 | 242.7 | 0.068 | 3.693 | 1/2 |
| 008-k5p2 | 893.9 | 8.46 | 248.7 | 0.040 | 3.962 | 1/2 |
| 012-k2p1 | 821.9 | 2.59 | 213.9 | 0.082 | 3.871 | 0/3 |
| 012-k5p1 | 786.9 | 5.18 | 188.7 | 0.137 | 3.809 | 0/2 |
| 013-k2p2 | 878.8 | 2.92 | 321.1 | 0.094 | 5.145 | 0/2 |
| 19h | 541.6 | 6.06 | 94.1 | 0.198 | 2.978 | 0/2 |
| 24d | 596.7 | 7.55 | 103.2 | 0.178 | 2.789 | 0/0 |

*Notes.* PAINS and Brenk entries count structural alerts. The comparable SA score for 008 is 3.948; a historical implementation gave 4.916. Supplementary Fig. 17 displays ten selected ADMET endpoints. Values and validity flags for all 41 endpoints are in Supplementary Data (Section 19), not in this descriptor table.

**Supplementary Table 14:** Three-seed ROR1 predictions for parents, derivatives and references.

| Entity | $IC_{50}$ by seed (nM) | Median $IC_{50}$ | Binding p | Selected iPTM | QC scope |
|---|---|---|---|---|---|
| 004-k2p1 | 6.090/7.054/5.279 | 6.090 | 0.147 | 0.752 | Conditional |
| 008-k2p1 | 2.289/5.884/2.902 | 2.902 | 0.097 | 0.795 | Bounded QC |
| 008-k2p2 | 2.425/4.421/2.125 | 2.425 | 0.098 | 0.685 | Bounded QC |
| 012-k2p1 | 3.505/3.774/2.770 | 3.505 | 0.079 | 0.813 | Bounded QC |
| 012-k5p1 | 8.485/1.607/1.484 | 1.607 | 0.094 | 0.653 | Bounded QC |
| 013-k2p2 | 0.854/1.449/0.894 | 0.894 | 0.150 | 0.746 | Conditional |
| 004 | 33.382/24.378/35.186 | 33.382 | 0.110 | 0.622 | Conditional |
| 008 | 0.910/1.016/0.963 | 0.963 | 0.103 | 0.678 | Bounded QC |
| 012 | 1.876/1.487/1.321 | 1.487 | 0.101 | 0.801 | Bounded QC |
| 013 | 1.447/2.183/1.446 | 1.447 | 0.208 | 0.767 | Conditional |
| 19h | 12.184/7.943/18.150 | 12.184 | 0.214 | 0.861 | Bounded QC |
| 24d | 10.429/10.641/12.377 | 10.641 | 0.119 | 0.832 | Bounded QC |
| *Supplementary extension (separate batch)* | | | | | |
| 004-k2p2 | 12.272/17.453/15.972 | 15.972 | 0.117 | 0.721 | Mixed stereo; conditional |
| 008-k5p2 | 3.276/2.777/2.639 | 2.777 | 0.043 | 0.745 | Bounded QC; extension |

*Notes.* Predicted $IC_{50}$ is given in nM for seeds 17, 29 and 43. Binding p and selected iPTM are three-seed medians. Bounded QC denotes the specified identity, stereochemistry, coordinate and geometry checks. Conditional rows retain source or structural uncertainty; the parent aggregates for 004 and 013 include different realized stereoisomers. The S16 data worksheets describe the original six-derivative comparison.

*Later batch.* The 004-k2p2 median combines two realized stereoisomers; its fixed-anchor frequencies were not pooled and its reference $J_{\mathrm{RES}}$ remains unresolved. For 008-k5p2, all seven predefined anchors were detected in at least two of three seeds. Independent pairwise $J_{\mathrm{RES}}$ estimates were restricted to common crop coverage and were not pooled with the historical six (Section 16).

**Supplementary Table 15:** Local functional-group comparisons in the 008 series.

| Comparison | Predicted outcome | Contact evidence | Interpretation |
| --- | --- | --- | --- |
| O39: Ar–H vs Ar–OH | Matched-seed outputs; no isolated O39 effect established | LYS506/O39: 1/3 seeds; donor/acceptor assignment and protonation uncertain | INCONCLUSIVE |
| N50-Me | Median paired $IC_{50}$ ratio 1.63 | N50–GLU523: 3/3 to 0/3; methylation also changes sterics | Exploratory; not single-H-bond causality |
| S24-CO | Median paired $IC_{50}$ ratio 0.80 | ILE555 O-acceptor contact: 3/3 retained; carbonyl O25 remains; O26 removed | Exploratory; not interaction deletion benefit |

*Notes.* The Ar–H/Ar–OH comparison tests the net O39 substitution, not the energetic contribution of a single contact. N50-Me and S24-CO form a separate controlled series. Its parent had median predicted $IC_{50}$ 0.958 nM, compared with 0.963 nM for the historical SynCraft parent in Supplementary Table 14. The reported ratios are medians of matched-seed ratios, not ratios of marginal medians. Full seed values, atom-pair geometry and ADMET predictions are in the S17 data worksheets.

**Supplementary Table 16:** Effect of potency and residue-contact criteria on eligibility and retention.

| Candidate | Primary eligible | Median $IC_{50}$ (nM) | A: Top4 | B: No contacts | C: Full rules |
| --- | --- | --- | --- | --- | --- |
| 001 | YES | 0.017 | YES | YES | NO |
| 002 | YES | 3.077 | NO | YES | NO |
| 003 | YES | 15.807 | NO | YES | NO |
| 004 | YES | 33.382 | NO | YES | YES |
| 005 | YES | 4.274 | NO | YES | NO |
| 006 | YES | 17.595 | NO | YES | NO |
| 007 | YES | 61.059 | NO | YES | NO |
| 008 | YES | 0.963 | YES | YES | YES |
| 009 | YES | 1.313 | YES | YES | NO |
| 010 | YES | 43.815 | NO | YES | NO |
| 011 | YES | 5.980 | NO | YES | NO |
| 012 | YES | 1.487 | NO | YES | YES |
| 013 | YES | 1.447 | NO | YES | YES |
| 014 | YES | 27.057 | NO | YES | NO |
| 015 | NO | 337.225 | — | — | — |
| 016 | NO | 2.664 | — | — | — |
| 017 | YES | 3.519 | NO | YES | NO |
| 018 | YES | 0.616 | YES | YES | NO |

*Notes.* Of 18 candidates, 16 met primary eligibility. A selects the four lowest median predicted $IC_{50}$ values; B removes both contact criteria without ranking the retained compounds; C applies the full rule. A dash indicates that conditional candidates 015 and 016 were not evaluated in this cohort, not that they failed the initial quality checks. The S18 worksheets report seed-level qualification, treatment of missing values and the separate 70-scenario sensitivity analysis.

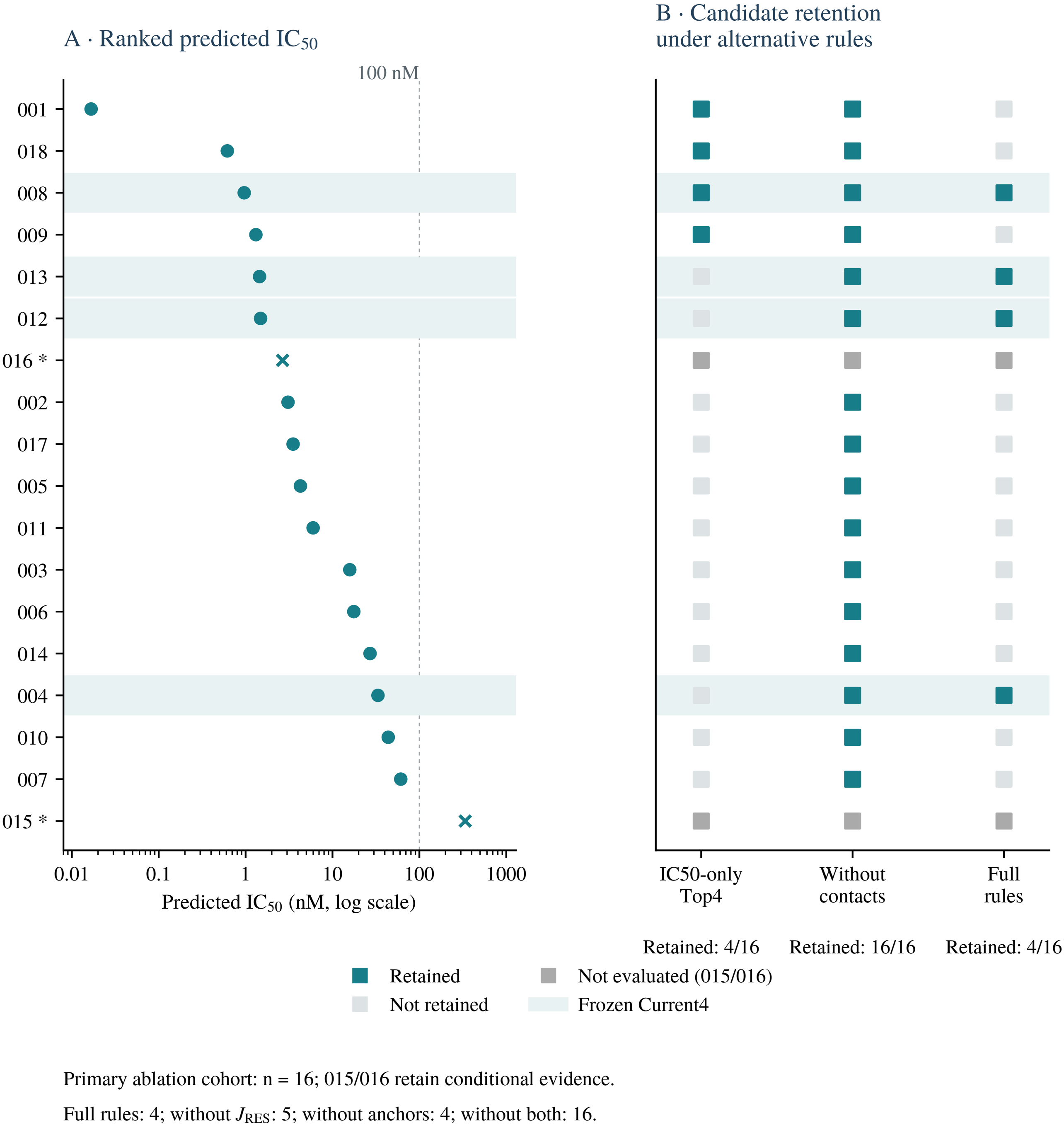



**Supplementary Fig. 13: Predicted potency and residue-contact rule ablation.** **A**, median predicted $IC_{50}$ across three seeds for each of 18 candidates (log scale). Pale teal marks Current4; the dashed line marks the 100-nM ceiling. **B**, membership under potency-only Top4 selection, removal of both contact criteria and application of all criteria. These rules retained 4, 16 and 4 of the 16 primary-eligible candidates, respectively. Teal indicates retention, light grey non-retention and dark grey exclusion from the primary cohort (015 and 016). Supplementary Table 16 identifies individual candidates.

## A 004 → 004-k2p1

**Parent**

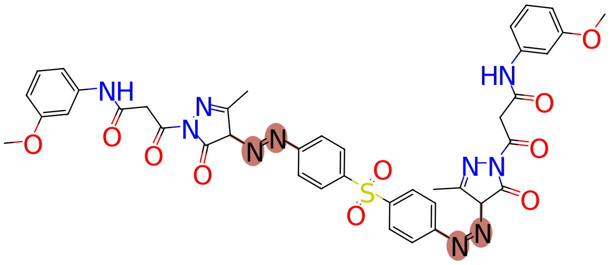


**Derivative**

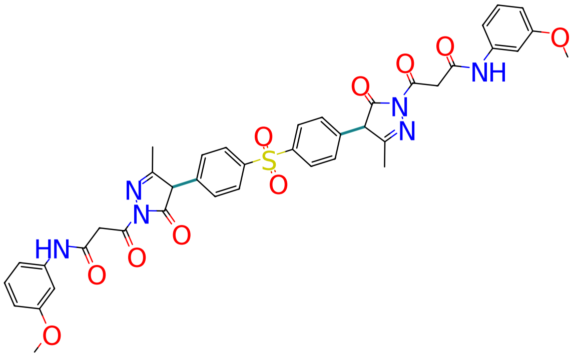


Edit: Delete N19/N20, N32/N33; add C18-C21 and C31-C34

D2: three seeds | Stereo: source-undefined tetrahedral elements

## B 004 → 004-k2p2

**Parent**

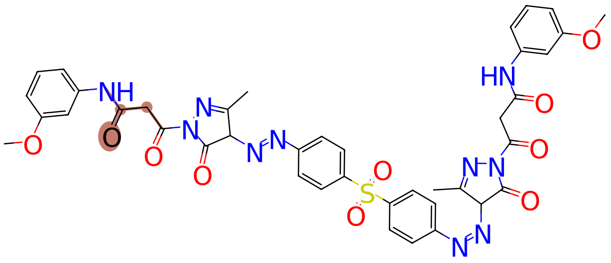


**Derivative**

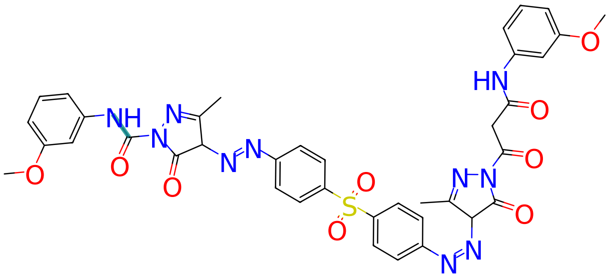


Edit: Delete C40/C41/O42; add C38-N43

D2: extension (3 seeds) | Stereo: undefined; cross-seed R/S differs

Red highlights: deletions; teal: new bonds; gold: elemental substitutions.

Edit summary: Table S12; full operations: Supplementary Data (historical S14).

**Supplementary Fig. 14: Eight registered structural edits in four parent families.** Panels A–H show the parent and derivative for each edit. Red highlights denote deleted atoms or bonds, teal denotes new bonds and gold denotes element substitutions. Red oxygen labels alone do not indicate deletion. The structures are two-dimensional depictions; panel B aligns the common scaffold. Source-unspecified tetrahedral centers remain unspecified in the 004 and 013 families. The 004-k2p1 edit removes both defined azo elements. Supplementary Table 12 describes the edits and Section 16 distinguishes the first six derivatives from the later 004-k2p2 and 008-k5p2 batch.

## C 008 → 008-k2p1

**Parent**

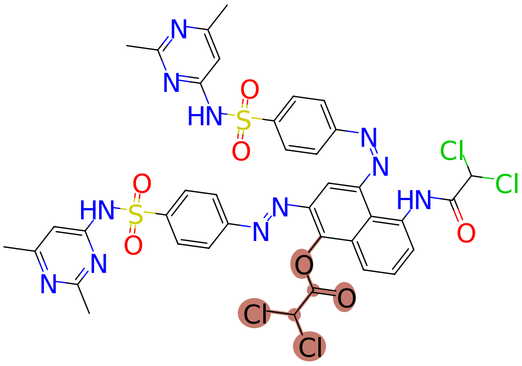


**Derivative**

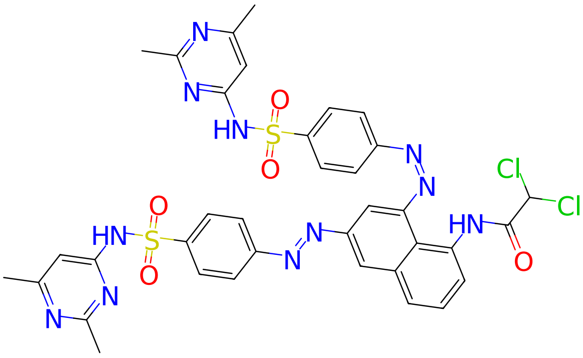


Edit: Delete O39-C40(=O41)-C42(Cl43)(Cl44); Ar-H

D2: three seeds | Stereo: defined elements checked

## D 008 → 008-k2p2

**Parent**

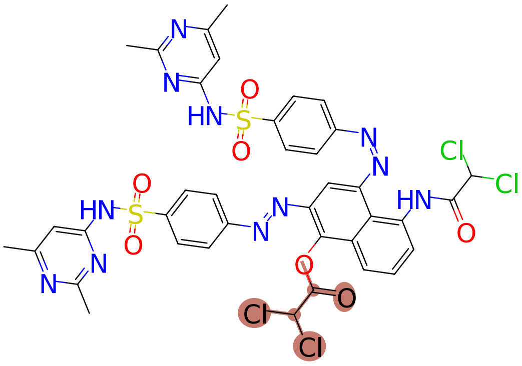


**Derivative**

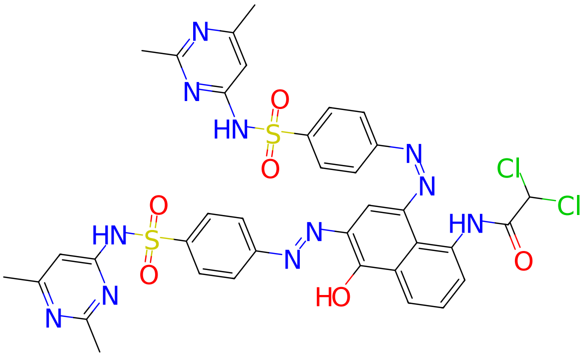


Edit: Retain O39; remove C40/O41/C42/Cl43/Cl44; Ar-OH

D2: three seeds | Stereo: defined elements checked

Red highlights: deletions; teal: new bonds; gold: elemental substitutions.
Edit summary: Table S12; full operations: Supplementary Data (historical S14).

Supplementary Fig. 14 (continued).

## E 008 → 008-k5p2

**Parent**

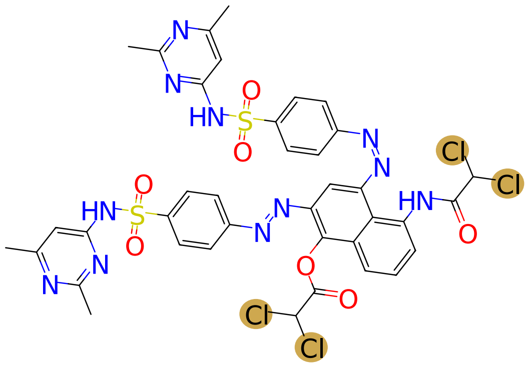


**Derivative**

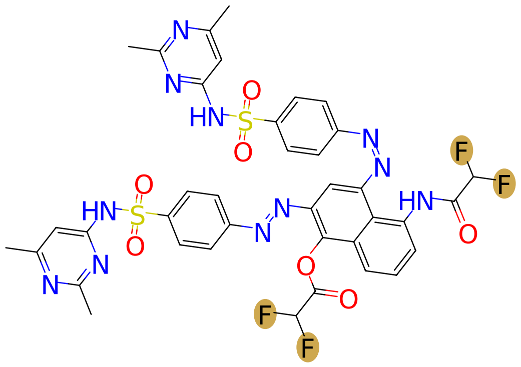


Edit: Cl43/44/54/55 to F; connectivity retained

D2: extension (3 seeds) | Stereo: defined elements checked

## F 012 → 012-k2p1

**Parent**

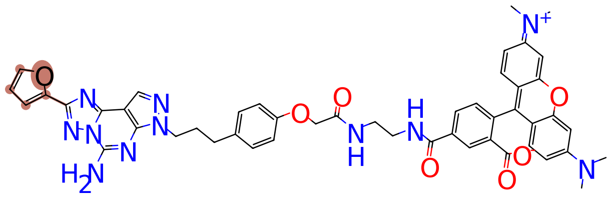


**Derivative**

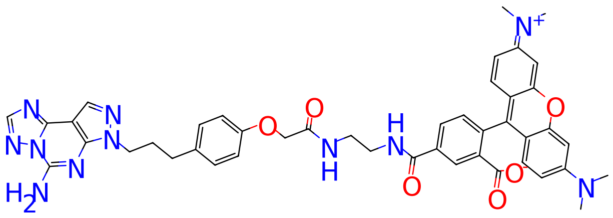


Edit: Delete pendant furan C41/C42/C43/C44/O45

D2: three seeds | Stereo: defined elements checked

Red highlights: deletions; teal: new bonds; gold: elemental substitutions.
Edit summary: Table S12; full operations: Supplementary Data (historical S14).

Supplementary Fig. 14 (continued).

## G 012 → 012-k5p1

**Parent**

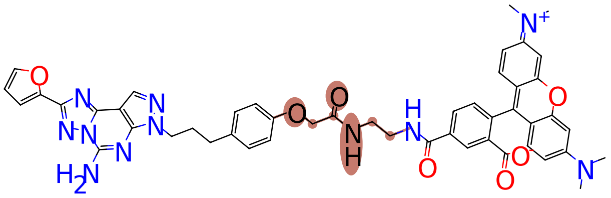

**Derivative**

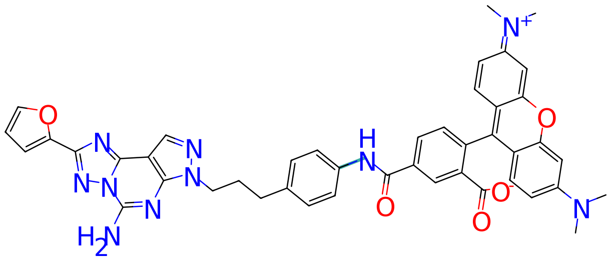

Edit: Delete C16/C17/N18/C19/O20/C21/O22; add N15-C23

D2: three seeds | Stereo: defined elements checked

## H 013 → 013-k2p2

**Parent**

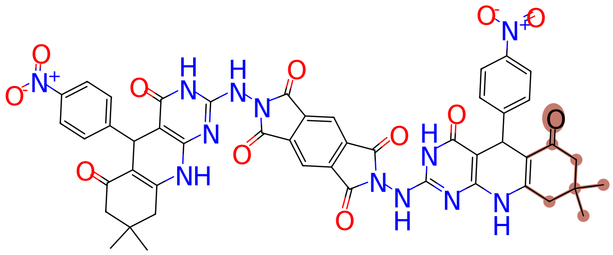

**Derivative**

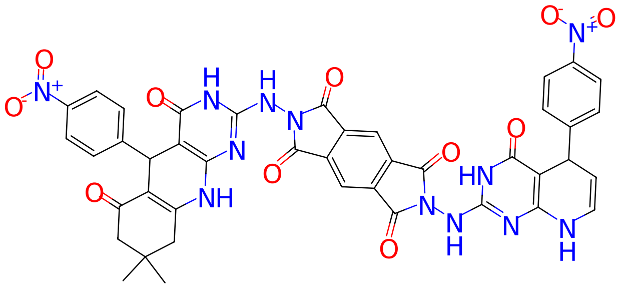

Edit: Delete C44/C45/C46/C47/C48/C49/O50; no new heavy-atom bond

D2: three seeds | Stereo: source-undefined tetrahedral elements

Red highlights: deletions; teal: new bonds; gold: elemental substitutions.
Edit summary: Table S12; full operations: Supplementary Data (historical S14).

Supplementary Fig. 14 (continued).

#### A Unified descriptor distributions

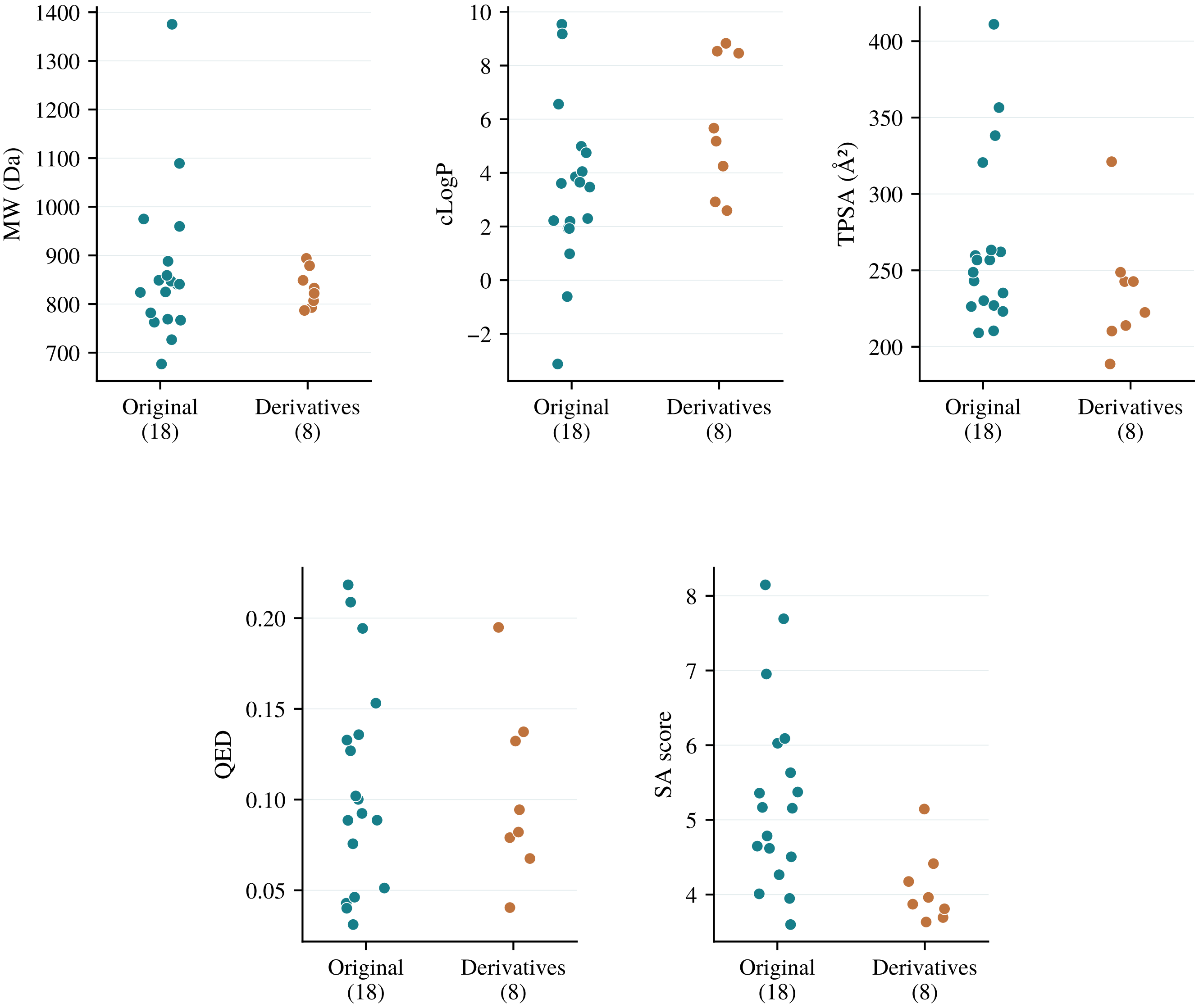


**Supplementary Fig. 15: Physicochemical distributions and matched changes after SynCraft editing.** **A**, MW, cLogP, TPSA, QED and SA score for the 18 original candidates and eight derivatives. Horizontal jitter separates points within categories. **B**, paired descriptors for each parent (teal circles) and derivative (orange squares); lines connect registered pairs. All derivatives originated from four of the 18 parents, so the comparison of the two distributions does not isolate the effect of editing.

#### B All eight parent–derivative comparisons

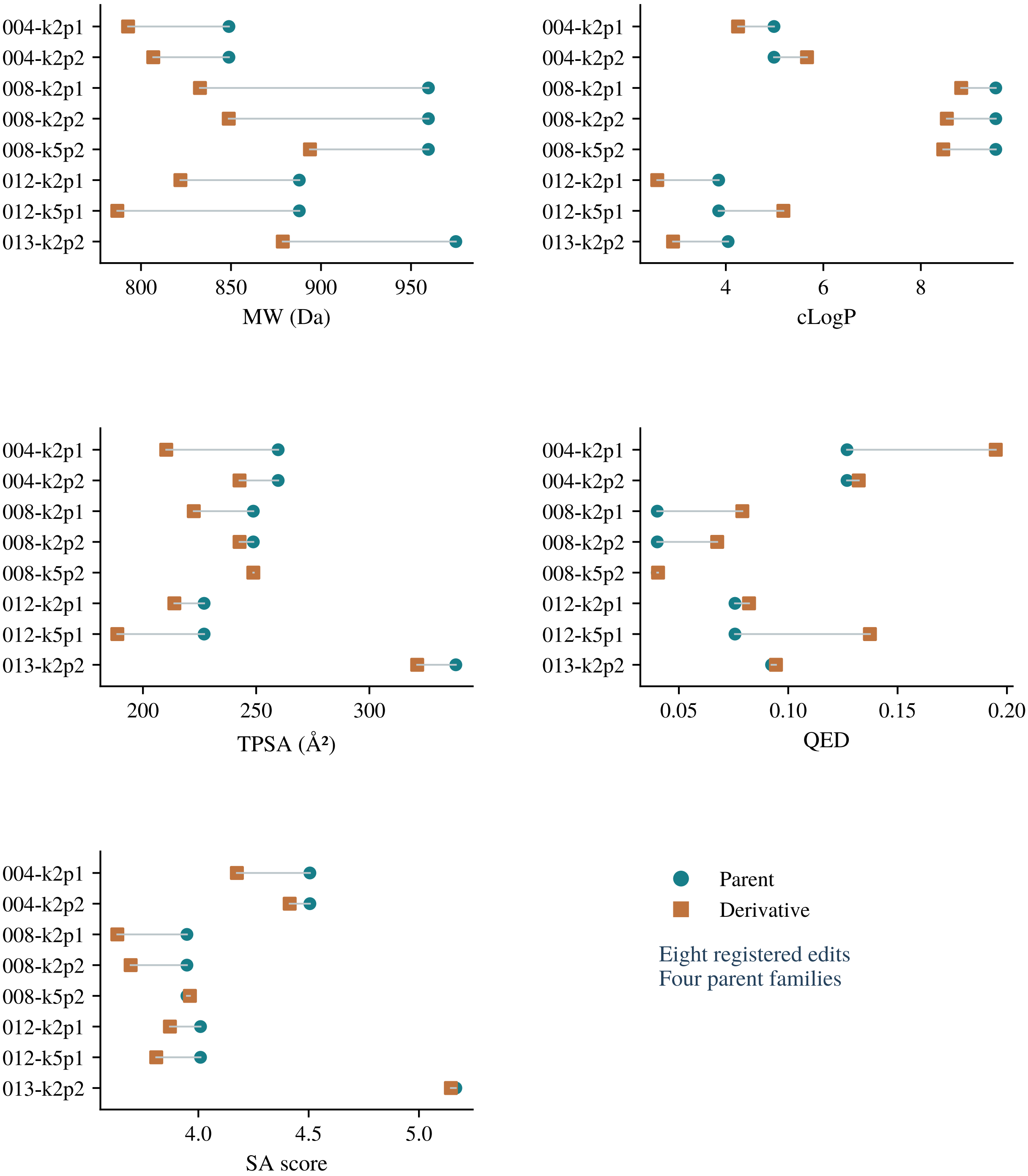


Supplementary Fig. 15 (continued).

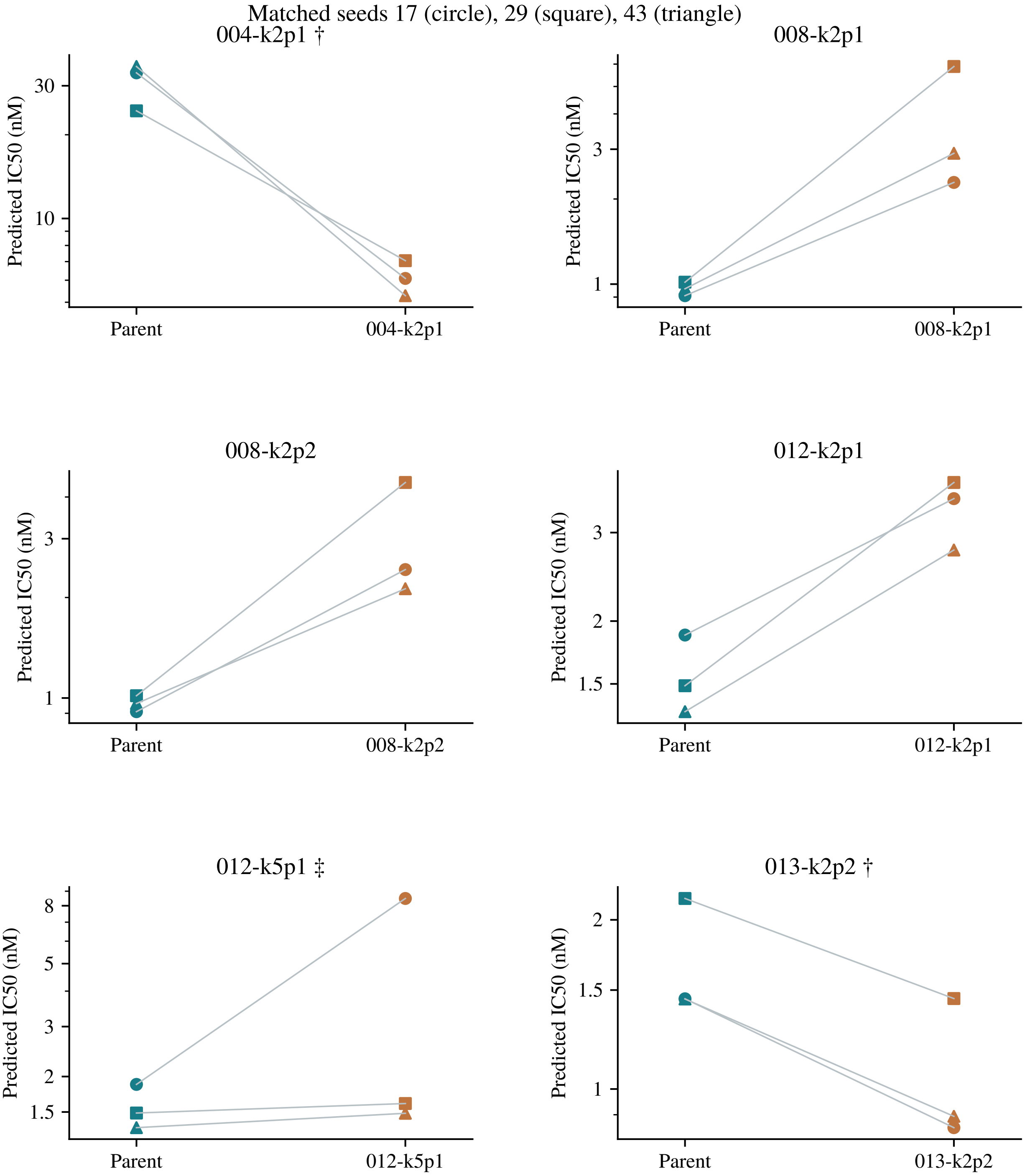



**Supplementary Fig. 16: Predicted ROR1 engagement and contacts in the historical six-derivative comparison.** The four plates show predicted $IC_{50}$, binding probability, selected iPTM and contact comparisons. Circles, squares and triangles denote seeds 17, 29 and 43; teal denotes parent and orange derivative. Daggers indicate source-unspecified stereochemistry in the 004 and 013 families; the double dagger indicates variability for 012-k5p1, including seed 17. Anchor cells count the three seeds reporting each contact. Bars distinguish shared (teal), parent-only (grey) and derivative-only (orange) consensus residues. Circles and squares in the $J_{\mathrm{RES}}$ plot denote 19h and 24d, respectively. Overlap uses only commonly evaluable positions. Supplementary Table 14 also reports the separate 004-k2p2 and 008-k5p2 numerical predictions; their contact evidence is described in Section 16.

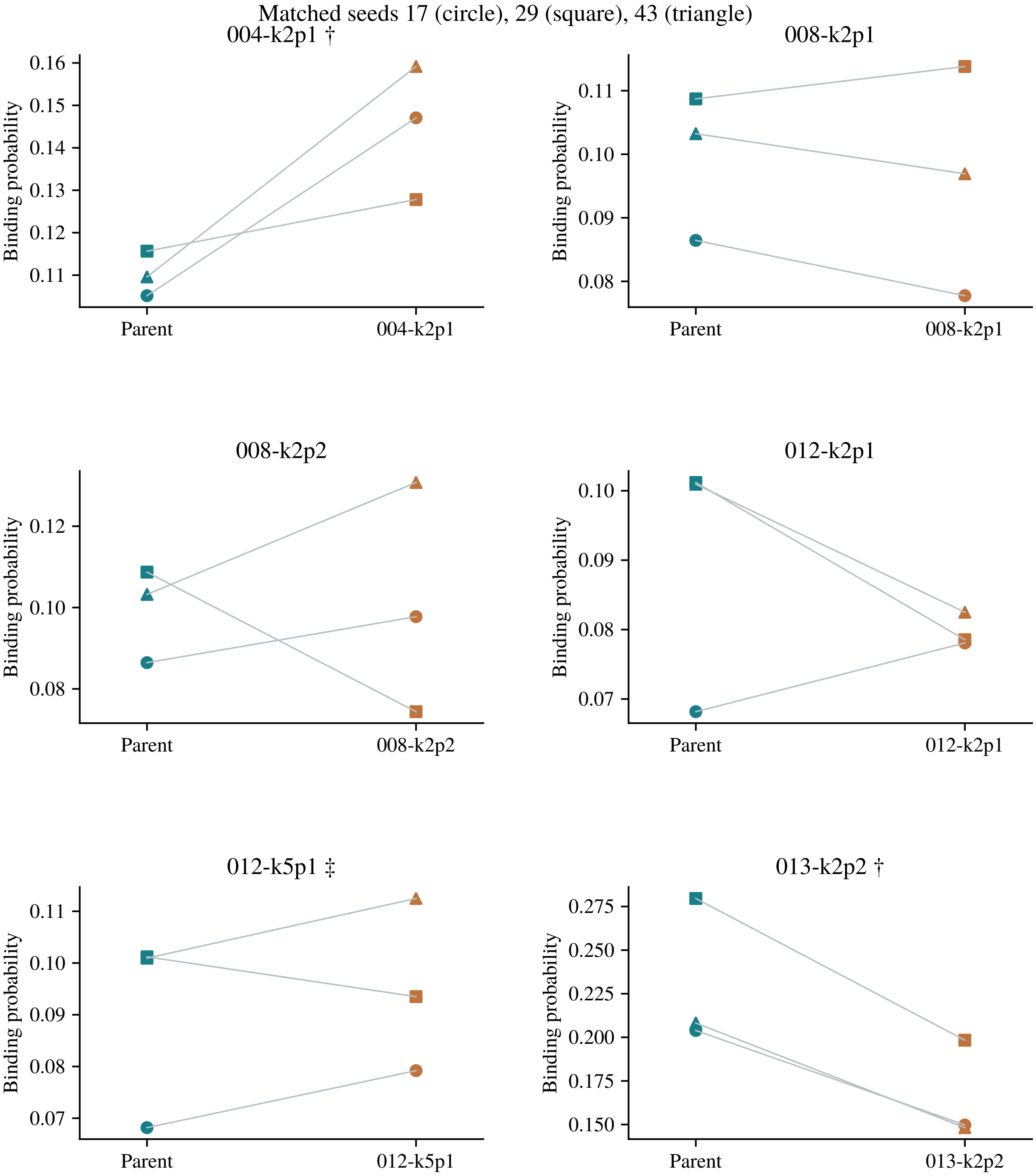



Supplementary Fig. 16 (continued).

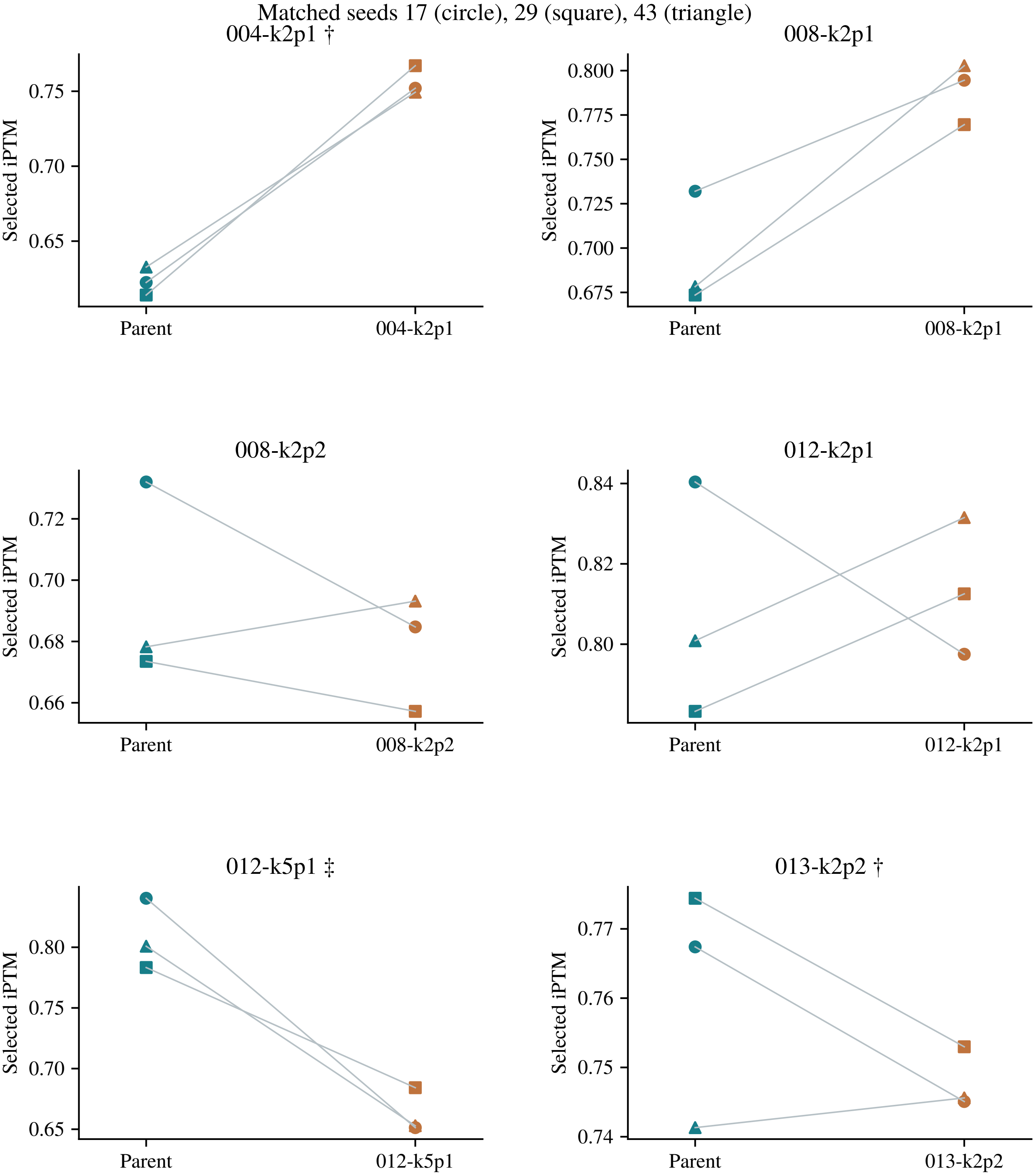


Supplementary Fig. 16 (continued).

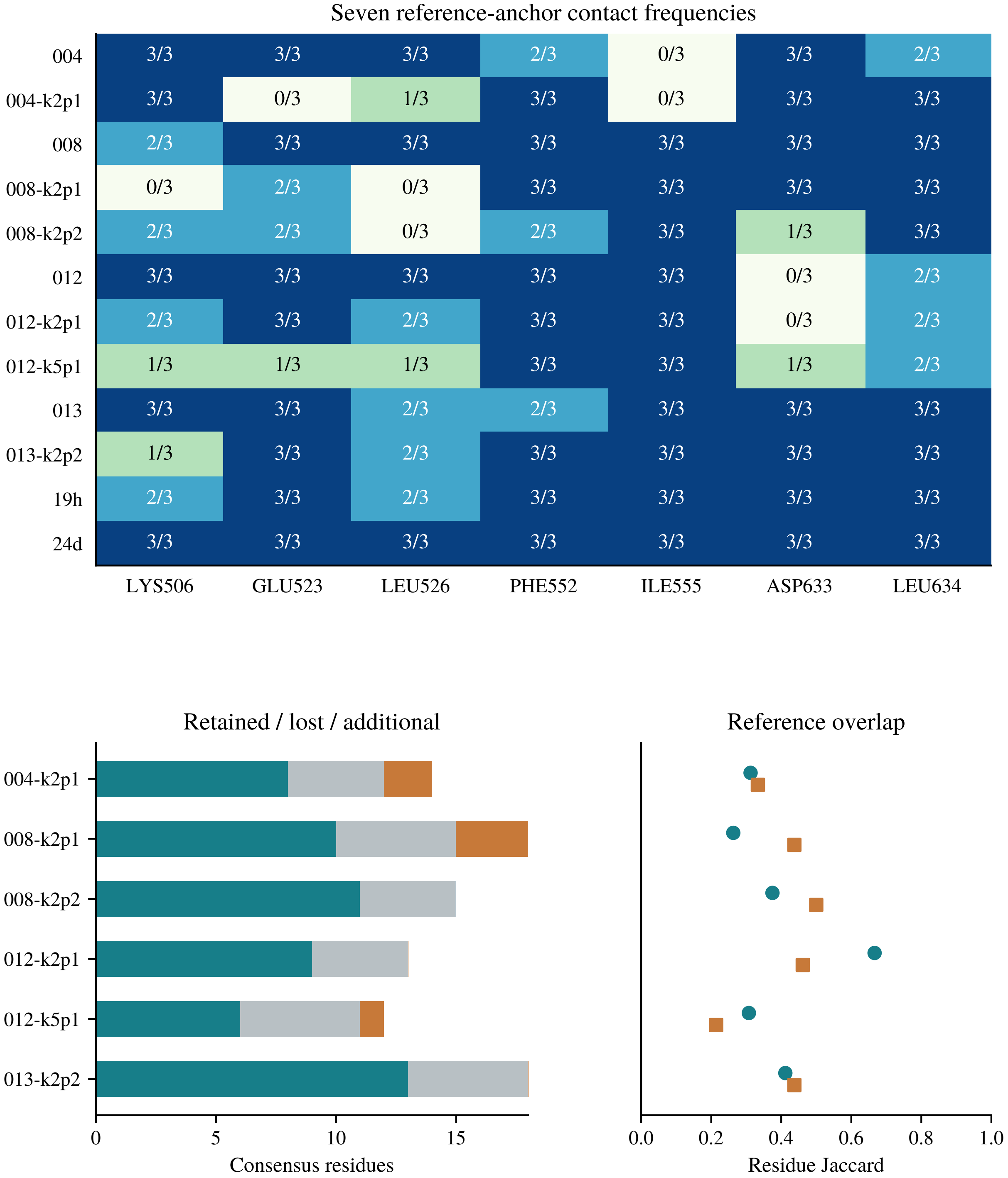



Bars: teal shared; grey parent-only; orange derivative-only.

Reference overlap: circle 19h; square 24d. Contacts do not quantify binding energy.

Supplementary Fig. 16 (continued).

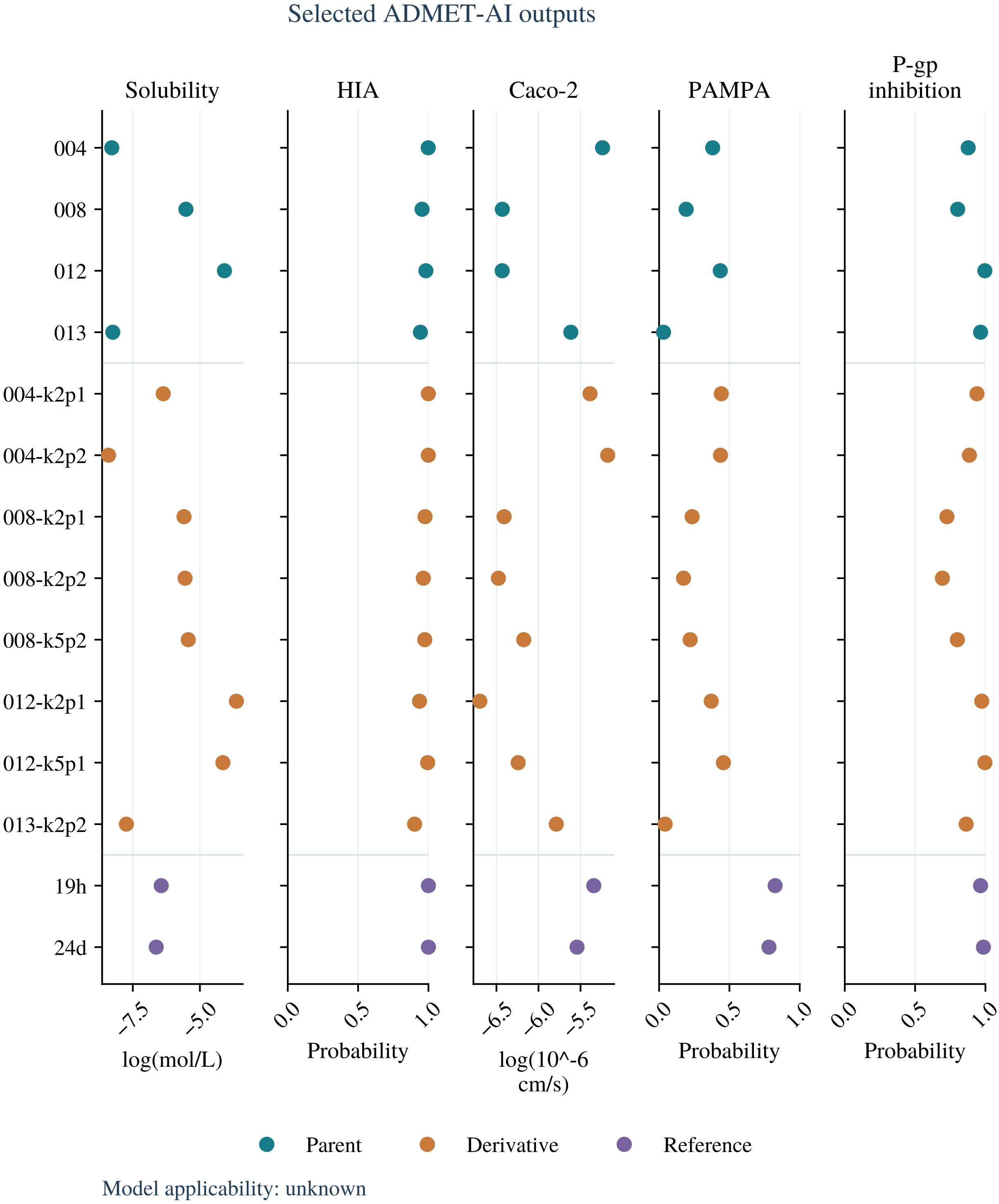



**Supplementary Fig. 17: Ten selected ADMET predictions for 14 compounds.** Teal denotes four parents, orange denotes eight derivatives and purple denotes references 19h and 24d. Solubility and Caco-2 permeability retain the model units log(mol/L) and log($10^{-6}$ cm/s), respectively. Classification outputs range from 0 to 1 for the model-defined positive class: P-gp and CYP2C9/CYP3A4 inhibition, hERG block, Ames mutagenicity, intestinal absorption, PAMPA permeability or drug-induced liver injury. Higher values do not have the same interpretation across tasks; near-saturated liver-injury scores are not calibrated clinical risks. Supplementary Data contain all 41 endpoints and their numerical-range flags (Section 19).

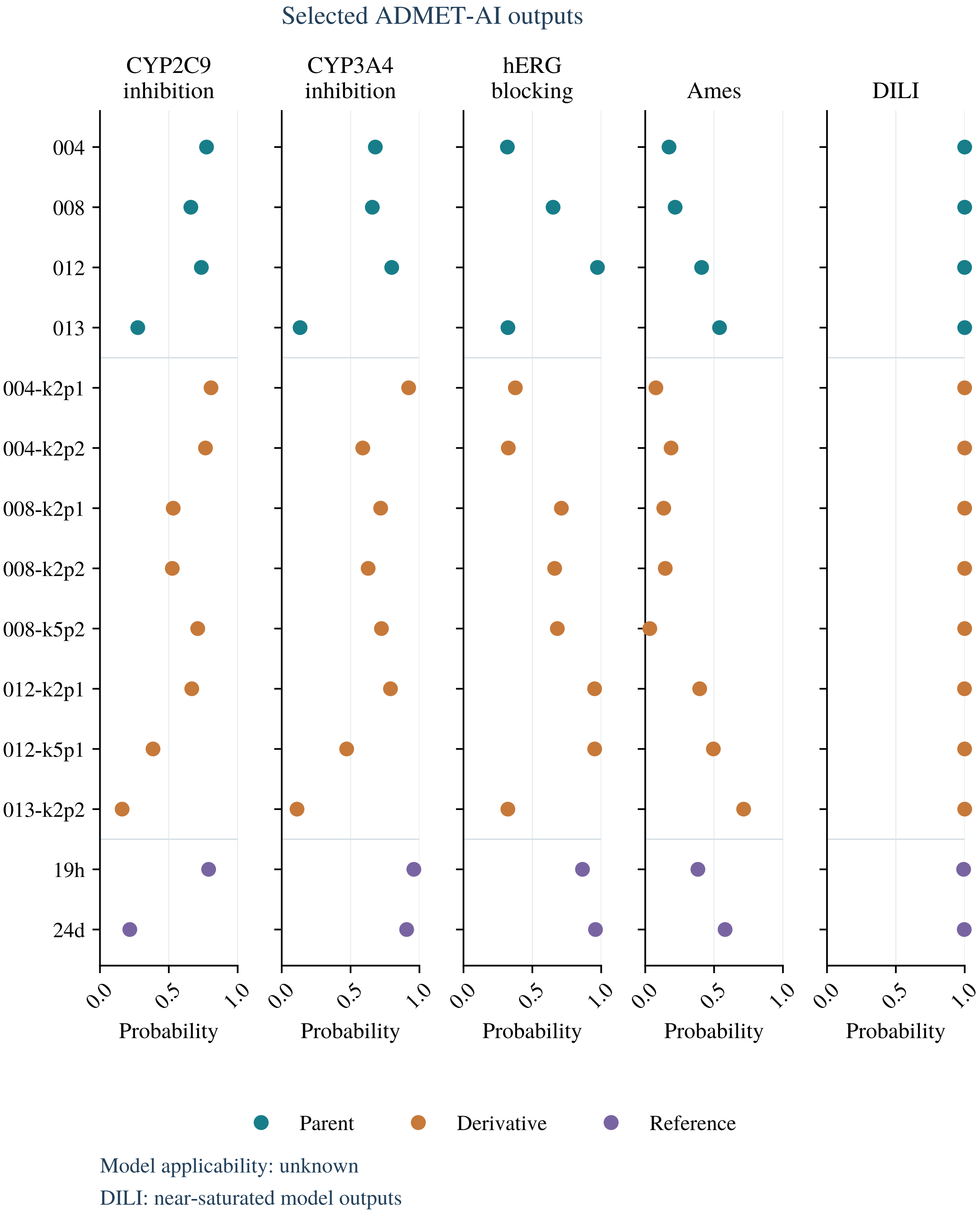



Supplementary Fig. 17 (continued).

#### Supplementary Fig. 18: structures and contact evidence

##### A Registered Ar–H / Ar–OH chemical identities

**008-k2p1 | Ar-H**

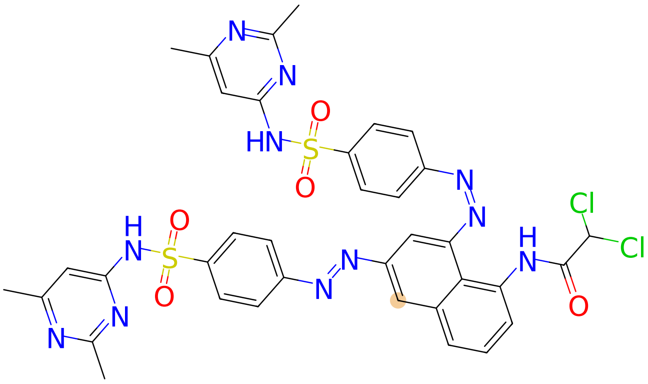


O39 absent; C38-H

**008-k2p2 | Ar-OH**

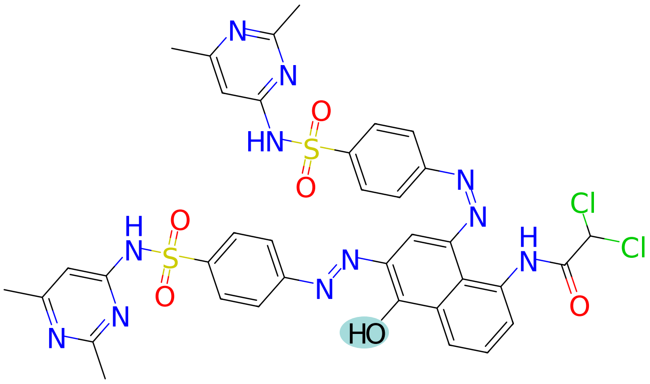


O39 retained; C38-O39 bond

56 shared heavy atoms; both defined azo E/Z elements retained

##### B Selected-affinity local environments across seeds

**Seed 17 | sample 4**

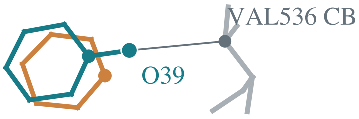


O39 to VAL536 CB
Nearest: 3.17 Å
No O39 PLIP contact

**Seed 29 | sample 0**

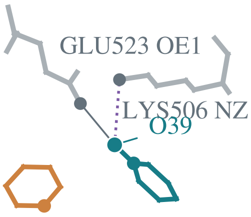


O39 to GLU523 OE1
Nearest: 2.72 Å
PLIP*: 3.68 Å; 142.7°

**Seed 43 | sample 0**

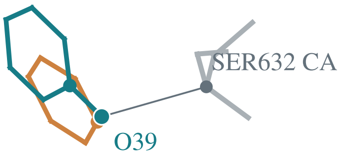


O39 to SER632 CA
Nearest: 3.21 Å
No O39 PLIP contact

Orange: Ar-H; teal: Ar-OH. Nearest-atom distance is not an H-bond.

*O39 donor / LYS506 NZ acceptor reported; assignment unresolved.

**Supplementary Fig. 18: The phenolic O39 comparison within the 008 series.** **A**, 008-k2p1 (Ar–H) and 008-k2p2 (Ar–OH) share 56 heavy atoms and both defined azo configurations. **B**, selected-affinity environments at seeds 17, 29 and 43 (sample indices 4, 0 and 0). Distances connect O39 to its nearest protein atom, respectively VAL536 CB, GLU523 OE1 and SER632 CA. Only seed 29 has a PLIP-reported O39 contact, with LYS506 NZ at 3.68 Å. Lysine protonation and its acceptor assignment are unresolved; the 2.72-Å distance is to GLU523 OE1. **C**, seed-matched predicted $IC_{50}$ and binding probability. Parent 008 supplies context. **D**, descriptors and selected ADMET predictions. The contribution of O39 to binding remains inconclusive.

#### C O39 binding contribution: INCONCLUSIVE

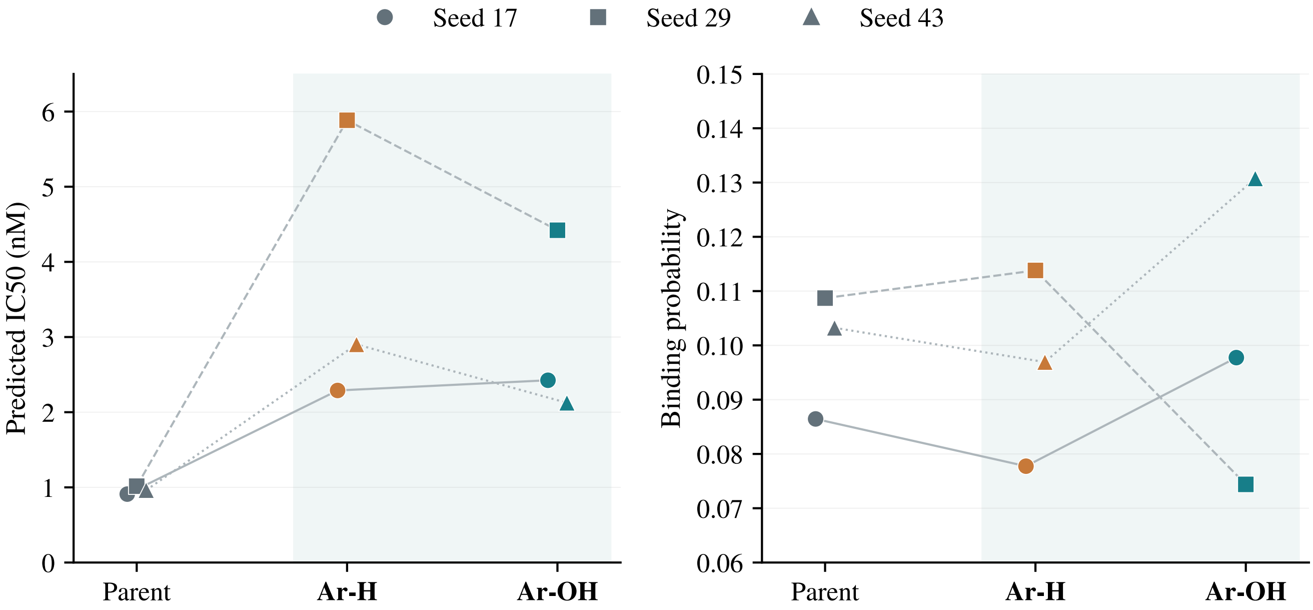


Local contrast: Ar-H vs Ar-OH; parent is broader chemical context.

#### D Property and ADMET prediction trade-offs

| Descriptor | Ar-H | Ar-OH | Δ (OH-H) |
| --- | --- | --- | --- |
| MW (Da) | 832.76 | 848.75 | +16.00 |
| cLogP | 8.83 | 8.53 | -0.29 |
| TPSA ($Å^2$) | 222.44 | 242.67 | +20.23 |
| QED | 0.079 | 0.068 | -0.011 |
| SA | 3.63 | 3.69 | +0.06 |

| ADMET-AI | Ar-H | Ar-OH | Δ (OH-H) |
| --- | --- | --- | --- |
| Solubility (log mol/L) | -5.592 | -5.553 | +0.039 |
| PAMPA probability | 0.235 | 0.174 | -0.061 |
| CYP3A4 inhibition p | 0.718 | 0.628 | -0.091 |
| hERG blocking p | 0.711 | 0.662 | -0.049 |
| Ames probability | 0.135 | 0.145 | +0.011 |

Range-valid predictions; applicability unknown.

Supplementary Fig. 18 (continued).

#### Supplementary Fig. 19: structures and contact evidence

##### A Controlled chemical edits of PV-ENT-008

**Parent**

N50 and S24 sites highlighted

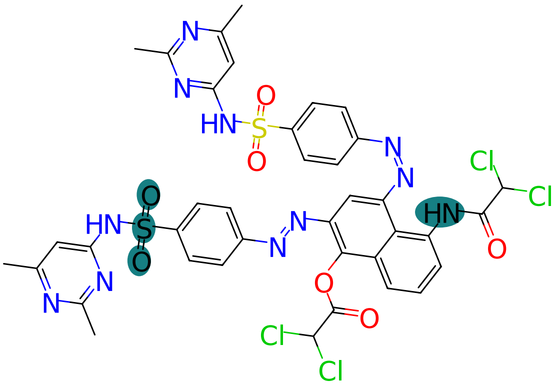

**N50-Me**

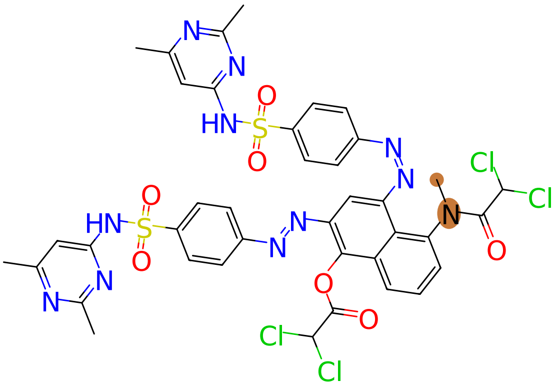

N50-H → N50-CH3; bulk added

**S24-CO**

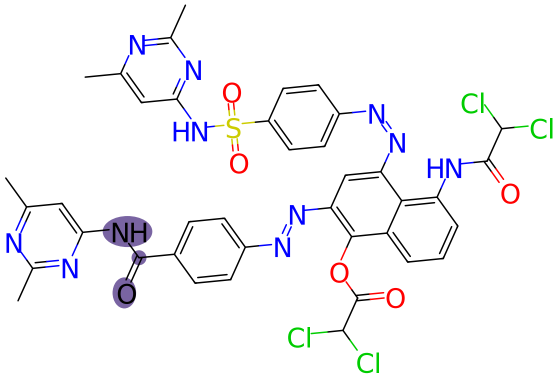

SO2NH → CONH; O acceptor retained

##### B Atom-resolved contacts and three-seed recurrence

**GLU523 / N50**

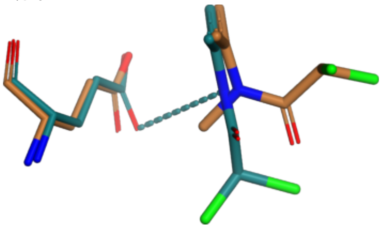

Parent / N50-Me · seed17
3.56 Å; 116.4° → no HB

**ILE555 / S24–C24**

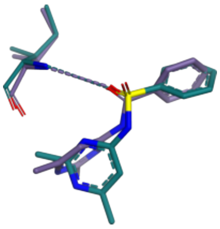

Parent / S24-CO · seed17
3.68 Å; 146.7° → 3.31 Å; 152.6°

| | Parent | | | N50-Me | | | S24-CO | | |
|---|---|---|---|---|---|---|---|---|---|
| N50–GLU523 | 1 | 1 | 1 | 0 | 0 | 0 | 1 | 1 | 0 |
| O acceptor–ILE555 | 1 | 1 | 1 | 1 | 1 | 1 | 1 | 1 | 1 |
| | 17 | 29 | 43 | 17 | 29 | 43 | 17 | 29 | 43 |

Sulfonyl O25/O26 in parent/N50-Me; carbonyl O25 in S24-CO (O26 removed).

Panels C/D and the full caption follow on the next page.

##### C Matched three-seed predictions

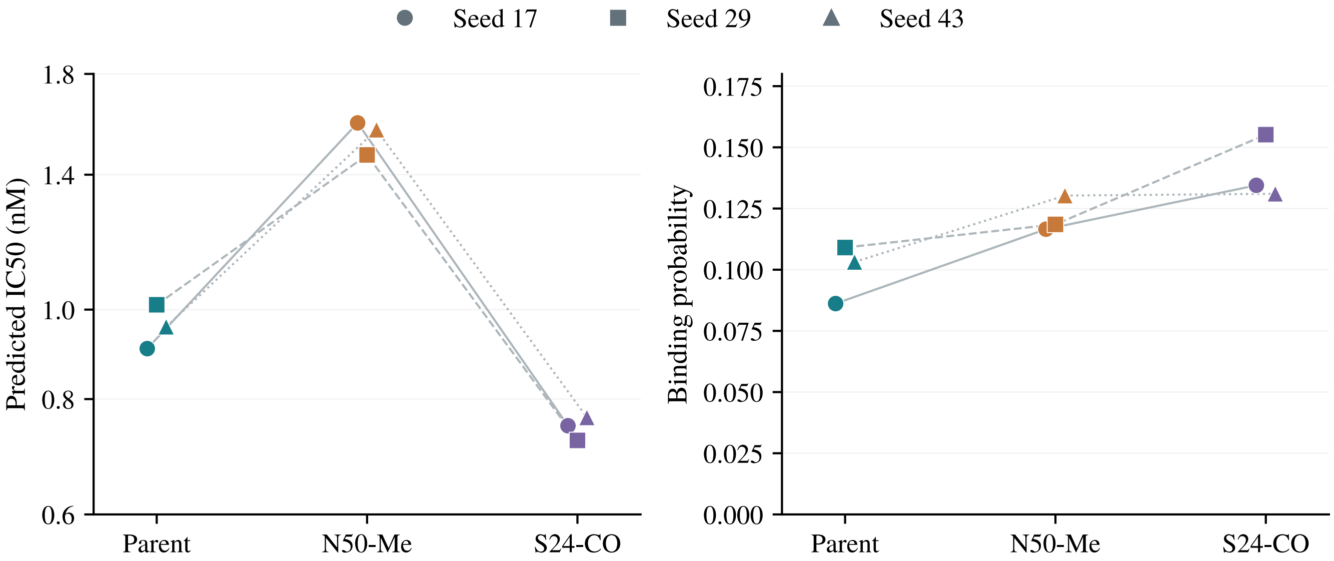


Median paired IC50 ratios: N50-Me 1.63×; S24-CO 0.80×.
Binding p rises in 3/3 seeds; iPTM falls in 2/3 seeds for both edits.

##### D Molecular property and ADMET trade-offs

| Descriptor | Parent | N50-Me | S24-CO |
| --- | ---: | ---: | ---: |
| MW (Da) | 959.7 | 973.7 | 923.6 |
| cLogP | 9.54 | 9.56 | 9.99 |
| TPSA ($Å^2$) | 248.7 | 239.9 | 231.7 |
| QED | 0.040 | 0.045 | 0.043 |
| SA score | 3.948 | 4.085 | 3.877 |

| ADMET-AI | Parent | N50-Me | S24-CO |
| --- | ---: | ---: | ---: |
| Solubility (log mol/L) | -5.52 | -5.33 | -6.05 |
| Ames probability | 0.217 | 0.129 | 0.714 |
| hERG blocking p | 0.651 | 0.669 | 0.700 |
| P-gp inhibitor p | 0.803 | 0.821 | 0.899 |

Lower predicted IC50 did not coincide with uniformly favorable developability predictions. Model applicability remains unknown.

**Supplementary Fig. 19: N50 methylation and S24 carbonyl substitution in a separate 008 series.** **A**, the controlled parent, N50-Me and S24-CO are distinct from the eight registered SynCraft edits. **B**, N50–GLU523 hydrogen-bond detection fell from 3/3 seeds to 0/3 after methylation. ILE555 oxygen-acceptor contacts remained at 3/3 after S24 substitution; carbonyl O25 replaces the parent sulfonyl environment and O26 is absent. **C**, medians of matched-seed derivative/parent predicted $IC_{50}$ ratios were 1.63 and 0.80, respectively. The controlled parent had a median of 0.958 nM. **D**, descriptors and selected ADMET predictions. The lower predicted $IC_{50}$ ratio for S24-CO accompanied lower predicted solubility and higher Ames and hERG scores.

### 20 P2Y14 receptor contact comparisons and chemical reference

#### Structures and contact classification

We used three human P2Y14 receptor (P2Y14R; Q15391) complexes: the archived predicted pose of compound 84128150 (seed 17, selected index 4), and the experimental structures 9J0B (chain R, UDP-glucose, UPG401) and 9J0I (chain R, UDP-glucuronic acid, UGA401)[24]. We used model 1 in each structure: receptor chain A and ligand B:LIG1 in the predicted complex, and receptor chain R in both experimental complexes. We mapped each receptor residue to Q15391 using its chain, author sequence identifier and insertion code before comparing positions. The structures retained their source coordinates; we did not align them or reconstruct missing atoms. The predicted pose belongs to 84128150 (Figure 7B,C), not to the screened and edited parent 89380218 (Figure 7A,D).

We classified contacts from the minimum Euclidean distance between a receptor residue and the specified ligand in each complex. We used observed heavy atoms with finite coordinates and positive occupancy, excluded solvent and other partners, and used the conformer with the highest mean occupancy together with shared atoms. A distance at or below the cutoff established a contact. A negative required complete heavy-atom coverage of the residue and ligand or a conservative bound excluding contact. An unmapped position, incomplete coordinates without a demonstrated contact, or an alternate-conformer ambiguity affecting classification remained unknown. We used the unrounded distances for classification; proximity does not assign chemical interaction types.

#### Comparison over common coverage

The primary threshold was 4.0 Å; we repeated the comparison at 3.5, 4.5 and 5.0 Å. At each threshold, $K$ is the set of canonical positions classifiable in both structures. For the positive residue sets $P_L$ and $P_R$, we calculated $A = P_L \cap K$, $B = P_R \cap K$ and $J = |A \cap B|/|A \cup B|$. We report the size of $K$ separately from Jaccard overlap. Left and right positive-contact coverage is the fraction of each structure's observed positives within $K$. An empty coverage set or empty contact union yields no Jaccard value; a side with observed positives then has zero positive-contact coverage if $K$ is empty. Positive-contact coverage is undefined for a side with no observed positives or when the corresponding analysis is absent. Supplementary Fig. 20 shows the primary contact calls; Supplementary Fig. 21 shows sensitivity to the cutoff.

#### PPTN as an assay-specific chemical reference

We compared the registered structures of PPTN (ChEMBL1800685) and screened parent 89380218 using chiral Morgan fingerprints and Bemis–Murcko scaffolds (Supplementary Fig. 22). The Tanimoto coefficient was 0.125 and the scaffolds differed. Published activities were linked to their individual assays. For PPTN (compound 1), Table 1 of Yu et al.[25] reports a binding $IC_{50}$ of 7.96 nM for displacement of the fluorescent ligand MRS4174 in CHO cells expressing human P2Y14R (ChEMBL assay CHEMBL4189951, activity 18504548). A separate ChEMBL record reports a functional $IC_{50}$ of 1.98 nM for antagonism of UDP-glucose-induced inhibition of cAMP production in forskolin-treated THP-1 cells (assay CHEMBL4362018, activity 19072790; associated study[26]). Neither value measures 89380218 or its derivatives.

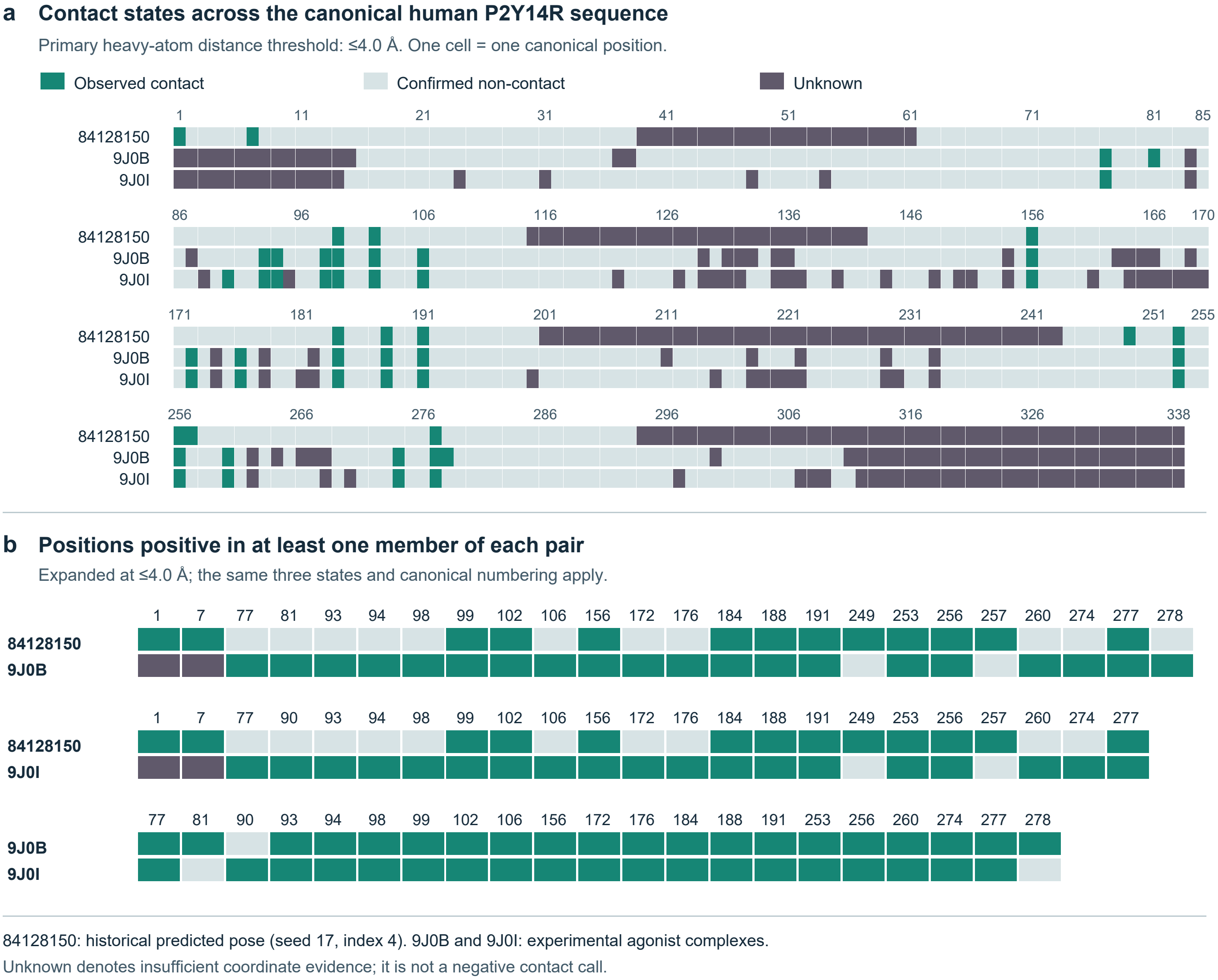



**Supplementary Fig. 20: P2Y14R residue contacts at 4.0 Å. a,** Rows identify the predicted 84128150 pose and the experimental UDP-glucose (9J0B) and UDP-glucuronic acid (9J0I) complexes; columns span all 338 canonical positions. Cells distinguish observed contacts, confirmed non-contacts and unknowns. **b,** Each pairwise view shows positions with an observed contact in at least one member of that pair. Contact sets are compared only at jointly classifiable positions.

#### Canonical contact overlap across four distance thresholds

J = shared / union of positive positions within K. |K| counts positions jointly decidable for both structures.
Observed positive-contact coverage within K = positive positions in K / all observed positives for that structure.

| | 3.5 Å | 4.0 Å primary | 4.5 Å | 5.0 Å |
| --- | --- | --- | --- | --- |
| **84128150 / 9J0B** | | | | |
| Shared / union within K | **5/18** | **9/22** | **12/24** | **15/29** |
| Jointly decidable positions (\|K\|) | 166 | 166 | 166 | 166 |
| Positive-contact coverage: 84128150 | 8/9 | 11/13 | 15/18 | 20/24 |
| Positive-contact coverage: 9J0B | 15/15 | 20/20 | 21/21 | 24/24 |
| **84128150 / 9J0I** | | | | |
| Shared / union within K | **6/17** | **9/21** | **12/25** | **15/31** |
| Jointly decidable positions (\|K\|) | 159 | 159 | 159 | 159 |
| Positive-contact coverage: 84128150 | 8/9 | 11/13 | 15/18 | 20/24 |
| Positive-contact coverage: 9J0I | 15/15 | 19/19 | 22/22 | 26/26 |
| **9J0B / 9J0I** | | | | |
| Shared / union within K | **12/18** | **18/21** | **21/22** | **23/27** |
| Jointly decidable positions (\|K\|) | 234 | 234 | 234 | 234 |
| Positive-contact coverage: 9J0B | 15/15 | 20/20 | 21/21 | 24/24 |
| Positive-contact coverage: 9J0I | 15/15 | 19/19 | 22/22 | 26/26 |

**Supplementary Fig. 21: P2Y14R contact overlap across four distance thresholds.** The three pairwise comparisons use minima between receptor and ligand heavy atoms at 3.5, 4.0, 4.5 and 5.0 Å. Each Jaccard value is the number of shared contact positions divided by the number present in either contact set within common coverage. Joint coverage counts jointly classifiable residues. Left and right positive-contact coverage gives the fraction of each structure’s observed positives within that common set. The reference–reference comparison uses two experimental structures; each candidate–reference comparison includes one predicted pose.

#### a Molecular identities and calculated structural comparison

**PPTN**
Antagonist reference · CHEMBL1800685

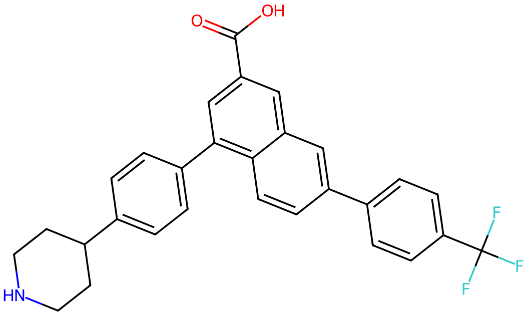


FOECKIWHCOYYFL-UHFFFAOYSA-N

**89380218**
Screened parent

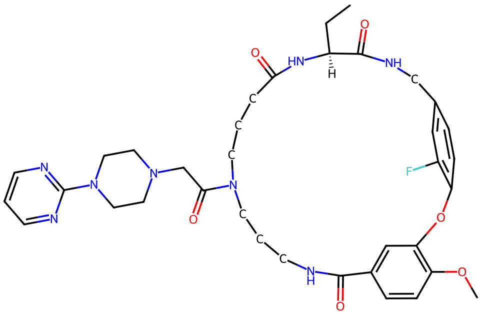


RALPIIOMWWZNPR-NDEPHWFRSA-N

**Chiral Morgan Tanimoto: 0.125**
Fingerprint radius 2; 2,048 bits.

**Bemis–Murcko scaffolds: different**

| Molecular weight (Da) | Calculated logP | Polar surface area ($Å^2$) | H-bond acceptors |
| --- | --- | --- | --- |
| **475.51 / 704.804** | **7.358 / 2.492** | **49.33 / 158.33** | **2 / 10** |

Descriptor pairs are ordered as PPTN / 89380218.

#### b PPTN assay records

**Binding IC50 = 7.96 nM**
MRS4174 displacement · CHO cells
CHEMBL4189951 · PMID 29767967

**Functional IC50 = 1.98 nM**
UDP-glucose / cAMP response · THP-1 cells
CHEMBL4362018 · PMID 31376563

**The two records have distinct assay contexts. Neither value is assigned to parent 89380218.**
Chemical resemblance does not establish pharmacological activity.

**Supplementary Fig. 22: Chemical comparison of PPTN and the screened parent 89380218.** The two structures had different Bemis–Murcko scaffolds and a chiral Morgan fingerprint Tanimoto coefficient of 0.125. The two $IC_{50}$ values apply to PPTN: 7.96 nM in the MRS4174 displacement assay[25] and 1.98 nM in the distinct functional cAMP assay (ChEMBL CHEMBL4362018). They are not replicate measurements or activity estimates for 89380218.

### Supplementary References


1. Passaro, S. *et al.* Boltz-2: towards accurate and efficient binding affinity prediction. Preprint at bioRxiv https://doi.org/10.1101/2025.06.14.659707 (2025).

2. Boltz developers. Boltz prediction documentation: affinity outputs. GitHub https://github.com/jwohlwend/boltz/blob/296ec7e93f3e098b0a120f0f2b966f6053bf3135/docs/prediction.md (accessed 6 October 2026).

3. Gao, B. *et al.* DrugCLIP: contrastive protein-molecule representation learning for virtual screening. In *Advances in Neural Information Processing Systems* **36**, 44595–44614 (2023).

4. Trott, O. & Olson, A. J. AutoDock Vina: improving the speed and accuracy of docking with a new scoring function, efficient optimization, and multithreading. *J. Comput. Chem.* **31**, 455–461 (2010).

5. Salentin, S., Schreiber, S., Haupt, V. J., Adasme, M. F. & Schroeder, M. PLIP: fully automated protein–ligand interaction profiler. *Nucleic Acids Res.* **43**, W443–W447 (2015).

6. Landrum, G. *et al.* RDKit: 2026_03_4 (Q1 2026) release. Zenodo https://doi.org/10.5281/zenodo.21291217 (2026).

7. Bickerton, G. R., Paolini, G. V., Besnard, J., Muresan, S. & Hopkins, A. L. Quantifying the chemical beauty of drugs. *Nat. Chem.* **4**, 90–98 (2012).

8. Ertl, P. & Schuffenhauer, A. Estimation of synthetic accessibility score of drug-like molecules based on molecular complexity and fragment contributions. *J. Cheminform.* **1**, 8 (2009).

9. Lipinski, C. A., Lombardo, F., Dominy, B. W. & Feeney, P. J. Experimental and computational approaches to estimate solubility and permeability in drug discovery and development settings. *Adv. Drug Deliv. Rev.* **23**, 3–25 (1997).

10. Veber, D. F. *et al.* Molecular properties that influence the oral bioavailability of drug candidates. *J. Med. Chem.* **45**, 2615–2623 (2002).

11. Baell, J. B. & Holloway, G. A. New substructure filters for removal of pan assay interference compounds (PAINS) from screening libraries and for their exclusion in bioassays. *J. Med. Chem.* **53**, 2719–2740 (2010).

12. Brenk, R. *et al.* Lessons learnt from assembling screening libraries for drug discovery for neglected diseases. *ChemMedChem* **3**, 435–444 (2008).

13. Cheng, H.-Y. M. *et al.* DREAM is a critical transcriptional repressor for pain modulation. *Cell* **108**, 31–43 (2002).

14. Karsten, S. L. *et al.* A genomic screen for modifiers of tauopathy identifies puromycin-sensitive aminopeptidase as an inhibitor of tau-induced neurodegeneration. *Neuron* **51**, 549–560 (2006).

15. Jones, R. T. *et al.* NPEPPS is a druggable driver of platinum resistance. *Cancer Res.* **84**, 1699–1718 (2024).

16. Dimitrov, E. L., Petrus, E. & Usdin, T. B. Tuberoinfundibular peptide of 39 residues (TIP39) signaling modulates acute and tonic nociception. *Exp. Neurol.* **226**, 68–83 (2010).

17. Suda, T. *et al.* Molecular cloning and characterization of a human multisubstrate specific nucleotide-sugar transporter homologous to Drosophila fringe connection. *J. Biol. Chem.* **279**, 26469–26474 (2004).

18. Laskowski, R. A. & Swindells, M. B. LigPlot+: multiple ligand–protein interaction diagrams for drug discovery. *J. Chem. Inf. Model.* **51**, 2778–2786 (2011).

19. Li, J. & Lai, L. Guiding large language models to predict edit sequences for molecular synthesizability optimization. *Nat. Mach. Intell.* **8**, 1537–1547 (2026).

20. SynCraft-Core contributors. SynCraft-Core: official source repository. GitHub https://github.com/catalystforyou/SynCraft-Core/tree/557703e110b26a354afed2955ded5217837f6692 (2026).

21. Landrum, G. *et al.* rdkit/rdkit: 2025_09_5 (Q3 2025) release. Zenodo https://doi.org/10.5281/zenodo.18428170 (2026).

22. Swanson, K. *et al.* ADMET-AI: a machine learning ADMET platform for evaluation of large-scale chemical libraries. *Bioinformatics* **40**, btae416 (2024).

23. ADMET-AI contributors. ADMET-AI v2: official software and version documentation. Version 2.0.1. PyPI https://pypi.org/project/admet-ai/2.0.1/ (2026).

24. Gu, Q. *et al.* Structural insights into ligand recognition and activation of human purinergic receptor P2Y14. *Cell Discov.* **11**, 48 (2025).

25. Yu, J. *et al.* Structure-guided modification of heterocyclic antagonists of the P2Y14 receptor. *J. Med. Chem.* **61**, 4860–4882 (2018).

26. Zhang, Z. *et al.* Design, synthesis and anti-inflammatory evaluation of 3-amide benzoic acid derivatives as novel P2Y14 receptor antagonists. *Eur. J. Med. Chem.* **181**, 111564 (2019).
